# Covalent modification of a conserved cysteine for inhibition of *Plasmodium* PI4K enhances antimalarial profile

**DOI:** 10.64898/2026.12.04.771448

**Authors:** Silas A. Osei, Isaac T. Frederique, Nicolás M. Morato, Yunfei Feng, Samuel Pazicky, Zane A. Lark, Nagabhushana C. Beeralingappa, Venkatesh P. Thirumalaikumar, Yangsheng Yu, Israt Poly, Ryan D. Imhoff, Melissa R. Rosenthal, Alaina M. Mann, Anil Kumar Marapaka, Prabhakara R. Tharra, Zbynek Bozdech, Daniel P. Flaherty, Caroline L. Ng

## Abstract

The *Plasmodium falciparum* lipid kinase phosphatidylinositol-4-OH kinase type IIIβ (*Pf*PI4K) is a clinically validated antimalarial target. Reversible *Pf*PI4K inhibitors show *in vivo* efficacy but suffer from high risk of resistance and slow rate of killing, two liabilities that led to the target being deprioritized by the Malaria Drug Accelerator. Here, we report a new mechanism of action, with covalent modification of a highly conserved cysteine residue on the outer rim of the ATP-binding site. Data support the hypothesis that an irreversible mechanism of action alters the pharmacological profile of *Pf*PI4K inhibition, yielding a higher barrier to resistance and enhanced rate-of-killing compared to known reversible inhibitors. Importantly, these compounds are effective against artemisinin-resistant parasites and remain effective after washout. These data support a previously unreported mechanism that mitigates both liabilities for reversible inhibitors responsible for the targets deprioritization and provide structural and mechanistic basis for future development of covalent *Pf*PI4K inhibitors.

## INTRODUCTION

Malaria continues to be a global health burden, causing over a quarter of a billion infections and half a million deaths annually.^1^ *Plasmodium falciparum* (*Pf*), a protozoan eukaryotic parasite, is the etiologic agent of the most severe form of malaria. *Pf* parasites have gained resistance to all clinically used antimalarials, including artemisinin.^2–6^ This is a major threat to efforts towards malaria elimination, as artemisinin forms the cornerstone of artemisinin-based combination therapies (ACTs), which are the WHO-recommended first-line treatment for uncomplicated *falciparum* malaria.

Phosphatidylinositol-4-OH kinase type III beta (*Pf*PI4K) was previously recognized as a high-impact antiparasitic target with campaigns developing inhibitors against both *Pf*^7^ *and Cryptosporidium*.^8,9^ The enzyme catalyzes the conversion of phosphatidylinositol (PI) to phosphatidylinositol-4-phosphate (PI4P), and in *Plasmodium* species, it plays a key role in plasma membrane biogenesis and cytokinesis of daughter merozoites.^7,10^ These properties of the kinase make it crucial in all developmental stages of the parasite.^7^ Moreover, *Pf*PI4K has been clinically validated as an antimalarial drug target, with the most advanced inhibitor, MMV390048,^11^ progressing to Phase II clinical trials and achieving a 100% cure rate.^12–14^ However, the trial was halted due to non-clinical toxicity with a teratogenic signal in rats, hypothesized to be caused by mammalian off-target kinase inhibition driven by elevated systemic exposure.^15^ The teratogenic liability was further explored and determined to be safe for human use; thus, the trial was allowed to continue, only to be permanently halted due to the COVID-19 pandemic.^12^ A noted liability for reversible *Pf*PI4K inhibitors has been the propensity for parasites to easily generate resistance, with MIR in the range of 10^6^ and 10^7^ for MMV390048^11^ and UCT943.^16^ A recent report of an optimized reversible *Pf*PI4K analog based on the AZD0156 human kinase inhibitor noted these prior deficiencies and noted an improvement in the prioritized lead to an MIR value > 7.9 × 10^7^ over early leads.^18^ However, this value is still within the moderate risk range for resistance liability.Even with these setbacks, *Plasmodium* PI4K has remained a highly pursued anti-malarial target with several new classes of molecules reported at various stages of development and demonstrating *in vivo* efficacy in mouse models, including repurposed human kinase inhibitor scaffolds.^16–23^ All reported inhibitors bind reversibly within the *Plasmodium* PI4K ATP-binding site, and despite low nanomolar potency, the class shares two major drawbacks: 1) they suffer from a slow rate of parasite killing, and 2) they have a moderate-to-high resistance liability arising from mutations to the target.^18^ For these reasons, the Malaria Drug Accelerator (MalDA)^24^ deprioritized *Pf*PI4K from the list of essential, druggable targets for antimalarial drug discovery.

The potential benefits of targeted covalent inhibitors for treatment of malaria have been discussed previously and note that covalent inhibition strategies could be one approach to mitigate risk of resistance.^25^ This is supported by recent examples of irreversible modification of antimalarial targets, including to the *Pf* proteasome^26^ and *Pf*CLK,^27,28^ demonstrating reduced risk of parasite resistance compared to reversible inhibition. Thus, our team screened a library of electrophile-containing fragments against a proposed antimalarial cysteine protease target, Ubiquitin C-terminal hydrolase L3 (UCHL3; PF3D7_1460400).^29^ This effort produced compounds with antimalarial activity against *Pf* asexual blood stages and *P. berghei* sporozoite stages. However, one molecule, UCH0081 (referred to hereon as P4K0001, **Figure 1**), showed approximately 50-fold more potent anti-parasite activity compared to *in vitro* recombinant *Pf*UCHL3 inhibition, prompting us to further explore the mechanism of action. This led our team to identify the intracellular target for P4K0001 to be *Plasmodium* PI4K and that the mode of inhibition was via covalent modification of a cysteine residue on the outer rim of the ATP-binding site. We then carried out studies to compare the antimalarial properties of irreversible modification of *Plasmodium* PI4K to reversible inhibitors, including evaluation of rate of parasite killing and propensity for resistance. Moreover, we employed covalent docking to a validated *Pf*PI4K homology model to corroborate a proposed binding mode and used structure-based design to improve potency toward *P. falciparum*. Interestingly, the same viewpoint that discussed in 2020 the benefits of targeted covalent inhibition on malaria drug discovery pointed out that PI4K may be a prime candidate for such a strategy, yet has not been successfully accomplished until this work.^25^ The results presented demonstrate that the highly conserved cysteine among *Plasmodium* species can be exploited for covalent modification for the first time and that irreversible inhibition improves the antimalarial profile for inhibitors targeting *Plasmodium* PI4K.

**Figure 1.**
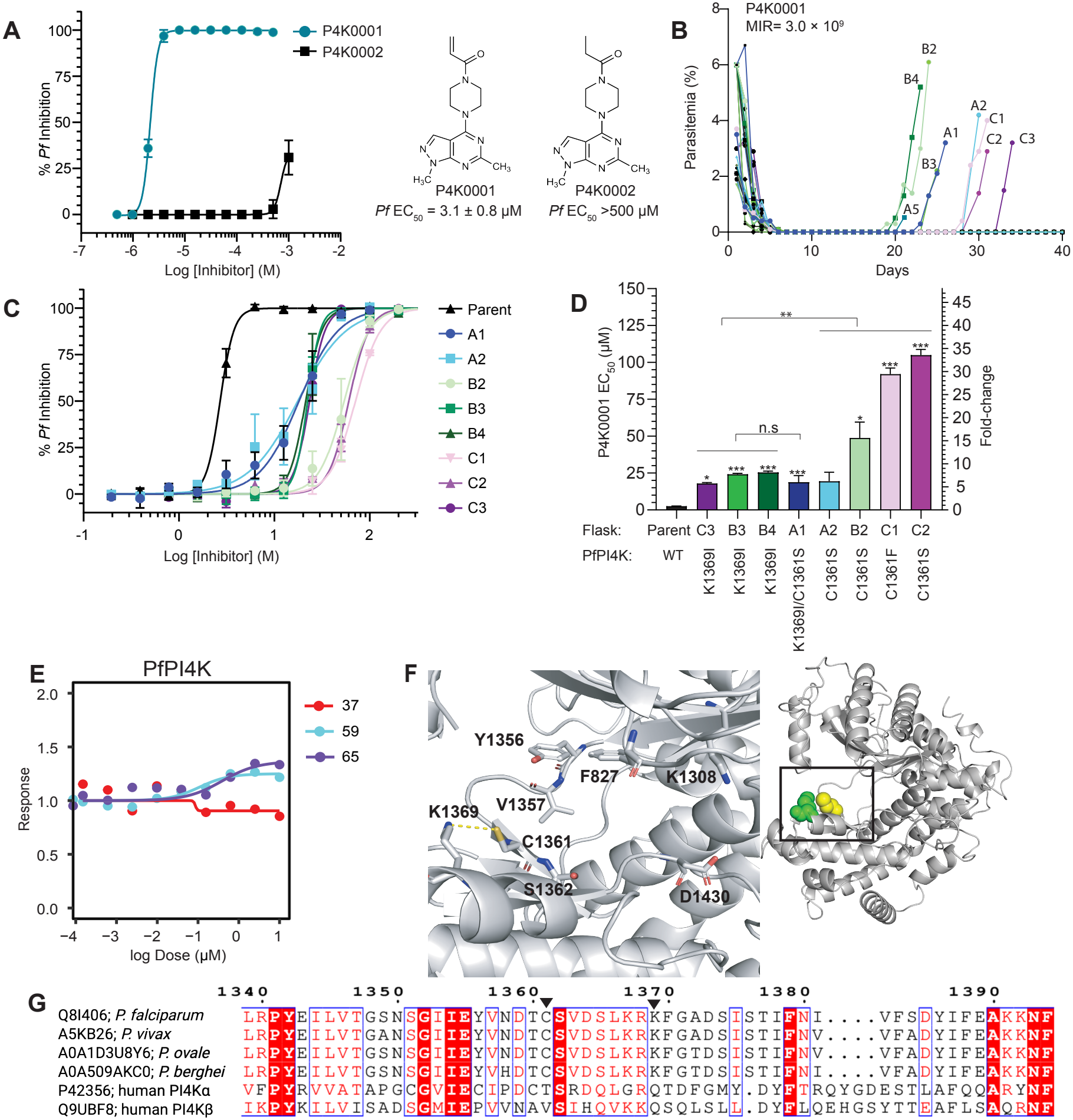
Inhibition of *P. falciparum* by P4K0001 maps to conserved cysteine on *Pf*PI4K and has low propensity for parasite resistance. (**A**) Anti-parasitic EC50 values for P4K0001 and non-covalent control molecule P4K0002. (**B**) Resistance selection for P4K0001 against Cam3.II K13^C580Y^ parasites. Parasite inocula ranging from 10^6^ to 10^9^, in triplicate, were exposed to 17.5 µM P4K0001. Three bioreplicates were performed, named A, B, and C. Only parasites from inocula of 10^9^ (flasks 1-3) and 10^8^ (flasks 4-6) recrudesced. (**C**, **D**) 72-hour asynchronous parasites profiled against P4K0001, shown as (**C**) dose-response curves and (**D**) bar graphs depicting EC50 values and fold-change values. Statistical significance was examined using a one-tailed Student’s *t*-test. \**p* < 0.05, \*\**p* < 0.01, \*\*\**p* < 0.001, n ≥ 3. (**E**) Isothermal dose-response curves after 1 h treatment with P4K0001 show *Pf*PI4K stabilization at both 59°C and 65°C. (**F**) Structural depiction from *Pf*PI4K homology model. Full protein (right) shows Cys1361 (yellow spheres) and Lys1369 (green spheres). Boxed region zoomed in (left) shows Cys1361 and Lys1369 with predicted H-bond interaction (grey sticks connected by dashed yellow line). Additional residues relevant to reported reversible inhibitor binding also labeled. (**G**) Overlay of representative sequences from four *Plasmodium* parasites and two human PI4Ks (UniProt IDs provided) in region containing Cys1361 and Lys1369 (marked by triangle).

## RESULTS

### P4K0001 has low propensity for resistance with mutations that map to PfPI4K

With the observation that P4K0001 *in vitro Pf*UCHL3 half-maximal inhibitory concentration (IC_50_) in cell-free assays (UCHL3 IC_50_ = 120 µM) did not correlate to the anti-*Pf* half-maximal effective concentration (EC_50_) value of 3.1 ± 0.8 µM when dosed in parasites,^29^ we investigated the mode of action for the scaffold. A non-covalent control analog, P4K0002, was synthesized and exhibited a loss of activity against the parasite (**Figure 1A**). We then moved to generating *in vitro* resistance as means to determine the potential intracellular target or mode of resistance. First, we performed pulse selections with drug for 7 days using 13 µM (∼3× EC_90_) or 21.5 µM (∼4.5× EC_90_) P4K0001 against 3×10^7^ Cam3.II K13^C580Y^ parasites (**Figure S1A**). Only parasites pressured with the lower drug concentration recrudesced. After parasites recrudesced, they were then subjected to step-wise pulse selection at 17 µM (∼3.5 × EC_90_) for 7 days, allowed to recrudesce, followed by pulse selection at 21.5 µM. In addition, we performed a single-step selection with 13 µM P4K0001 using a higher starting inocula of 5×10^8^ Cam3.II K13^C580Y^ parasites (**Figure S1B**). Parasites were observed microscopically on days 13, 20, and 22, but were unable to proliferate until drug was removed on day 27. As we obtained parasites in 3 of 3 flasks, we then performed a minimum inoculum resistance (MIR) assay, which was developed to mimic parasite resistance development in the field.^30^ Parasites ranging from inocula of 2×10^6^ - 2×10^9^ were exposed to 17.5 µM P4K0001. Each inocula were exposed in triplicate, and the entire experiment was performed with two biological replicates. The MIR value derived for P4K0001 was determined to be 3×10^9^, a value that is considered to predict a sufficiently high barrier for resistance, displaying days to recrudescence ranging from 21 – 28 days (**Figure 1B** and **Table S1**).^26,30^ Eight resistant parasite flasks were analyzed by whole genome sequencing, revealing single nucleotide variants (SNVs) in *Pf*PI4K (PF3D7_0509800) across all flasks (**Table S2**), further confirmed by Sanger sequencing of the P4K0001 binding region in *Pf*PI4K. Mutations were identified at amino acid position 1361, whereby a change in the cysteine residue (Cys1361Ser and Cys1361Phe) showed a 6- to 34-fold change in EC_50_ (**Figure 1C** and **D**, and **Table S3**). Additional mutations were identified at a nearby lysine (Lys1369Ile), which exhibited a 6- to 8-fold shift in *Pf* EC_50_ values compared to the parent strain that was not exposed to P4K0001 (**Figure 1C**, **1D**, and **Table S3**). A1 was determined to be a mixed population, confirmed by the long-read sequencing of the P4K0001 binding region; reads carrying the Cys1361Ser mutation retained wild-type Lys1369 mutation, while reads carrying Lys1369Ile retained the wild-type Cys1361 (**Figure S1C** and **D**). Genome coverage analysis further showed that the Lys1369Ile mutant is the dominant clone within the population. This culture showed 6-fold shift in *Pf* EC_50_ value consistent with the observed EC_50_ shift resembling the clonal Lys1369Ile mutants.

As an orthogonal verification method, we carried out a proteome-wide cellular thermal shift assay (CETSA) in parasite cultures measuring the thermal stability of proteins after treatment with P4K0001.^31^ Intracellular thermal shift was carried out with P4K0001-treated parasite cultures, and *Pf*PI4K was one of the most stabilized proteins after treatment in dose-dependent manner. The molecule increased the solubility of *Pf*PI4K by 33% at the highest dose (10 μM) (**Figure 1E**) with this being identified as a significant hit (**Figure S2A**). Interestingly, contrary to P4K0001, known *Pf*PI4K inhibitor MMV390048 induced destabilization of *Pf*PI4K (**Figure S2B** and **C**) but did not meet the threshold for confidence index as a significant hit. This difference may reflect the distinct mechanism of drug binding (covalent vs reversible) to *Pf*PI4K or could indicate some variability within the target for stability that may lead to false negatives or positives. Of note, both compounds altered stabilities of other proteins, indicating potential alternative binding partners or downstream effects of the drugs on the parasite proteome. However, the CETSA data combined with the resistance mutant isolation data support proposed covalent inhibition of *Pf*PI4K as the mechanism of action for P4K0001.

Using the homology model for *Pf*PI4K,^22^ we identified the mutation sites with Cys1361 positioned on the ribose-binding pocket region on the outer rim of the ATP-binding site in proximity to where known *Pf*PI4K inhibitors are predicted to bind reversibly to the hinge Val1357 backbone amide (**Figure 1F**).^22^ Additionally, Lys1369 is positioned near Cys1361 with the side chains predicted to participate in a hydrogen bonding interaction. The proximity of the basic Lys1369 to Cys1361 could feasibly activate the cysteine, rendering it nucleophilic to attack the electrophilic acrylamide of P4K0001, possibly explaining the shift in EC_50_ values upon lysine mutation. Initial evaluation of sequence homology amongst *Plasmodium* species indicates Cys1361 and Lys1369 to be conserved while the residues are not conserved at the same location in either human PI4Kα or PI4Kβ (**Figure 1G**), making this a potential *Plasmodium*-specific site of modification. Moreover, using the MalariaGEN Pf8 database^32^ with high-resolution genetic information of natural variation for 33,325 parasite samples we searched for strains with naturally occurring C1361 or K1369 variations. We found four out of the > 30K isolates had a mutation at C1361, to Tyr or Phe, and zero mutations at K1369 (**Table S4**). Notably, the haplotypes circulating at appreciable frequency differed from the 3D7 reference mainly in the ranges from positions 20-288 and 875-877 (**Figure S3**), distant in sequence from the residues altered in our resistant parasites. This indicates that natural diversity in *Pf*PI4K is concentrated away from the compound-binding region.

### P4K0001 irreversibly inhibits PvPI4K

To confirm the molecule inhibits *Pf*PI4K *in vitro*, we carried out biochemical inhibition studies. For these assays, we utilized the closely related full-length recombinant *P. vivax* PI4K (*Pv*PI4K). Due to inactivity of recombinant *Pf*PI4K the field has utilized *Pv*PI4K as a surrogate for *in vitro* activity.^17,20,22,23,33,34^ *Pv*PI4K (UniProt: A5KB26) can be isolated with catalytic activity and shares 58.3% sequence identity and 97% identity within the ATP-binding site with *Pf*PI4K (UniProt: Q8I406) including the candidate cysteine for covalent modification. First, we carried out biochemical assays in dose-response while maintaining an incubation time of 1 hour with the enzyme, ATP and phosphatidyl inositol (PI) substrate, followed by addition of detection reagents. Against WT *Pv*PI4K, P4K0001 exhibited an IC_50_ value of 3.96 ± 1.19 μM (**Figure 2A**), consistent with observed *Pf* EC_50_ of 3.1 ± 0.8 μM (**Figure 1A**). The molecule was then evaluated for activity against both a *Pv*PI4K Cys1327Ala (*Pv*PI4K^C1327A^) and *Pv*PI4K Lys1335Ile (*Pv*PI4K^K1335I^) mutants, each at the corresponding residues mutated in *Pf*PI4K. Against *Pv*PI4K^C1327A^ the molecule demonstrated an IC_50_ value of 7.2 ± 0.3 μM (**Figure 2A**), an almost 2-fold shift in potency compared to the 6- to 34-fold shift in EC_50_ values against the five *Pf* mutant isolates possessing Cys-to-Ser and Cys-to-Phe mutations, respectively (**Figure 1D, Table S2**). With respect to Lys-to-Ile mutation observed in the *Plasmodium* isolates, the activity against *Pv*PI4K^K1335I^ exhibited an IC_50_ value of 23 ± 11 μM representing a 6-fold shift in activity, comparable to the 6- to 9-fold shift in EC_50_ observed between the mutant and WT *P. falciparum* (**Figure 2A**).

**Figure 2.**
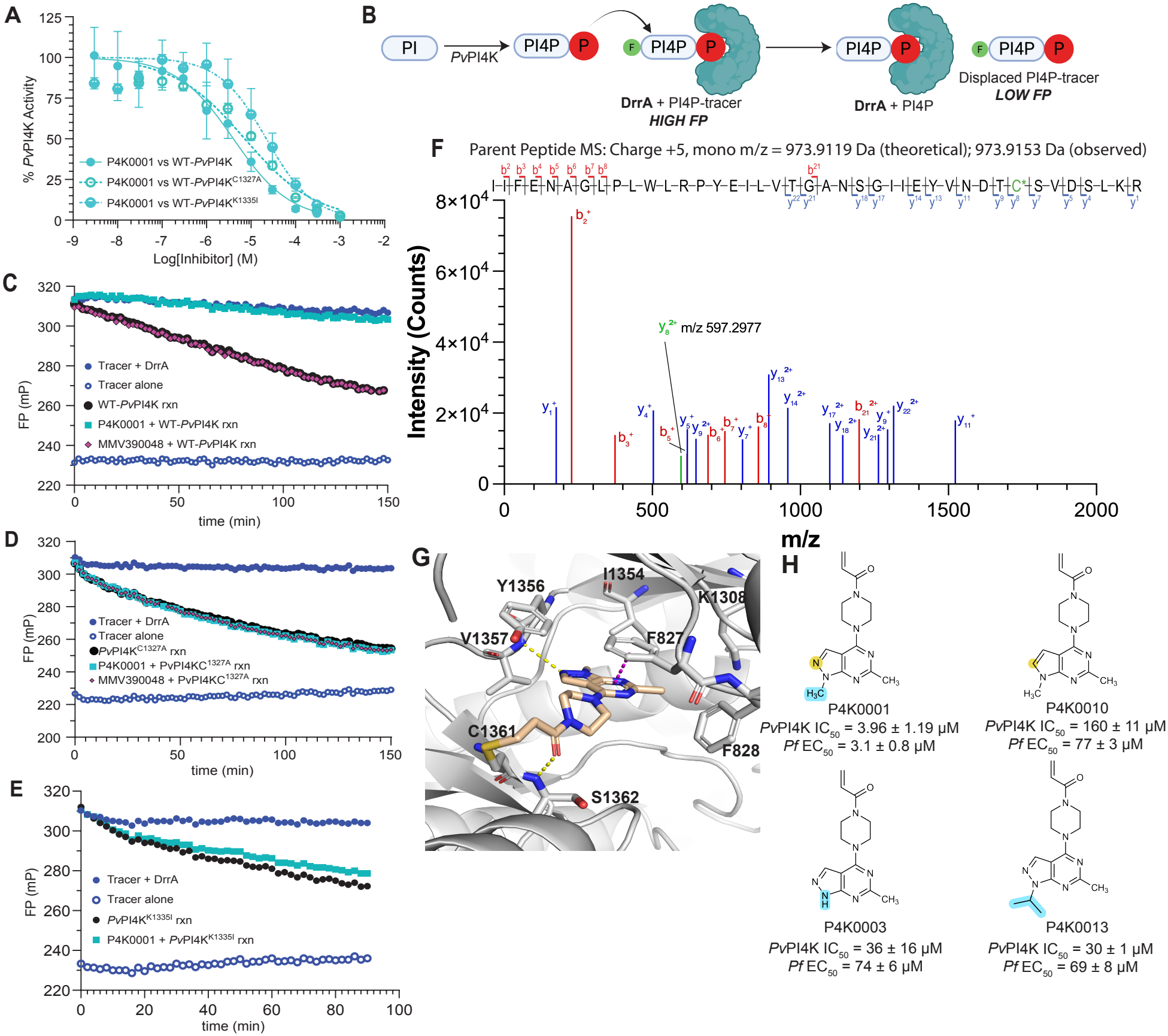
P4K0001 irreversibly inhibits recombinant *Pv*PI4K with proposed binding pose. (**A**) Dose-response curves for P4K0001 against WT-*Pv*PI4K and both Cys1327Ala and Lys1335Ile mutant that correspond to same site from *Pf*PI4K. (**B**) General scheme for design of PI4P-DrrA fluorescence polarization assay for real-time monitoring of PI4K enzyme activity. (**C**) Jump-dilution assay using DrrA fluorescence polarization for P4K0001 against WT-*Pv*PI4K with MMV390048 as a reversible inhibitor control. (**D**) Jump-dilution assay for P4K0001 against *Pv*PI4K^C1327A^ with MMV390048 as a reversible inhibitor control. (**E**) Jump-dilution assay for P4K0001 against *Pv*PI4K^K1335I^ with MMV390048 as a reversible inhibitor control. Data represented at mean ± SD, n ≥ 2. (**F**) Tryptic digest MS/MS shows P4K0001-Cys1327 covalent adduct with fragment y_8_^2+^carrying the 286 Da modification. (**G**) Covalent docked pose for P4K0001 (gold sticks) to *Pf*PI4K homology model (grey cartoon). Binding site residues shown as sticks and labeled. Predicted hydrogen bonds (yellow dash) and π-π stacking (magenta dash). (**H**) P4K0001 control analogs to probe predicted binding interactions to *Plasmodium* PI4K with corresponding *Pv*PI4K IC50 and *Pf* EC50 values.

Once inhibition of *Pv*PI4K was demonstrated, we sought to evaluate if inhibition is irreversible. Attempts at utilizing commercial kits to monitor kinase activity in continuous mode were unsuccessful due to low signal-to-noise ratios with the lipid kinase and at the concentration of lipid substrate used. Therefore, we developed an alternative assay to detect formation of the PI4P product of the *Pv*PI4K enzyme reaction in real-time. For this we leveraged a segment of DrrA, a portion of the SidM/DrrA protein found in *Legionella pneumophila*, which allows the bacterium to anchor to the membrane of *Legionella-*containing vacuoles in host cells by specifically binding to PI4P.^35,36^ We utilized DrrA to detect PI4P with fluorescence polarization (FP) by displacement of a BODIPY-labeled PI4P as a tracer (**Figure 2B**) similar to prior work demonstrating displacement with PI4P lipid analogs.^36^ We applied this system in a homogenous assay format to monitor production of PI4P from *Pv*PI4K in real-time and generate a progress curve of the reaction. In this, PI4P-tracer is pre-bound to DrrA in the presence of ATP and PI, displaying high FP due to slow tumbling of the complex. Following addition of *Pv*PI4K, the real-time enzymatic production of unlabeled PI4P was monitored by displacement of BODIPY-PI4P tracer, resulting in decreasing FP over time compared to the non-enzyme control containing DrrA + tracer (**Figure 2C** – **E**). To assess reversibility, we employed a jump dilution assay^37^ in which inhibitor was preincubated at 10× IC_50_ with *Pv*PI4K for 1 hour, then rapidly diluted 100-fold into solution containing the DrrA-tracer mixture with ATP and PI substrates, resulting in the inhibitor concentration of 0.1× IC_50_. FP signal of the diluted mixture was monitored over time and compared to the DrrA-tracer only and uninhibited control. Irreversible inhibitors will remain bound to *Pv*PI4K after dilution preventing PI4P production and subsequent tracer displacement through the continued inhibition of product formation. Alternatively, the enzyme will regain activity if the molecule is a reversible inhibitor. MMV390048, a known reversible inhibitor of *Pv*PI4K,^11,38^ was used as a control and after jump dilution the PI4P-tracer displacement was indistinguishable from uninhibited enzyme reaction control with identical slopes and endpoint FP values. These results indicate *Pv*PI4K regains full activity after pre-incubation and rapid dilution of MMV390048 confirming the reversible mode of inhibition (**Figure 2C** and **D**).

The same assay format was then employed to evaluate P4K0001 against *Pv*PI4K. *Pv*PI4K did not regain enzyme activity after pre-incubation with P4K0001 followed by jump dilution, as the progress curve slope and endpoint values were nearly identical to the DrrA-tracer only control (endpoint: 303 mP for P4K0001 compared to 307 mP for the control) indicating no production of PI4P (**Figure 2C**). We next carried out the same jump dilution assay against both *Pv*PI4K^C1327A^ and *Pv*PI4K^K1335I^. After pre-incubation with P4K0001 and jump dilution, *Pv*PI4K^C1327A^ regained full enzyme activity comparable to both the enzyme only and MMV390048 controls (endpoint ∼255 mP for all three samples) indicating the molecule was now reversible in binding with the mutant lacking Cys1327 (**Figure 2D**). Against *Pv*PI4K^K1335I^ the enzyme regained 79% activity relative to controls when comparing endpoint mP values (**Figure 2E**). This partial recovery indicates partial covalent inactivation implying that loss of Lys1335 reduces the efficiency of covalent engagement consistent with the role of Lys1335 in lowering the Cys1361 thiol p*K*_a_ to activate it for nucleophilic attack. The SNV and CETSA data taken together with the biochemical inhibition results support a hypothesized mechanism of irreversible modification of *Plasmodium* PI4K at the cysteine residue as the mode of action for this scaffold.

To demonstrate the covalent adduct was formed we conducted bottom-up proteomics in which the recombinant *Pv*PI4K protein was incubated with P4K0001 at a 0.5:1 ratio for 1 hour then processed with trypsin digestion and peptide fragments were analyzed by LC-MS/MS. P4K0001 was found to modify thirteen cysteine residues on the protein (**Figure S4**), including the Cys1327. The protein is 1525 amino acids in length, containing 30 cysteine residues, and while there is no experimental structural data available, a full-length model was built using AlphaFold3^39^ to identify the sites of all modified cysteines and map predicted disordered regions (**Figure S4**). Five of the thirteen modified cysteine residues were in predicted ordered regions while the remainder were in predicted disordered regions. The peptide containing the Cys1327 was fragmented and an ion containing the adduct was identified to be on Cys1327 (**Figure 2F**). The non-specific nature of the cysteine modifications is likely a result of lower selectivity for the fragment size molecule, however, these results definitively show Cys1327 adduct formation by P4K0001.

### Structural hypothesis for binding corroborates structure-activity relationships

Following confirmation of irreversible inhibition of *Pv*PI4K with P4K0001, we sought to investigate the proposed binding mode and optimize the covalent fragment. We used the *Pf*PI4K homology model previously described,^22^ which is commonly utilized in the field and has been validated with published reversible *Pf*PI4K inhibitors spanning different chemical series.^17,18,22,23,33^ Covalent docking studies using CovDock (Schrödinger, LLC, release 2024-2), selecting Cys1361 as the nucleophilic residue with P4K0001, highlighted key interactions and potential paths to optimization. Aside from the covalent bond to Cys1361, the ligand is predicted to make four interactions within the ATP-binding site. The first is a hydrogen bond between the pyrazole nitrogen and the backbone amide nitrogen of Val1357 in the hinge region, a common interaction among the published reversible inhibitors providing confidence in the pose (**Figure 2G**). Second, a hydrophobic interaction with the *N*-methyl on the pyrazole into a small hydrophobic pocket better observed from the surface representation demonstrating the space to accommodate the methyl group (**Figure S5C** – **E**). Third, is a π-π stacking interaction between the pyrimidine ring of the ligand and Phe827 on the P-loop. This similar interaction has been described within the sapanisertib scaffold series that extends beneath this residue.^23,34^ Finally, a hydrogen bond interaction between the acrylamide carbonyl and the amide backbone of Ser1362 is also predicted (**Figure 2G**).

Validation of the binding pose was done through *in vitro* testing of analogs designed to probe these key interactions (**Figure 2H**; dose-response curves **Figure S5A** and **B**). P4K0010 represents the removal of the nitrogen predicted to interact with the hinge region in P4K0001, this modification resulted in greater than 40-fold increase *Pv*PI4K IC_50_ with a corresponding increase of the *Pf* EC_50_ (**Figure 2H**). Analogs P4K0003 and P4K0013 were synthesized to investigate the contribution of the pyrazole methyl group with the hydrophobic pocket. First, in P4K0003 the methyl was removed leaving the unsubstituted pyrazole, resulting in a 9-fold increase in the *Pv*PI4K IC_50_ which corroborated with loss of activity against the parasite. Swapping the methyl with a more sterically bulky *iso*-propyl substituent also resulted in approximately 7-fold reduced activity against *Pv*PI4K and a corresponding 20-fold increase in the *Pf* EC_50_ (**Figure 2H**). The correlation between the *Pv*PI4K IC_50_ and *Pf* EC_50_ data of these targeted analogs further supports the predicted binding pose and critical interactions of P4K0001.

The binding pose of P4K0001 also provided insight for optimization of the inhibitor. The methyl group on pyrazolopyrimidine provides a vector around Phe828 and toward Lys1308 and Asp1430 (**Figure 2G**), two residues predicted to engage reversible inhibitors MMV390048 and UCT943.^22^ We functionalized the scaffold from this vector to explore the space (**Figure 3A**). First, a phenyl group was introduced in analog P4K0021 in this open cavity, which exhibited improved activity compared to P4K0001 with a *Pv*PI4K IC_50_ to 720 ± 69 nM, accompanied by improved *Pf* activity with an EC_50_ value of 960 ± 38 nM (**Figure 3A** – **C**). We then modified the phenyl with the sulfone moiety from MMV390048 and moved around the ring (**Figure 3A**). P4K0049, with the sulfone at the 4-position, exhibited a *Pv*PI4K IC_50_ of 3,160 ± 160 nM and a *Pf* EC_50_ of 1,160 ± 111 nM. This was followed by P4K0050, containing the 3-position methyl sulfone, resulting in a *Pv*PI4K IC_50_ of 78 ± 52 nM and a *Pf* EC_50_ of 120 ± 26 nM (**Figure 3A** – **C**). The methyl sulfone was then moved to the 2-position in P4K0051 resulting in reduced activity against both *Pv*PI4K IC_50_ and *Pf* EC_50_ (**Figure 3A** – **C**). These data demonstrating a correlation between the *Pv*PI4K IC_50_ and *Pf* EC_50_ data provide further evidence that the scaffold is likely targeting PI4K as the primary mechanism for anti-*Plasmodium* activity.

**Figure 3.**
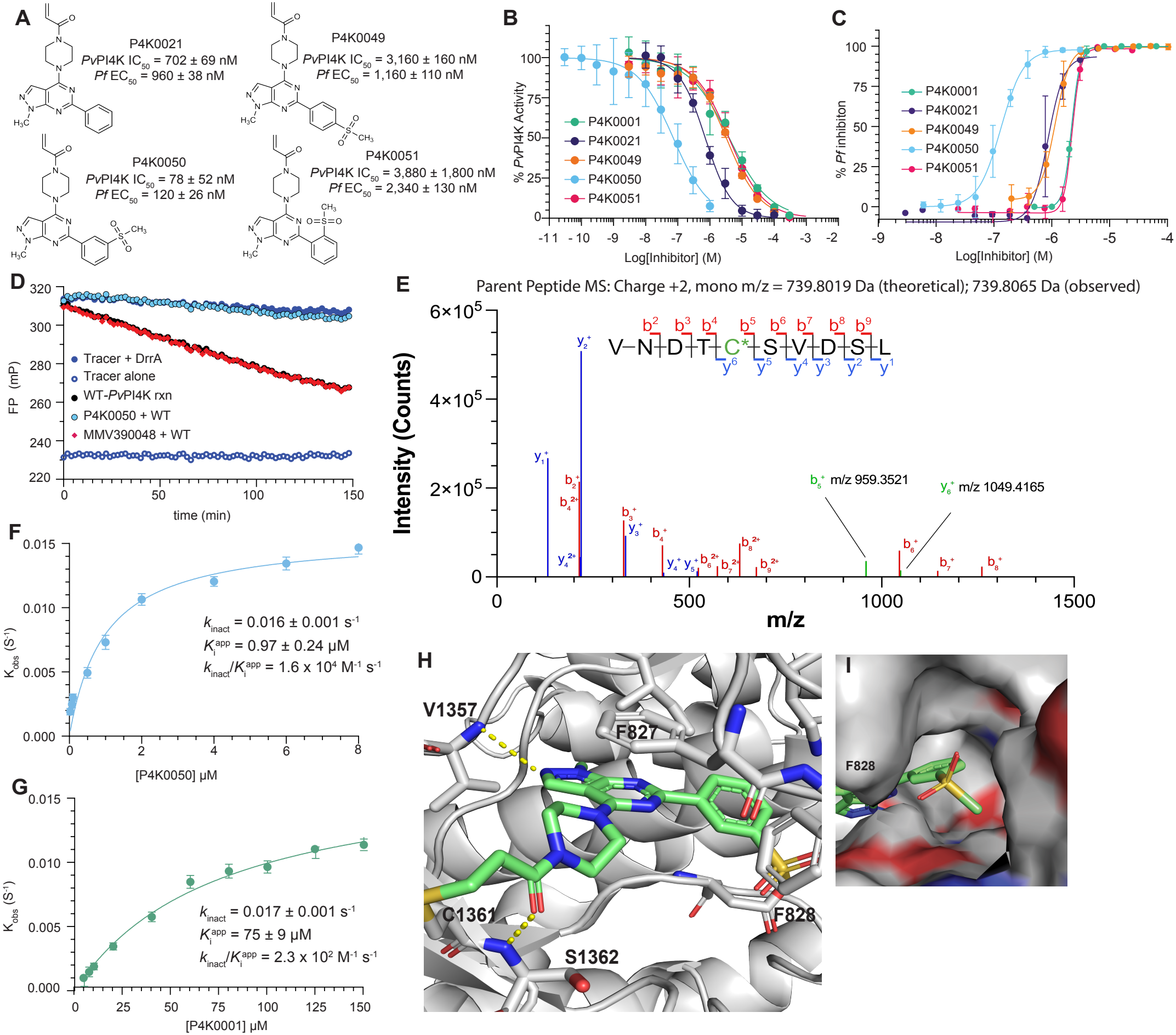
Initial structure-activity relationship and covalent inhibition kinetics for *Plasmodium* PI4K covalent inhibition. (**A – C**) Initial structure-activity relationship with four analogs and corresponding *Pv*PI4K IC50 and *Pf* EC50 dose-response curves and values. (**D**) Jump-dilution assay using DrrA fluorescence polarization for P4K0050 against WT-*Pv*PI4K with MMV390048 as a reversible inhibitor control. (**E**) Chymotrypsin digest MS/MS shows P4K0050-Cys1327 covalent adduct with fragment b_5_^+^ and y6^+^ carrying the 286 Da modification. (**F**) Covalent inhibition kinetics for P4K0001. (**G**) Covalent inhibition kinetics for P4K0050. (**H**) Covalent docked pose for P4K0050 (green sticks) to *Pf*PI4K homology model (grey cartoon). Binding site residues shown as sticks and labeled. Predicted hydrogen bonds (yellow dash). (**I**) Surface representation and alternative viewpoint for P4K0050 (green sticks) and *Pf*PI4K (grey surface). Values and data presented at mean ± SD, n ≥ 2 for *in vitro* biochemical data and n ≥ 3 for anti-parasitic data.

Next, we investigated if P4K0050 maintained the covalent modification at Cys1327 in *Pv*PI4K. First, potency was evaluated in the form of dose-response against *Pv*PI4K^C1327A^ and *Pv*PI4K^K1335I^. Against *Pv*PI4K^C1327A^, P4K0050 demonstrated an IC_50_ value of 118 ± 100 nM (**Figure S5F**), comparable to the activity versus WT-*Pv*PI4K and similar to the trend for P4K0001. There was a 4.5-fold decrease in activity against *Pv*PI4K^K1335I^ compared to WT-*Pv*PI4K with an IC_50_ value of 342 ± 108 nM, again similar to the trend observed with P4K0001. Next the analog was evaluated in the DrrA jump dilution assay and it was confirmed to maintain irreversible inhibition of WT-*Pv*PI4K (**Figure 3D**) while the inhibition was reversible against *Pv*PI4K^C1327A^ and *Pv*PI4K^K1335I^ with the slopes and endpoint indistinguishable from the uninhibited DMSO control (**Figure S5G** and **H**). To demonstrate the covalent adduct was formed we again conducted bottom-up proteomics using the same 2:1 protein:inhibitor ratio. After trypsin digest the peptide that carried the P4K0001 adduct could not be detected, possibly due to being out of the m/z range for the instrument, so we employed chymotrypsin to digest the P4K0050 samples. The molecule was found to modify a single cysteine, Cys1327 (**Figure S6**), with two ions containing the adduct (**Figure 3E**). The combined jump-dilution and proteomics data support that P4K0050 retains a covalent mode of action and irreversibly modifies Cys1327 in *Pv*PI4K.

We next set out to quantify the kinetics of irreversible inhibition for the scaffold. Numerous methods were employed in attempts to extract the kinetics of inhibition for both P4K0001 and P4K0050 utilizing commercially available kinase assay kits in continuous mode and the DrrA based assay without success. We then turned to high-throughput desorption electrospray ionization mass spectroscopy (HT-DESI-MS),^40,41^ which directly detects and quantifies PI substrate depletion and PI4P product formation over the time-course of the enzyme reaction. The biochemical assay uses a Soy-PI substrate; however, this substrate is a mixture of a fatty-acid composition within the lipid tails making it difficult to select one specific substrate-product pair for MS quantification. Therefore, we optimized the quantitative HT-DESI-MS method using a pure 16:0-18:1 PI and 16:0-18:1 PI4P substrate-product pair that represented the the dominant 18:2 species from the Soy-PI substrate and provided excellent quantitative performance. The enzyme Michaelis-Menten kinetics were quantified using this technique and the 16:0-18:1 PI substrate exhibited a *K*_M_ value of 58.9 ± 10.4 µM (**Figure S5I**).

We then moved to quantify parameters of the second order rate constant for irreversible inhibition kinetics, *k*_inact_/*K*_i_^app^, determined by the rate of inactivation (*k*_inact_) and the apparent inhibition constant (*K*_i_^app^) using the HT-DESI-MS protocol. Progress curves were generated in dose-response fashion for each inhibitor (0 µM – 150 µM for P4K0001 and 0 µM – 8 µM for P4K0050). The samples were quenched and spiked with the 18:1 PI internal standard (IS) to accurately obtain a product/IS ratio every 20 seconds over 5 minutes to obtain the progress curves. As P4K0001 concentration was increased there was an observable decrease in the rate of product formation represented by the product/IS ion ratio, this was followed by a plateau at larger concentrations (**Figure S5J**), the same was observed with P4K00050 (**Figure S5K**), These rates were then used to plot inhibitor concentration against *k*_obs_ to extract *k*_inact_ and *K*_i_^app^ values. P4K0001 and P4K0050 displayed *k*_inact_ values of 0.016 ± 0.001 s^-1^ and 0.017 ± 0.001 s^-1^, respectively. The values obtained for *K*_i_^app^ support an increase of binding affinity reflected by P4K0001 (*K*_i_^app^ = 75 ± 9 µM) compared to P4K0050 (*K*_i_^app^ = 0.97 ± 0.24 µM). This shift in affinity appears to be the driver of improvement of the second order rate constant, *k*_inact_/*K*_i_^app^, from 2.3 x 10^2^ M^-1^ s^-1^ for P4K0001 to 1.6 x 10^4^ M^-1^ s^-1^ for P4K0050 (**Figure 3F** and **G**). Because *k*_inact_ and *K*_i_^app^ were determined at 500 µM ATP and 50 µM PI, whereas the dose-response IC_50_ values were measured at 10 µM ATP (standard protocol for the ADP-Glo kit) after a 1-hour co-incubation, the two parameters are apparent constants obtained under different conditions and are not directly comparable. For an ATP-competitive covalent inhibitor the *K*_i_^app^ increases with ATP concentration, and a fixed-endpoint IC_50_ for a time-dependent inhibitor reflects accumulated inactivation over the incubation rather than an equilibrium dissociation constant. Accounting for the 1-hour incubation, the measured *k*_inact_/*K*_i_^app^ values predict IC_50_ values of 2.1 µM for P4K0001 and 26 nM for P4K0050, within 2- to 3-fold of the observed 3.96 µM and 78 nM, indicating the biochemical and kinetic datasets are internally consistent.

We next performed covalent docking of P4K0050 to the *Pf*PI4K homology model to investigate the potential factors driving the increased affinity over P4K0001. This docking revealed a similar pose to the P4K0001 and shared key interactions with Val1357 and Ser1362 but may have lost the stacking interaction with Phe827 (**Figure 3H**). The docking suggests the methyl sulfone moiety does occupy the space in the direction of Lys1308 but may not directly engage this residue as observed with MMV390048.^22^ Instead, the methyl sulfone on the 3-position appears to wrap around the Phe828, which protrudes into the ATP-binding site from above (**Figure 3H** and **I**). The pose also offers explanation for the reduced inhibition of both the 2- and 4-methylsulfone substitutions. The *ortho*-position on either side of the ring is in tight quarters with Phe828 or the interior wall of the ATP-binding site and cannot accommodate a substitution of any size corresponding with the weakest inhibition for P4K0051 (**Figure 3I**). Substitution at the *para*-position is more forgiving yet still does not provide optimal space for modification explaining the potency for P4K0049 being between that of the other two analogs. The *meta*-position is the only location on the phenyl ring that can harbor a substitution and project it around Phe828 based on the predicted pose. An overlay of the docked poses for P4K0050 and MMV390048 provide insight into the apparent lack of interaction between the methyl sulfone and Lys1308 as the vector from the pyrimidine core ring is projected further toward the Lys than that of the central phenyl ring from MMV390048 (**Figure S5L**). Regardless, the data collected from the docking studies is supported by both *in vitro* biochemical and anti-parasite SAR data. Collectively, the data support the hypothesis of a covalent mode of action and that the scaffold can be optimized for potency while maintaining irreversible inhibition.

### P4K0050 displays reduced risk of resistance

With the improved P4K0050 molecule, we conducted MIR to investigate how easily *Plasmodium* parasites can develop resistance. Parasite inoculum ranging from 2×10^6^ – 2×10^9^, in triplicate, was exposed to 552 nM (∼5× EC_50_) (**Figure 4A**). Only 10^9^ inocula parasites recrudesced (**Figure 4A** and **Table S3**), and the MIR for P4K0050 was determined to be 2.7×10^9^ (**Table S5**). Resistant parasites from the D2 flask showed a 4-fold shift in EC_50_, whilst D1 and D3 showed approximately a 23-fold shift in EC_50_ (**Figure 4B** and **Table S6**). Whole genome sequence analysis followed by Sanger sequencing of the P4K0050 binding regions in *Pf*PI4K revealed mixed populations in all P4K0050-selected flasks. Parasites from flask D1 and D3 both carried the Cys1361Ser mutation. In addition, D1 also had a Lys1369Ile and D3 also had a Gly1309Val mutation. Nevertheless, *Pf* EC_50_ fold-shifts in flasks D1 and D3 are like that of clonal Cys1361 mutants (**Table S6**), indicating that Cys1361Ser is the main mutation driving resistance to P4K0050. Integrative genomics viewer reads of flask D1 show a prominence of Cys1361Ser (**Figure S7**), consistent with the observed high fold-shift resembling clonal Cys1361 mutants. Flask D2 parasites showed a mixture of three mutations, Cys1361Tyr, Asp1312His, and Lys1369Glu, present at approximately equal proportions, with a markedly lower *Pf* EC_50_ fold shift (2.5-fold) than either the Cys1361Ser/Phe or the Lys1369Ile clonal phenotypes. P4K0050-selected flasks with a mutation at Cys1361 showed higher resistance compared to mutations elsewhere in the protein, paralleling our observations for P4K0001, and is consistent with both compounds acting via covalent interactions of Cys1361. These results bolster the potential advantage of the covalent mechanism of action compared to prior reversible inhibitors.

**Figure 4.**
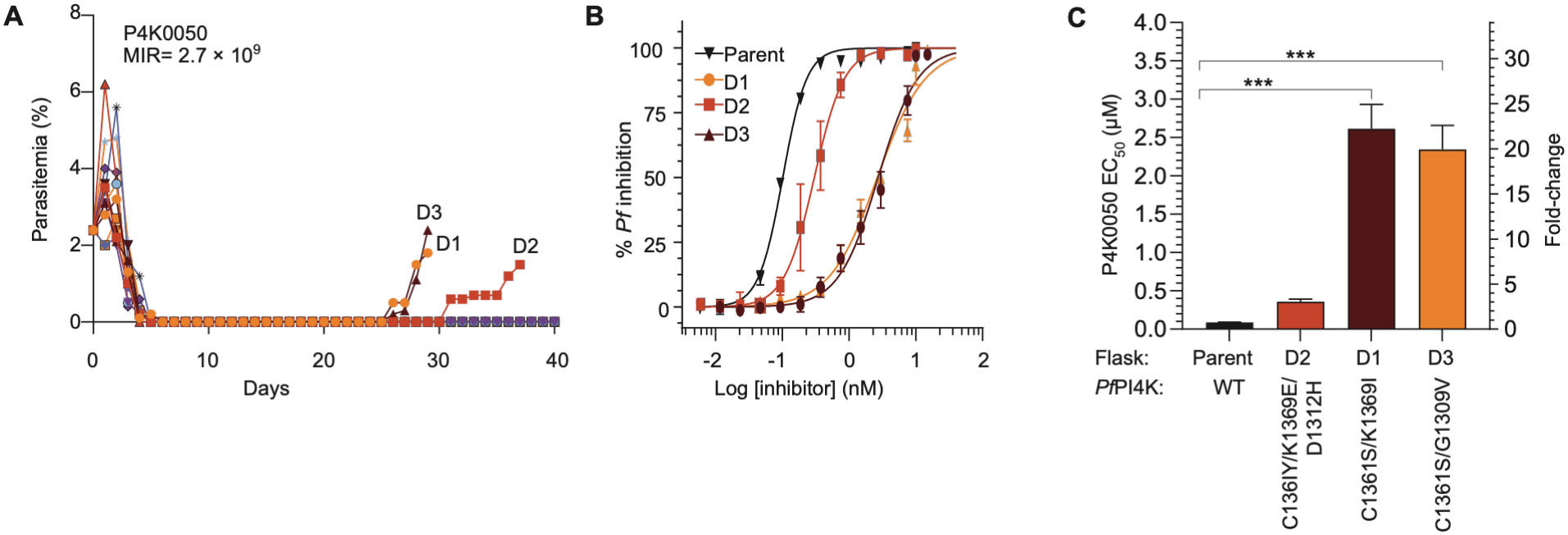
P4K0050 displays low propensity for parasite resistance. (**A**) Cam3.II K13^C580Y^ parasites with starting inocula ranging from 10^6^ to 10^9^, in triplicate, were exposed to 552 nM P4K0050. Only parasites from 10^9^ flasks (D1, D2, D3) recrudesced. (**B**, **C**) 72-hour asynchronous parasites profiled against P4K0050, shown as (**B**) dose-response curves and **C)** bar graphs depicting EC_50_ values and fold-change values. Statistical significance was examined using a one-tailed Student’s *t*-test. \*\*\**p* < 0.001, n ≥ 3.

### Covalent inhibition improves rate of parasite killing over reversible inhibitors

To investigate the killing rate of P4K0001 and P4K0050 against *P. falciparum*, we utilized the parasite reduction ratio (PRR) assay version 2.^42^ PRR is a pharmacodynamic measure of antimalarial activity that quantifies how rapidly parasites are cleared from the bloodstream and provides an indication of how quickly clinical symptoms may improve. P4K0001 exhibited rapid killing kinetics against Cam3.II K13^C580Y^ strain parasites within 48 hours, like artesunate (AS) and dihydroartemisinin (DHA) (**Figure 5**). AS showed rapid parasite clearance, with a log PRR of 7.3 within 48 hours, as previously reported^42^ (**Figure 5A**). Likewise, DHA, a metabolically active constituent of AS, had a log PRR of 7.1 (**Figure 5B**), confirming the fast-killing profiles of artemisinin derivatives.^43^ Reversible *Pf*PI4K inhibitors are known to be slow parasite killers, as MMV390048 displays a log_10_ PRR 2.7^11^ and UCT943 displays a log PRR 2.5^16^ while many more reported inhibitors exhibit the same property.^18,19^ In comparison, P4K0001 had a log PRR of 4.2 (**Figure 5C**), and is thus classified as a fast-acting agent according to the standardized PRR criteria.^42^ P4K0050 exhibited a log PRR of 3.2 (**Figure 5D**), thus classified as an intermediate-acting agent.^42^ These compounds cleared 99.9% of the parasites within 48 hours after onset of drug action, with P4K0001 showing a PCT_99.9%_ of 45.9 hours after a 12-hour lag phase, and P4K0050 showing a PCT_99.9%_ of 74.2 hours after a 30-hour lag phase (**Figure 5C** and **D**). The fast-killing kinetics of these compounds were more apparent when we measured the maximum parasite-killing rate achieved by the compounds at their saturated effect (E_max_). At their respective maximal killing rate, P4K0001 (E_max_ 0.27 /h) reduced parasite numbers by approximately 27% of the initial 10^5^ parasites per hour, whereas P4K0050 (E_max_ 0.23 /h) achieved a 23% reduction per hour (**Figure 5C** and **D**). In comparison, AS (E_max_ 0.43/h) and DHA (E_max_ 0.40/h) cleared about 40% of the 10^5^ parasites per hour at their saturated killing effect. Traditionally, reversible *Pf*PI4K inhibitors have been limited by slow parasite killing kinetics *in vitro*;^11,18^ therefore, the observed improvement in parasite killing is a substantive finding for the molecules acting through covalent mechanism of action. These compounds with irreversible *Pf*PI4K inhibition are fast acting against *P. falciparum*.

**Figure 5.**
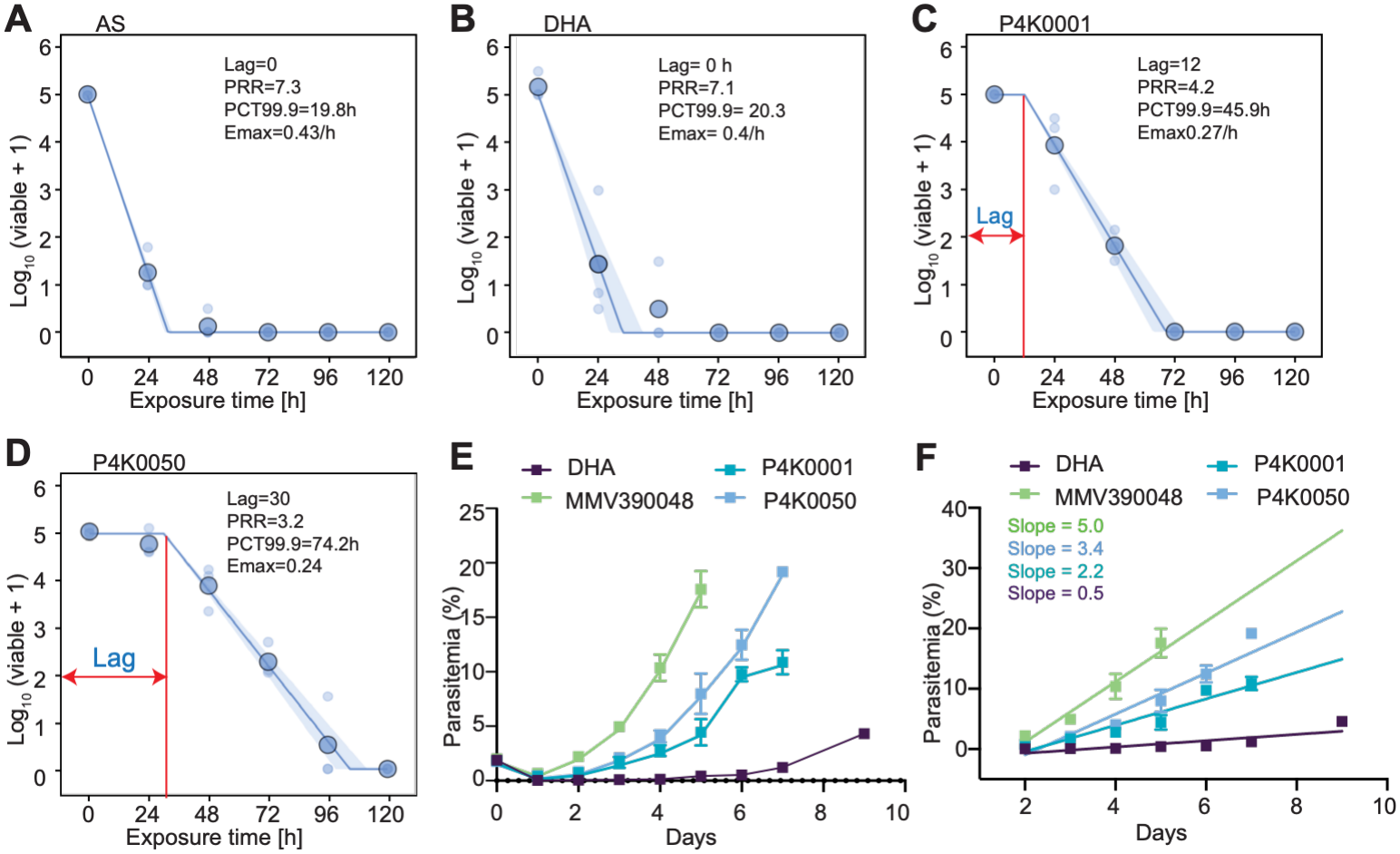
Killing profiles and pharmacodynamic parameters. Parasite reduction ratio (PRR) assays were performed using Cam3.II K13^C580Y^ parasites with (**A**) artesunate (AS), (**B**) dihydroartemisinin (DHA), (**C**) P4K0001 and (**D**) P4K0050. Data from at least three independent biological experiments. Data are presented as mean ± standard error of the mean (SEM) of technical replicates, and ribbons represent the 95% confidence interval. Lag = lag time (h), PRR = parasite reduction ratio, PCT = 99.9% parasite clearance time (h), Emax = maximal killing rate (h^-1^). (**E**) *In vitro* trophozoite-stage recrudescence kinetic assay^24–26h^ (TSKA^24–26h^) was performed with MMV390048 (green), P4K0050 (blue), P4K0001 (teal) and DHA (black). (**F**) Linear regression plot and analysis of parasite growth from day 2 to day 9 in the TSKA^24–26h^ following pulse exposure to drugs on day 0.

### P4K0001 and P4K0050 have low propensity for parasite recrudescence

*Plasmodium* parasites can survive treatment and become detectable again days to weeks after therapy.^44–47^ In theory, an irreversible inhibitor should maintain a prolonged effect on recrudescence compared to a reversible inhibitor after drug is removed. As a control, we used artemisinin, a drug in which it is known that parasite survival occurs critically during the ring stages of the intraerythrocytic life cycle^47^ and which parasite recrudescence has been measured with the ring-stage recrudescence kinetics assay (RSKA^0–24h^) to recapitulate this phenotype *in vitro* to gauge parasite recrudescence after drug pressure has been removed.^46^ At 24 hours post inoculation (0-24_hpi_) ring-stage parasites at 1.5% or 3% parasitemia were exposed to DHA for 3 or 6 hours, after which the drug was washed out and replaced with fresh media, and the culture maintained for seven days (**Figure S8A**). Parasites in all conditions recovered from transient growth arrest after 4 days, and parasites treated for 3 hours reached over 8% parasitemia on day 7 (**Figure S8B**). When parasitemia was plotted against time, parasites treated for 3 hours had a growth slope of 4 compared to slope of 2 for 6 hour-treated parasites (**Figure S8C)**. Treatment with P4K0001 and P4K00050 for 12 hours did not affect 0-24_hpi_ rings (**Figure S8D**), demonstrating stage specificity of these compounds against late-stage parasites.

As *Pf*PI4K-targeting compounds are hypothesized to be active during the trophozoite stage,^19^ we developed the trophozoite stage recrudescence kinetic assay (TSKA^24–26h^) (**Figure S8E**). Parasites were treated with DHA at the concentration of 700 nM for 6 hours, then washed, as previously reported.^46^ DHA-treated trophozoites recrudesced on day 6, with trophozoites treated for 3 hours reaching close to 10% parasitemia on day 9 (**Figure S8F**). The growth slope of trophozoites treated with DHA for 3 hours was 3 compared to 1.5 for those treated for 6 hours, reflecting a two-fold decreased growth rate with increasing treatment time (**Figure S8G**). As expected, it took longer for parasites to recrudescence when treated with DHA at the trophozoite compared to the ring stages (**Figure S8H**), and there was a slower growth rate when treated at the trophozoite stages (**Figure S8I**). TSKA^24–26h^ was then assessed with DHA, P4K0001, P4K0050, or MMV390048. We selected 20× EC_50_ for P4K0001, P4K0050, and MMV390048 which was empirically determined to reduce parasitemia below microscopic detectability without achieving a parasiticidal effect, thus allowing surviving parasites to recrudesce and their recovery kinetics to be measured. Parasites were treated with drug for 12 hours, then washed out and replaced with fresh media and culture was maintained for 9 days (**Figure S8E**). Parasites recrudesced most quickly when treated with MMV390048, followed by P4K0050 and P4K0001, and then DHA (**Figure 5E**). Comparing the parasitemia over time, the growth slope of MMV390048-treated parasites was calculated to be 5.0 compared to 3.4 for P4K0050, 2.2 for P4K0001, and 0.5 for DHA (**Figure 5F**).

Exposure to P4K0001 or P4K0050 resulted in delayed recrudescence and reduced growth rates of recrudesced parasites compared to known reversible *Pf*PI4K inhibitor MMV390048, and inhibitory effects persisted after removal of inhibitor from solution. The decreased rate of recrudescence and improved potency highlight the potential benefits of covalent irreversible inhibitors.

## DISCUSSION

These results demonstrate the clinically validated malaria target *Pf*PI4K can be targeted by irreversible modification of a cysteine near the ATP-binding site, and that this previously unreported mechanism of action provides the covalent inhibitor P4K scaffold with enhanced antimalarial properties compared to prior reversible inhibitors in the literature. Our prior discovery of P4K0001 with anti-*Plasmodium* activity was demonstrated to be reliant on the presence of an electrophilic acrylamide moiety without identification of an intracellular target.^29^ This prompted our team to investigate the mechanism of action for the fragment hit leading to the isolation of resistant mutants with single-point mutations mapping to both a cysteine or nearby lysine on *Pf*PI4K. The homology model for *Pf*PI4K^22^ was utilized to identify the locations of the mutated cysteine and lysine residues and showed the cysteine resides in the ribose binding pocket sandwiched between Thr1360 and Ser1362. Biochemical analysis confirmed covalent modification of the surrogate *Pv*PI4K by the scaffold at the corresponding mutated cysteine and that this was reliant on the proximity to the mutated lysine. *Pf*PI4K was previously a highly sought after anti-malarial clinical target^7^ with many reversible inhibitors in the literature and one, MMV390048, advancing to Phase II trials.^11–14,38^ However, the enzyme was recently deprioritized as an essential target by the Malaria Drug Accelerator consortium^24^ due to the parasite’s relative ease at developing resistance to the reversible inhibitors and because reversible inhibitors are characterized by a slow rate of parasite killing.^18^ Through additional parasitology assays aimed at evaluating these metrics, our data suggests the previously unreported covalent mechanism of action directly improves both of the prior noted liabilities associate with the target. We note that the magnitude of improvement in killing rate differs between the two compounds with the fragment P4K0001 meeting the criteria for a fast-acting agent (log PRR 4.2), whereas the optimized analog P4K0050 is intermediate-acting (log PRR 3.2). Although both exceed the log PRR values reported for reversible *Pf*PI4K inhibitors (2.5 – 2.7), the reduction in killing rate upon optimization for potency is not explained by the present data and indicates that rate of killing will need to be monitored as an independent parameter alongside potency during further development of this series.

These results could open doors to modification of other known *Pf*PI4K scaffolds from reversible to irreversible inhibitors; thus, altering their anti-malarial profile. Both the Cys1361 and Lys1369 are conserved across *Plasmodium* species; however, neither the nucleophilic nor the corresponding basic residue are conserved in the corresponding positions in either human PI4Kα or PI4Kβ (**Figure 1G**). This indicates that covalent inhibition of PI4K may be a *Plasmodium*-specific feature, although a full human kinase selectivity profile of the series is planned for future work. The impact of covalent inhibition of kinase targets is certainly not unprecedented, particularly in the kinase field with an ever-increasing number of irreversible kinase inhibitors are finding clinical application.^48^ This has led to further investment by the field with research aimed at unmasking the targetable cysteinome using innovative chemical biology and computational approaches^49–52^ to aid in development of new targeted covalent inhibitors. It is our opinion, and that of others,^25^ that just as covalent kinase inhibition has revolutionized therapeutic development for indications such as cancer, it may also apply to anti-malarial drug development. The benefits of targeted covalent inhibition in mitigating risk of resistance as an anti-malarial approach has been previously described, with two known applications to covalent proteasome inhibitors,^26,53^ *P. falciparum* cyclin-dependent like protein kinase-3 inhibitors,^27,28^ and arginine tRNA synthetase.^54^ However, to the best of our knowledge this study is the first application of targeted covalent inhibition enhancing the profile of a clinically validated anti-malarial target.

Although the results highlight an impactful contribution to anti-malarial drug discovery there are still limitations to the study. The first we have yet to rule out the possibility of additional targets being engaged in the parasite that are contributing to the overall antiparasitic activity. While there is the possibility of polypharmacology with non-specific cysteine modification, we will note that in the list of initial single-point mutations from resistant isolates, only *Pf*PI4K harbored a cysteine mutation. A second limitation is that while resistant isolates for both P4K0001 and P4K0050 were both mapped to the same cysteine and lysine residues, only P4K0001 was able to stabilize *Pf*PI4K in the intact cell CETSA assay, while attempts were made with P4K0050 it did not stabilize *Pf*PI4K. While it would be ideal for P4K0050 to also generate a thermal stabilization in the orthogonal target identification assay, it should be noted that CETSA, particularly intact cell experiments are dependent on many variables, including detergent, that can alter the hit profile of kinase inhibitors.^55^ *Pf*PI4K may be particularly prone to variability due to the large size of the protein (∼1600 residues) with extended regions predicted to be highly disordered.^22^ Therefore, even though P4K0050 did not stabilize *Pf*PI4K in these initial attempts, the robustness of the standard method for target identification, resistant mutant isolation and sequencing, still yielded to the same mutations with similar shifts in parasite EC_50_ as observed for P4K0001. This suggests the lack of stabilization by P4K0050 in CETSA may be a false-negative dependent on unknown factors. A final limitation for the study is the lack of *in vivo* efficacy in a validated anti-malarial mouse model to compare to MMV390048, or other reversible PI4K inhibitors. Unfortunately, neither P4K0001 nor P4K0050 were able to reach required plasma exposure levels in mice after oral dosing. If dosed intravenously the molecules were also cleared rapidly. At this stage of the project, we are not certain as to the reason for low oral bioavailability or rapid clearance. The acrylamide electrophile is prone to glutathione conjugation either by non-specific reactivity^56,57^ or mediated through glutathione-S-transferase.^58–60^ Therefore, it is plausible the analogs are being conjugated to glutathione and cleared. This will be further investigated and addressed through new analog design as part of future research. However, the lack of *in vivo* efficacy comparison does not preclude the findings of the novel mechanism of action and the altered *in vitro* anti-malarial profile.

In summary, this work detailing a novel mechanism of inhibition for *Pf*PI4K with substantially improved resistance barrier and an improved rate of killing over prior reversible inhibitors has the potential to alter the course of future drug development against this target. These results, paired with recent advances in human kinase inhibitor repurposing toward *Pf*PI4K, collectively have the potential to re-establish *Pf*PI4K stature as an essential, druggable target in the anti-malaria therapeutic landscape.

## METHODS

### General Methods

The recombinant *Pv*PI4K protein (wild-type and mutants) were contracted to Genscript (Piscataway, NJ) for expression and purification in insect cell system according to previously described methods.^7^

### Parasite culture

Cam3.II K13^C580Y^ parasites were a gift from Prof. David A. Fidock (Columbia University Irving Medical Center, New York, NY). Parasites were cultured in donated human O+ erythrocytes purchased from Grifols BioSupplies (Grifols Way, Los Angeles, CA) at 37 °C under hypoxic conditions, as previously described.^61^

### Minimum inoculum of resistance studies

MIR studies were performed as previously described^62^ with the following modifications. For P4K0001, MIR was performed by exposing 10^6^-10^9^ parasites to 17.5 µM (∼3.5 × EC_90_) in triplicate, with two biological replicates. The initial inocula for the first biological replicate was 2.4×10^6^-10^9^, and the second was 3×10^6^-10^9^. The MIR was calculated as previously described.^26^ Combining both biological replicates for P4K0001, four flasks from 10^9^ and 2 flasks from 10^8^ yielded resistance (**Table S1**). The MIR for P4K0001 is ((3×2.4×10^9^) + (3×3×10^9^) + (3×2.4×10^8^) + (3×3×10^8^) + (3×2.4×10^7^) + (3×3×10^7^) + (3×2.4×10^6^) + (3×3×10^6^)) ÷ 6 = 3×10^9^. For P4K0050, parasites were exposed to 550 nM (5 × EC_50_) with a starting inocula of 2.4×10^6^-10^9^. Only parasites from 10^9^ inoculum flasks recrudesced. The P4K0050 MIR is ((3×2.4×10^9^) + (3×2.4×10^8^) + (3×2.4×10^7^) + (3×2.4×10^6^)) ÷ 3 = 2.7×10^9^.

### Whole genome sequencing

The gDNA was obtained from 0.05% saponin-lysed *P. falciparum*-infected erythrocytes using DNeasy Blood and Tissue kit (QIAGEN, Germantown, MD). Library preparation was conducted using the Illumina Nextera DNA Flex protocol, and sequenced using a 2×150bp paired-end strategy on the NextSeq550 to obtain > 100× coverage. Sequence reads were aligned to the *P. falciparum* 3D7 reference genome (PlasmoDB^63^ release 68) using BWA-MEM, then processed with SAMtools to carry out mate correction, sorting, duplicate marking, indexing, and the assessment of mapping statistics and mean sequencing depth. Short variants were identified together in both the parental and resistant parasite lines by using the mpileup and call functions of BCFtools, specifying the ploidy as haploid.^64^ Reads had mapping quality scores ≥ 20, base quality scores ≥ 20, maximum read depth fixed at 3,000, and quality score (QUAL) ≥ 100. Criteria for variant calling was ≤ 5% alternate-allele frequency in parent and ≥ 20% of reads in the corresponding resistant line.

### Sanger sequencing

Genomic DNA was isolated from parasite cultures using DNeasy Blood & Tissue Kit (QIAGEN). The genomic region covering the *Pf*PI4K binding region was amplified by PCR using gene-specific primers (**Table S7**). PCR products were purified using the QIAquick PCR Purification Kit (QIAGEN) and submitted to Azenta Life Sciences (GENEWIZ, South Plainfield, NJ) for Sanger sequencing using both forward and reverse primers on an ABI 3730xl DNA Analyzer. Sequence chromatograms were analyzed, aligned to the *P. falciparum* 3D7 reference genome, and evaluated for variant calls using SnapGene version 8.2.2 (Dotmatics, Boston, MA); variant calls were independently confirmed using the online version of Benchling (Benchling, Inc., San Francisco, CA).

### PvPI4K dose-response assay

Wild-type *Pv*PI4K, *Pv*PI4K^C1327A^, and *Pv*PI4K^K1335I^ were all obtained from Genscript. Kinase inhibition assays were carried out in dose-response using the ADP-Glo™ Kinase Assay kit (Promega). L-α-phosphatidylinositol (Soy) (sodium salt) (PI; Avanti Research, Alabaster, AL cat. 840044) was used as the substrate. The reactions were conducted in 0.5 mL microfuge tubes and transferred into white, small volume 384 well plates. The reaction buffer is 20 mM HEPES, pH 7.5, 10 mM MgCl2, 0.075% v/v Triton X-100 (Sigma Aldrich). *Pv*PI4K (WT, C1327A or K1335I) was diluted to 50 nM based on purity. 10 Half-log serial dilutions at 10× the final target concentration were made for each inhibitor, initial testing was performed with doses ranging from 100 μM to 3 nM (final concentration in well), the concentration range was adjusted based on the initial experiment if required. To each microfuge tube was added 10 μL of reaction buffer, 2 uL of 2 mM soy phosphatidyl inositol (200 μM final concentration in well) and 2 μL of 100 μM ATP (10 μM final concentration in well). 2 μL of the 10X half-log serial dilution in reaction buffer were added to the respective microfuge tubes (final concentrations: 100 μM, 30 μM, 10 μM, 3 μM, 1 μM, 300 nM, 100 nM, 30 nM, 10 nM, 3 nM). 4 μL of 50nM protein solution was added to the microfuge tube (final concentration in well 10 nM) to initiate the kinase reaction. The kinase reaction mixture was incubated at room temperature for 1 h. 2 μL of the ADP-Glo reagent was added to the respective number of wells, this was followed by the addition of 3 μL of the kinase reaction mixtures into wells. The plate was then incubated for an additional 1 h at room temperature. 2 μL of the Kinase Detection Reagent was then added to each well and incubated one final time for 1 h. The well plate was sealed with adhesive foil prior to each incubation. The luminescent signal was measured using the BioTek Synergy Neo 2 Multimode Plate Reader. The data was normalized to the 100% activity control (≤1% DMSO) and the 0% activity non-enzyme control. The mean IC_50_ values were calculated from N ≥ 3 independent experiments, each with technical triplicates.

### Expression and Purification of Legionella DrrA_340–647_

*Legionella* DrrA_340–647_ protein was expressed and purified according to previously reported protocols^36^ and described in brief here. The gene was subcloned into a modified pET19 vector (Novagen) with an N-terminal hexa-histidine (His) tag and a tobacco etch virus (TEV) protease cleavage sequence. *Le*DrrA was expressed in *Escherichia coli* (BL21-Rosetta^TM^ 2) at 18°C after induction with 0.2 mM isopropyl-β-dithiogalactopyranoside for 16 hours. After bacterial cell lysis, the supernatant was applied to nickel–nitrilotriacetic acid (Ni–NTA) chromatography, and protein was eluted with a linear Imidazole gradient (5 – 500 mM) in buffer A (20 mM HEPES (pH 7.5), 100 mM NaCl, 5% Glycerol, and 1mM β-mercaptoethanol). Fractions containing *Le*DrrA_340–647_ were pooled and digested with hexa-Histidine-tagged TEV protease while dialysing against buffer A to remove imidazole. Uncleaved protein and TEV protease were removed by passing the TEV-digested *Le*DrrA sample over the Ni–NTA column for the second time, and the concentrated sample of His-tag-free *Le*DrrA was subjected to size exclusion chromatography (Sephacryl S-100 16/60, GE Healthcare) in buffer containing 20 mM HEPES (pH 7.5), 50 mM NaCl, 2 % Glycerol, and 2 mM dithiothreitol. The protein was concentrated to 20 mg/ml, flash-frozen in liquid nitrogen, and stored at −80°C freezer.

### PvPI4K DrrA Jump Dilution

*Pv*PI4K proteins obtained from Genscript were utilized with L-α-phosphatidylinositol (Soy) (sodium salt) (PI; Avanti Research, cat. 840044) as the *Pv*PI4K substrate. BODIPY FL Phosphatidylinositol 4-phosphate (PI4P-tracer; Echelon Biosciences, cat. C-04F6) was used as the DrrA pre-bound tracer. “Ultra-pure ATP” was acquired from the ADP-Glo™ Kinase Assay kit (Promega). The reaction buffer is 20 mM HEPES, pH 7.5, 10 mM MgCl_2_, 0.075% v/v Triton X-100. A 20× IC_50_ solution of the inhibitor is made. A microfuge tube was charged with 49.5 μL of 400 μM PI, 20 μM ATP mixture and 49.5 μL of 400 nM DrrA, 400 nM PI4P-tracer mixture (final concentrations; 200 μM PI, 10 μM ATP, 200 nM DrrA and 200 nM PI4P-tracer). Another microfuge tube is charged with 5 μL of 2 μM (200×) Enzyme and 5 uL 20× Inhibitor IC_50_. Both solutions are pre-incubated individually for 1 h. Following pre-incubation 1 μL of the 100× Enzyme, 10× inhibitor IC_50_ solution was diluted 100-fold into the detection solution (DrrA, PI4P-tracer, ATP and PI). 10 μL from the diluted solution was transferred into a black low volume Corning® 384 well microplate, and the fluorescence polarization was measured with BioTek Synergy Neo 2 Multimode Plate Reader every 2 minutes over 1.5 to 2.5 h. Each experiment was done with technical triplicate and the inhibitors where covalent character was determined from N ≥ 2, independent experiments. The FP curves were compared to 100% activity control (≤1% DMSO) and the 0% activity non-enzyme control to support. Inhibitors with FP endpoints within 10% of the 100% activity control were declared reversible, inhibitors with FP endpoints withing 10% of the 0% control were declared irreversible and inhibitors between that range were determined to be partially inactivating.

### Bottom-up proteomics covalent adduct confirmation

Wild-type *Pv*PI4K was diluted with the reaction buffer (20 mM HEPES, pH 7.5, 10 mM MgCl_2_, 0.075% v/v Triton X-100 (Sigma Aldrich)) to a final concentration of 2 μM. Fresh inhibitor stocks (dissolved in DMSO) were diluted with the reaction buffer to a concentration of 100 μM inhibitor solution (1% DMSO). Fresh stocks of 200 mM N-ethylmaleimide (NEM) were prepared in pure ethanol. For each sample, 198 μL of the protein solution was added to a microfuge tube covered in foil and 2 μL of the inhibitor solution was added, resulting in a 2:1 protein to inhibitor ratio, the microfuge tube was inverted 5 times and then left to incubate at room temperature for 2 hours. Following incubation 5 uL of the 200 mM NEM solution was added to the microfuge tube, which was then inverted 3-5 times and left to incubate for 10 min. The solutions were then submitted for digestion and analysis. Experiments were performed in triplicate.

The *Pv*PI4K proteins incubated with P4K0001 and P4K0050 were subjected to acetone precipitation. The precipitated proteins were then digested in solution following the protocol described by Thirumalaikumar et al.^65^ Digestion was performed with trypsin (Thermo Fisher Scientific, A40007) or chymotrypsin (Thermo Fisher Scientific, V1061) according to the manufacturers’ recommendations. The resulting peptides were desalted using C18 clean-up columns (Thermo Fisher Scientific, 89873), quantified, and loaded onto an Orbitrap Exploris 480 mass spectrometer. Dried peptides obtained were reconstituted in 5% ACN and 0.1% formic acid before being analyzed by HPLC-MS/MS using equipped with an Ultimate 3000 HPLC (Thermo Fisher Inc., Waltham, MA) and a 25 cm × 150 µm × 1.5 µm Pepsep (Brucker Daltonics). Approximately 0.4 µg of peptides were loaded on a trap column (150 mm long × 75 µm id, 3 µm particle size, 100 Å C18 medium) and separated on a 25 cm analytical column. A 130 min elution gradient was constructed by mixing mobile phase solvent A (0.1% FA in water) with solvent B (80% ACN, 0.1% FA in water). Ten percent of solvent B was initially used and increased to 42% at 80 min, 55% at 100 min, 95% at 100.1 min, and 95% at 120 min, at which point the gradient was held for 10 min before reverting back to start condition. All the data were acquired using an Orbitrap 480-Exploris MS (Thermo Fisher Inc., Waltham, MA). The mass spectrometry was operated at a positive mode using a DDA mode. The MS settings were kept as same as Marco et al.^66^ Briefly, MS1 spectra were acquired at 60,000 resolution with a scan range 375–1200 *m*/*z*, and data-dependent HCD MS2 spectra (cycle time 3 s) were acquired at 15,000 resolution. The performance of the instrument was analyzed by Hela digest before and after the run.

#### Data analysis

The raw data were analyzed using Proteome Discoverer v3.3 with the settings described in Thirumalaikumar et al.^65^ In addition, cysteine modifications (+426.49 Da for P4K0050 and +286.15 Da for P4K0001) were included in the search as variable modifications. The resulting peptides were manually evaluated for precursor and fragment ions, based on the expected molecular masses, using the University of Washington’s Proteomics Resource peptide fragment calculator. Precursor and fragment ion data were exported from Proteome Discoverer and plotted using R-Studio.

### In Silico PfPI4K homology Model Docking

Covalent docking was performed using CovDock (Schrödinger 2024-2) within the maestro interface. All docking procedures were conducted using the *Pf*PI4K homology model constructed by Fienberg et al.^22^ The protein was prepared using the Protein Preparation Wizard: hydrogen atoms were removed and re-added, bond orders were assigned using CCD, protonation states were assigned using PROPKA at pH 7.4 and waters were sampled and removed. Restrained energy minimization was done using the S-OPLS force field with a heavy atom RMSD convergence of 0.30 Å. Ligands were prepared separately using LigPrep (Schrödinger 2024-2) with OPLS4 force field and Epik ionization states at pH 7.4 ± 1.0, with a maximum of 8 ionization states to ensure an exhaustive output for each ligand. Covalent docking was performed against Cys1361 via Michael addition in affinity scoring mode. The docking grid was defined using the binding pose of MMV390048,^19^ centered at coordinates (6.94, 335.65, 8.14) with an inner box of 10 × 10 × 10 Å and an outer box of 25.5 × 25.5 × 25.5 Å. CovDock was used in pose prediction mode (thorough), the top ranked pose per ligand based on MM-GBSA scoring was selected for visualization and analysis in PyMOL.

### Label-free kinetic assays via high-throughput mass spectrometry

Kinetic evaluation of *Pv*PI4K was carried out using an automated high-throughput (HT) mass spectrometry (MS) platform based on desorption electrospray ionization (DESI). DESI is an ambient ionization technique which allows for the direct generation of ions from complex condensed-phase samples in the open air and without the need for sample preparation.^40,67^ All *Pv*PI4K assays were performed using a new-generation HT-DESI-MS platform that has been previously described.^68–70^ together with the general workflow of this approach.^41,71^ Briefly, the system is comprised of a Vantage 2.0 fluid handling workstation (Hamilton Company, Reno, NV) seamlessly integrated with a Xevo G2-XS quadrupole time-of-flight mass spectrometer equipped with a prototype AutoDESI source and a DESI XS sprayer (Waters Corporation, Milford, MA), as well as a heated transfer capillary built in house. Bioassays are prepared in twintec polypropylene PCR 384-well plates (Eppendorf, Enfield, CT) via automated fluid transfers, incubated off-deck and then quenched before being spotted onto DESI plates. DESI plates are made in house by coating custom-sized soda-lime glass slides (Abrisa Technologies, Santa Paula, CA) with a Zytex-G115 porous PTFE membrane (Saint Gobain, Wayne, NJ) using a light layer of low VOC Spray Mount adhesive (3M, Saint Paul, MN). Quenched bioassay aliquots (∼150 nL) are spotted onto DESI plates in an active plate nest position on the fluid handling workstation and using a 384 floating pin tool (V&P Scientific, San Diego, CA). By offsetting the pinning positions, up to 6,144 distinct samples (equivalent to sixteen 384-well plates) can be spotted onto a single DESI plate. The center-to-center distance across samples in this high-density array is 1.125 mm and the spotted sample size is 800 µm. For all *Pv*PI4K experiments, four replicates were spotted for each assay plate resulting in 1,536-sample arrays on DESI plates and allowing for four technical replicates to be analyzed for each individual sample.

Once spotted, DESI plates are automatically transfer via a track gripper to the AutoDESI stage coupled to the mass spectrometer. Array positions are calibrated with high precision using dye marks spotted near the corners of each DESI plate. After on-stage calibration, DESI plates are automatically screened in a spot-to-spot manner via active contact closure control of the instrument and synchronized 3D motion control of the AutoDESI stage. Raw mass spectra are continuously acquired throughout each plate within a single data file, which is then parsed, assigning specific spectral data to each screened sample. A custom MATLAB (Mathworks, Natick, MA) app is finally used for automatic data processing providing average ion intensities for qualitative analysis or ion ratios as quantitative responses.

*Pv*PI4K assays were performed using 1-palmitoyl-2-oleoyl-sn-glycero-3-phosphoinositol (16:0-18:1 PI ammonium salt; Avanti Research) and ATP (Promega) as substrates. All assays were carried out in 20 mM HEPES pH 7.4 (Fisher Scientific, Fair Lawn, NJ) with 2 mM MgCl_2_ (Fisher Scientific) and 0.075% Triton X-100 and were quenched by addition of one assay volume of an aqueous solution of 40 mM EDTA (Sigma Aldrich). For quantitative analysis, 1,2-dioleoyl-sn-glycero-3-phospho-(1’-myo-inositol) (18:1 PI ammonium salt; Avanti Research) was used as internal standard and was spiked as part of the quenching solution (20 mM initial concentration). Stock solutions of all reagents were aliquoted and stored at −80° C, and working solutions were freshly prepared before each experiment.

All kinetic experiments were performed under identical concentrations of *Pv*PI4K (10 nM) and ATP (500 µM; selected based on literature reports)^72,73^ with three independent biological replicates per evaluated condition (for a total of 12 measurements -including technical and independent replicates-per unique reaction). For substrate titration experiments (i.e., *K*_M_), the 16:0-18:1 PI concentration varied from 5 to 200 µM and reaction aliquots were quenched every 30 seconds for 5.5 minutes to calculate initial reaction velocities (i.e., slope of the reaction progress curve). These velocities, as a function of substrate concentration were used to estimate the *Pv*PI4K kinetic parameters. Reactions were initiated by addition of the PI substrate after mixing *Pv*PI4K and ATP. Note that a decrease in activity was observed at the highest 16:0-18:1 PI concentrations, in agreement with literature reports on the inhibition of PI kinases by their substrates and products.^73,74^ Apparent kinetic parameters were obtained using a substrate inhibition model via non-linear curve fitting in OriginPro 2025 (OriginLab Corporation, Northampton, MA). Covalent inhibition kinetics were evaluated under a fixed 16:0-18:1 PI concentration (50 µM) and varying the concentration of inhibitors across appropriate ranges based on their activity (5-150 µM for P4K0001; 0.025-8 µM for P4K0050). Experiments were carried out following a co-incubation approach under conditions where uninhibited controls showed completely linear response over time. For this, reaction aliquots were quenched every 20 seconds for 5 minutes. All reactions were initiated by addition of ATP and then *Pv*PI4K to a mixture of the PI substrate and the covalent inhibitor of interest, and the amount of DMSO in the assay was kept constant at 1%. Reaction progress curves were fitted via non-linear methods using OriginPro 2025 (OriginLab Corporation) to obtain observed reaction rates (*k*_obs_) which were subsequently utilized to estimate apparent inhibition constants (*K*_i_^app^) and maximum rates of inactivation (*k*_inact_). Assays and data fitting were carried out following well established methods for the study of covalent inhibitors,^75,76^ which have been successfully implemented using HT-DESI-MS-generated biochemical data.^69^ HT-DESI-MS conditions were identical across all *Pv*PI4K experiments. MS analysis was carried out in the negative ion mode with the target enhancement feature on and centered on *m/z* 880. A custom quadrupole profile was selected with a 100% ramp between *m/z* 830 and *m/z* 930. DESI was performed using methanol as spray solvent delivered via an external syringe pump (Hamilton Company, Reno, NV) at a constant flow of 2 µL/min. Nitrogen was used as nebulizing gas and its pressure was regulated on the stage at 12.5 psi. A low spray voltage (0.65 kV) was used for DESI. The heated transfer capillary was set as 450 °C whereas the source temperature was controlled at 125 °C. All other instrumental parameters were used at their default values within the instrument “Sensitivity” settings. HT-DESI-MS analysis was performed following a zig-zag pattern within each sample spot with an overall screening throughput of ∼1 sample per second. The intensities of the 16:0-18:1 PI substrate (*m/z* 835.5), its phosphorylated product 16:0-18:1 PI4P (*m/z* 915.5) and the spiked internal standard (*m/z* 861.5) were automatically extracted, and ion ratios (substrate or products vs. internal standard) were calculated. Absolute quantitation of the PI substrate was carried out using an external calibration of its ion ratio to the internal standard (**Figure S9**). However, better quantitative performances at early reaction times were obtained via monitoring of the reaction product ion ratio to the internal standard, albeit external calibration of these values was not possible due to the lack of commercial standards for the enzymatic PIP product. To overcome this challenge, we indirectly validated the linear response between the ion ratio and the concentration of the PI4P product by comparing the responses of the substrate- and product-to-internal standard ratios (**Figure S10A** and **S10B**, respectively) and demonstrating they are directly linearly proportional. From these comparisons, it can be concluded that the product-to-internal standard ion ratio is linearly proportional to the product concentration in the assay, and thus it can be used as a dimensionless value for the estimation of *K*_M_ as well as *K*_i_^app^ and *k*_inact_.

### 72-hour growth inhibition assays

Parasites were exposed to 100 µM P4K0001 and 3 µM P4K0050, serially diluted 1:2 and incubated for 72 hours. Parasites were exposed to < 0.2% DMSO. 10 uL sample was incubated with 40 uL of stain consisting of 100 nM MitoTracker™ Deep Red FM (Thermo Fisher Scientific, Waltham, MA) and 1× SYBR Green I (Thermo Fisher Scientific) in 1× PBS for 30 min at 37°C under hypoxic conditions. 100 µL of 1× PBS was then added, followed by measurement on the NovoSampler® Pro (Agilent Technologies, Inc., Santa Clara, CA, USA) by detecting 10,000 events. Data were analyzed using NovoExpress software, then calculations were performed using Microsoft Excel and GraphPad Prism 7.0 (GraphPad Software, San Diego, CA). Significance was determined using a Mann-Whitney *U* test with an alpha value set at 0.05.

### Parasite reduction ratio (PRR) assay

PRR assay was performed following PRR assay version 2 using cultures that had at least 80% rings.^42^ Parasites were incubated at 37 °C with culture medium (which served as growth control) or 10× EC_50_ for each of the drugs: 30 µM P4K0001, 1 µM P4K0050, 0.29 µM artesunate (AS), or 0.1 µM dihydroartemisinin (DHA). Parasites were cultured in 12-well plates at 2 mL, 2% hematocrit, and 0.3% parasitemia for each time point. Compounds and/or culture medium were replenished every 24 hours. At 0, 24, 48, 72, 96, and 120 hours, 2 mL aliquots were sampled from the corresponding wells. The compound was removed by washing three times with 10 mL of culture medium. Parasite growth controls were washed with culture medium at 0 hours and 48 hours. Then, in 96-well plates, two technical replicates of each aliquot were serially diluted 1:4 (this day is designated as day 0) and incubated for 14 days at 37°C. On day 7, the culture medium was replenished with 2% hematocrit. On day 14, viable parasites were enumerated either by flow cytometer as described above, or by Malstat assay.^77^ The Malstat assay was performed by aliquoting 10 µL culture samples into 100 µL reaction mixture containing Malstat reagent (100 mM Tris-HCl, 0.2 M L-lactic acid, and 0.2% [v/v] Triton X-100), 10 µM 3-acetylpyridine (Millipore Sigma, St. Louis, MO), 200 µg/mL nitroblue tetrazolium (Promega, Madison, WI), and 64 µg/mL diaphorase (Millipore Sigma, Burlington, MA). The purple color change associated with parasitized RBCs was detected by measuring absorbance at 650 nm using a plate reader (Tecan US, Inc., Morrisville, NC). Data were analyzed using the R script (https://github.com/annab3ll3/PRR-assay-V2.git), which is publicly available (accessed on 23 June 2024).

### In vitro ring-stage recrudescence kinetic assay (RSKA^0–24hpi^)

This assay was performed as previously described.^46^ Parasites at 0-24_hpi_ rings were obtained as described above. Cultures with an initial starting parasitemia of 2% and 2% hematocrit were treated with ∼20× EC_50_ of each compound: 60 µM P4K0001, 1.8 µM P4K0050, or 0.5 µM MMV390048 for 12 hours, or 700 nM DHA for 6 hours (a pharmacologically relevant dose^78^). Parasitemia was measured daily with flow cytometry to monitor the kinetics of recrudescence over 7 days. Growth rate after re-emergence was computed using a linear regression model to assess the relationship between the day of re-emergence and day 7 parasitemia in the *in vitro* RSKA^0–24hpi^. A *p*-value < 0.05 was considered statistically significant for all analyses.

### In vitro trophozoite-stage recrudescence kinetic assay (TSKA^24–26hpi^)

This assay is performed as RSKA^0–24hpi^ but with 24-26_hpi_ trophozoite-stage parasites obtained as described above. The monitoring days were extended to 9 days, and the growth rate analysis, as described above, was extended from 7 to 9 days.

### Chemistry General Methods

^1^H and ^13^C NMR spectra were recorded on a Bruker DRX500 spectrometer (operating at 500 and 126 MHz) or Bruker DRX800 spectrometer (operating at 800 and 201 MHz) in DMSO-d_6_ or CDCl_3_ or CD_3_OD with or without the internal standard of TMS at 0.05% v/v. The chemical shifts (δ) are reported as parts per million (ppm), and the coupling constants are reported as s = singlet, bs = broad singlet, d = doublet, t = triplet, q = quartet, dd = doublet of doublet, m = multiplet. The purity of all final compounds was >95% purity as assessed by HPLC according to current guidelines for publication. Final compounds were analyzed on an Agilent 1260 series chromatograph. The chromatographic method utilized a Thermo Scientific Hypersil GOLD C-18 analytical column. UV detection wavelength = 254 nm; flow rate = 1.0 mL/min; solvent = acetonitrile/ water for reverse phase. Mobile phases contain 0.1% v/v formic acid. The mass spectrometer used was an Advion CMS-L Compact Mass Spectrometer with an ESI or an APCI source. Samples were solubilized in organic solvent for use of the atmospheric solids analysis probe (ASAP) for APCI analysis. Compounds were generally prepared according to procedures detailed below and shown in **Scheme S1**. P4K0001 and P4K0002 have been previously reported.^29^

### General procedure A for the synthesis of intermediates 5 – 8 described in detail for 5

A mixture of commercially available starting materials **1 – 4** (3 mmol, 1.0 eq), tert-butyl piperazine-1-carboxylate (3.3 mmol, 1.1 eq), sodium iodide (0.3 mmol, 0.1 eq) and Et_3_N (4.5 mmol, 1.5 eq) in acetonitrile (10 mL) was heated at 80 °C for 2 h. After cooling, the reaction mixture was diluted with water, extracted with DCM, washed with brine, and concentrated. The crude products were crystallized from ethanol–water to afford pure products **5 – 8** respectively in good yields. These products **5 – 8** were used for next steps.

### tert-Butyl 4-(1,6-dimethyl-1H-pyrazolo[3,4-d]pyrimidin-4-yl)piperazine-1-carboxylate (**5**)

General procedure A was used with 4-chloro-1,6-dimethyl-1H-pyrazolo[3,4-d]pyrimidine **1** (546 mg, 3 mmol, 1.0 eq) was used to synthesize tert-butyl 4-(1,6-dimethyl-1H-pyrazolo[3,4-d]pyrimidin-4-yl)piperazine-1-carboxylate **5** as a solid (867 mg, 2.61 mmol, 87% yield). ^1^H NMR (500 MHz, DMSO-d_6_) δ 8.22 (s, 1H), 3.91 (t, *J* = 5.4 Hz, 4H), 3.86 (s, 3H), 3.49 (br, s, 4H), 2.43 (s, 3H), 1.43 (s, 9H). APCI-MS (m/z): [M+H]^+^ calcd. for C_16_H_25_N_6_O_2_: 333.2, found: 333.4.

### tert-Butyl 4-(6-methyl-1H-pyrazolo[3,4-d]pyrimidin-4-yl)piperazine-1-carboxylate) (**6**)

General procedure A was used with 4-chloro-6-methyl-1H-pyrazolo[3,4-d]pyrimidine **2** (504 mg, 3 mmol, 1.0 eq) was used to synthesize tert-butyl 4-(6-methyl-1H-pyrazolo[3,4-d]pyrimidin-4-yl)piperazine-1-carboxylate) was used **6** as a white solid (796 mg, 2.50 mmol, 83.5 % yield). ^1^H NMR (500 MHz, DMSO-d6) δ 11.49 (s, 1H), 7.10 (dd, *J* = 3.6, 2.4 Hz, 1H), 6.56 (dd, *J* = 3.6, 1.9 Hz, 1H), 3.86 – 3.81 (m, 4H), 3.46 (t, *J* = 5.4 Hz, 4H), 2.38 (s, 3H), 1.43 (s, 9H). APCI-MS (m/z): [M+H]^+^ calcd. for C_15_H_23_N_6_O_2_: 319.19, found: 319.5.

### tert-Butyl 4-(1-isopropyl-6-methyl-1H-pyrazolo[3,4-d]pyrimidin-4-yl)piperazine-1-carboxylate (**7**)

General procedure A was used with 4-chloro-1-isopropyl-6-methyl-1H-pyrazolo[3,4-d]pyrimidine **3** (630 mg, 3 mmol, 1.0 eq) was used to synthesize tert-butyl 4-(1-isopropyl-6-methyl-1H-pyrazolo[3,4-d]pyrimidin-4-yl)piperazine-1-carboxylate **7** as a solid (609 mg, 2.34 mmol, 78% yield). ^1^H NMR (500 MHz, DMSO) δ 8.21 (s, 1H), 5.02 (sept, *J* = 6.7 Hz, 1H), 3.91 (t, *J* = 5.4 Hz, 4H), 3.53-3.47 (br s, 4H), 2.43 (s, 3H), 1.43 (s, 9H), 1.42 (s, 3H), 1.40 (s, 3H). APCI-MS (m/z): [M+H]^+^ calcd. for C_18_H_28_N_6_O_2_: 361.2, found: 360.9.

### tert-Butyl 4-(6-chloro-1-methyl-1H-pyrazolo[3,4-d]pyrimidin-4-yl)piperazine-1-carboxylate (**8**)

General procedure A was used with 4,6-dichloro-1-methyl-1H-pyrazolo[3,4-d]pyrimidine **4** (609 mg, 3 mmol, 1.0 eq) was used to synthesize tert-butyl 4-(6-chloro-1-methyl-1H-pyrazolo[3,4-d]pyrimidin-4-yl)piperazine-1-carboxylate **8** as an orange solid (1.04 g, 2.97 mmol, 99% yield). ^1^H NMR (500 MHz, DMSO-d6) δ 8.33 (s, 1H), 3.93 – 3.88 (m, 4H), 3.87 (s, 3H), 3.52 (br, s, 4H), 1.43 (s, 9H). APCI-MS (m/z): [M+H]^+^ calcd. for C_15_H_22_ClN_6_O_2_: 353.15, found: 353.7.

### 1-(4-(1,6-Dimethyl-1H-pyrazolo[3,4-d]pyrimidin-4-yl)piperazin-1-yl)prop-2-en-1-one (**P4K0001**)

Intermediate **5** (250 mg, 722 μmol, 1.0 eq) was dissolved in a 1:1 DCM and TFA (in excess) at 0 °C. The mixture was stirred at room temperature for 60 min. Solvent and volatiles were removed under reduced pressure and made azeotrope with Toluene (2 mL) and MeOH (0.5 mL) and then evaporated and repeated twice to completely remove TFA. The crude product was dissolved in THF (3 mL) and Et_3_N (211 μL, 1.52 mmol, 2.1 eq) and acryloyl chloride (64.5 μL, 794 μmol, 2.1 eq) were sequentially added at 0 °C. The reaction was stirred for 2 hours at room temperature. After TLC analysis, solvent and volatiles were removed under reduced pressure. The crude product was directly purified by silica gel column chromatography using 0 −5% MeOH in DCM as an eluent to get **P4K0001** as a white solid (72 mg, 250 μmol, 35 %). ^1^H NMR (500 MHz, DMSO-d_6_) δ 8.21 (s, 1H), 6.82 (dd, *J* = 16.7, 10.4 Hz, 1H), 6.17 (dd, *J* = 16.7, 2.3 Hz, 1H), 5.74 (dd, *J* = 10.4, 2.3 Hz, 1H), 4.01 – 3.92 (m, 4H), 3.87 (s, 3H), 3.78 – 3.68 (m, 4H), 2.45 (s, 3H). ^13^C NMR (126 MHz, DMSO-d_6_) δ 164.5, 163.6, 156.3, 154.8, 132.6, 128.1, 127.8, 98.0, 44.3, 40.9, 33.5, 26.0.

HPLC retention time: 4.765 min. HPLC purity: 99.5%. HRMS (m/z): [M+H]^+^ calcd. for C_14_H_19_N_6_O: 287.1620, found: 287.1617.

### 1-(4-(1,6-Dimethyl-1H-pyrazolo[3,4-d]pyrimidin-4-yl)piperazin-1-yl)propan-1-one (P4K0002)

Synthesized by following the same procedure described for P4K0001. Intermediate **5** (110 mg, 331 μmol, 1.0 eq). Boc-group was deprotected using excess TFA, Et_3_N (60.2 μL, 432 μmol, 2.5 eq) and propionyl chloride (14.0 μL, 173 μmol, 2.0 eq) were used in place of acryloyl chloride. P4K0002 was isolated as a white solid (49 mg, 170 μmol, 38 %). ^1^H NMR (800 MHz, DMSO-d_6_) δ 8.20 (s, 1H), 3.98 (t, *J* = 5.5 Hz, 2H), 3.91 (t, *J* = 5.4 Hz, 2H), 3.87 (s, 3H), 3.64-3.62 (br, m, 4H), 2.44 (s, 3H), 2.37 (q, *J*= 7.4 Hz, 2H), 1.02 (t, *J* = 7.4 Hz, 3H). ^13^C NMR (126 MHz, DMSO-d_6_) δ 171.7, 163.6, 156.3, 154.8, 132.6, 98.0, 44.9, 40.0, 33.5, 25.9, 25.6, 9.25. HPLC retention time: 5.697 min HPLC purity: >99% HRMS (m/z): [M+H]^+^ calcd. for C_14_H_21_N_6_O: 289.1776, found: 289.1772.

### 1-(4-(6-Methyl-1H-pyrazolo[3,4-d]pyrimidin-4-yl)piperazin-1-yl)prop-2-en-1-one (P4K0003)

Synthesized by following the same procedure described for P4K0001. Intermediate **6** (150 mg, 471 μmol, 1.0 eq). Boc-group was deprotected using excess TFA, Et_3_N (164 μL, 1.18 mmol, 2.5 eq) and acrylic anhydride (65.2 μL, 565 μmol, 1.2 eq) were used. P4K0003 was isolated as a white solid (36 mg, 132 μmol, 28 %). ^1^H NMR (500 MHz, DMSO-d_6_)) δ 13.35 (s, 1H), 8.20 (s, 1H), 6.82 (dd, *J* = 16.6, 10.4 Hz, 1H), 6.17 (dd, *J* = 16.6, 2.4 Hz, 1H), 5.74 (dd, *J* = 10.4, 2.4 Hz, 1H), 3.96 (br, s, 4H), 3.74 (br, d, 4H), 2.41 (s, 3H). ^13^C NMR (201 MHz, DMSO-d_6_) δ 164.5, 163.5, 156.8, 156.3, 133.5, 128.1, 127.6, 97.5, 44.3, 40.9, 25.9. HPLC retention time: 4.802 min. HPLC purity: 97.3%. HRMS (m/z): [M+H]^+^ calcd. for C_13_H_17_N_6_O: 273.1463, found: 273.1460.

### 1-(4-(1-Isopropyl-6-methyl-1H-pyrazolo[3,4-d]pyrimidin-4-yl)piperazin-1-yl)prop-2-en-1-one (P4K0013)

Synthesized by following the same procedure described for P4K0001. Intermediate **7** (75 mg, 290 μmol, 1.0 eq), Et_3_N (60.0 μL, 430 μmol, 1.5 eq) and acryloyl chloride (26.0 μL, 320 μmol, 1.1 eq) were used. P4K0013 was isolated as white solid (38 mg, 122 μmol, 42 %). ^1^H NMR (500 MHz, DMSO-d_6_) δ 8.22 (d, *J* = 5.8 Hz, 1H), 6.82 (dd, *J* = 16.7, 10.4 Hz, 1H), 6.16 (dd, *J* = 16.7, 6.1 Hz, 1H), 5.74 (d, *J* = 10.4 Hz, 1H), 5.03 (p, *J* = 6.6 Hz, 1H), 3.97 (br, d, 4H), 3.80 – 3.68 (m, 4H), 2.45 (s, 3H), 1.41 (d, *J* = 6.4 Hz, 6H) ^13^C NMR (126 MHz, DMSO-d_6_) δ 164.5, 163.5, 156.3, 153.9, 132.5, 128.1, 127.7, 98.2, 47.4, 44.23, 40.9, 26.0, 21.8. HPLC retention time: 5.325 min. HPLC purity: 97.6%. HRMS (m/z): [M+H]^+^ calcd. for C_16_H_23_N_6_O: 315.1933, found: 315.1939.

### General procedure for the synthesis of intermediates 9 – 12

A microwave reaction vial (25 mL) was charged with **8** (1.0 equiv), arylboronic acid or pinacol ester (1.2 equiv) and aqueous sodium carbonate (2M, 2.0 to 3.0 equiv) in 1,4-Dioxane (6 mL). Argon was bubbled through the mixture for 15 min. Then, bis(triphenylphosphine)palladium(II) chloride (0.1 equiv) was added to the vial. The vial was sealed, put into the microwave reactor at 100 °C for 1 hour. The resulting mixture was filtered through a celite pad. Water was added to the filtrate and was used to extract with ethyl acetate (3 x 40 mL) the organic was washed with brine, separated, dried over sodium sulfate and concentrated in vacuo. The resulting residue was purified via flash chromatography using 0-50% EtOAc in hexane as an eluent to afford corresponding intermediates **9 – 12**, respectively.

### tert-Butyl 4-(1-methyl-6-phenyl-1H-pyrazolo[3,4-d]pyrimidin-4-yl)piperazine-1-carboxylate (9)

Phenylboronic acid (364 mg, 3 mmol, 1.2 eq) was used to synthesize **9** as a solid (391 mg, 990 μmol, 33% yield). ^1^H NMR (500 MHz, DMSO-d_6_) δ 8.47 – 8.45 (m, 2H), 8.31 (s, 1H), 7.51 −7.48 (m, 3H), 4.04 (br, s, 4H), 3.99 (s, 3H), 3.56 (br, s, 4H), 1.44 (s, 9H). APCI-MS (m/z): [M+H]^+^ calcd. for C_21_H_27_N_6_O_2_: 395.20, found: 395.00.

### tert-Butyl 4-(1-methyl-6-(4-(methylsulfonyl)phenyl)-1H-pyrazolo[3,4-d]pyrimidin-4-yl)piperazine-1-carboxylate (10)

4,4,5,5-tetramethyl-2-(4-(methylsulfonyl)phenyl)-1,3,2-dioxaborolane (288 mg, 1.02 mmol, 1.2 eq) was used to synthesize **10** as an orange solid (261 mg, 552 μmol, 65% yield). ^1^H NMR (500 MHz, DMSO-d_6_) δ 8.67 (d, *J* = 8.8 Hz, 2H), 8.36 (s, 1H), 8.04 (d, *J* = 8.8 Hz, 2H), 4.07 (br, s, 4H), 4.02 (s, 3H), 3.57 (br, s, 4H), 3.27 (s, 3H), 1.45 (s, 9H). APCI-MS (m/z): [M+H]^+^ calcd. for C_22_H_29_N_6_O_4_S: 473.22, found: 473.90.

### tert-Butyl 4-(1-methyl-6-(3-(methylsulfonyl)phenyl)-1H-pyrazolo[3,4-d]pyrimidin-4-yl)piperazine-1-carboxylate (11)

4,4,5,5-tetramethyl-2-(3-(methylsulfonyl)phenyl)-1,3,2-dioxaborolane (288 mg, 1.02 mmol, 1.2 eq) was used to synthesize **11** as an orange solid (264 mg, .56 mmol, 66% yield). ^1^H NMR (500 MHz, DMSO-d_6_) δ 8.90 (t, *J* = 1.8 Hz, 1H), 8.78 (dt, *J* = 7.8, 1.4 Hz, 1H), 8.36 (s, 1H), 8.08 – 8.05 (m, 1H), 7.80 (t, *J* = 7.8 Hz, 1H), 4.06 (br, s, 4H), 4.02 (s, 3H), 3.58 (br, s, 4H), 3.30 (s, 3H), 1.44 (s, 9H). APCI-MS (m/z): [M+H]^+^ calcd. for C_22_H_29_N_6_O_4_S: 473.20, found: 474.10.

### tert-Butyl 4-(1-methyl-6-(2-(methylsulfonyl)phenyl)-1H-pyrazolo[3,4-d]pyrimidin-4-yl)piperazine-1-carboxylate (12)

4,4,5,5-tetramethyl-2-(2-(methylsulfonyl)phenyl)-1,3,2-dioxaborolane (288 mg, 1.02 mmol, 1.2 eq) was used to synthesize **12** as an orange solid (256 mg, .54 mmol, 64% yield). ^1^H NMR (500 MHz, DMSO-d6) δ 8.37 (s, 1H), 8.05 (dd, *J* = 8.0, 1.3 Hz, 1H), 7.81 (td, *J* = 7.5, 1.3 Hz, 1H), 7.75 – 7.68 (m, 2H), 3.99 – 3.95 (m, 4H), 3.92 (s, 3H), 3.57 (br, s, 3H), 3.53 (s, 4H), 1.43 (s, 9H). APCI-MS (m/z): [M+H]^+^ calcd. for C_22_H_29_N_6_O_4_S: 473.20, found: 473.70.

### 1-(4-(1-Methyl-6-phenyl-1H-pyrazolo[3,4-d]pyrimidin-4-yl)piperazin-1-yl)prop-2-en-1-one (P4K0021)

Synthesized by following the same procedure described for **P4K0001.** Intermediate **9** (100 mg, 253 μmol, 1.0 eq). Boc-group was deprotected using excess TFA, Et_3_N (72.2 μL, 532 μmol, 2.1 eq) and acryloyl chloride (23 μL, 280 μmol, 1.1 eq) were used. **P4K0021** was isolated as a white solid (21 mg, 60 μmol, 24 %). ^1^H NMR (500 MHz, DMSO-d_6_) δ 8.48 – 8.46 (m, 2H), 8.30 (s, 1H), 7.52 – 7.49 (m, 3H), 6.84 (dd, *J* = 16.7, 10.4 Hz, 1H), 6.18 (dd, *J* = 16.7, 2.3 Hz, 1H), 5.76 (dd, *J* = 10.4, 2.3 Hz, 1H), 4.10 (br, d, 4H), 4.00 (s, 3H), 3.81 (br, d, 4H). ^13^C NMR (201 MHz, DMSO-d_6_) δ 164.5, 159.6, 156.5, 155.0, 137.9, 132.9, 130.4, 128.3, 128.1, 128.1, 127.7, 98.7, 44.3, 40.9, 33.5. HPLC retention time: 7.395 min. HPLC purity: 96.0%. HRMS (m/z): [M+H]^+^ calcd. for C_19_H_21_N_6_O: 349.1776, found: 349.1780.

### 1-(4-(1-methyl-6-(4-(methylsulfonyl)phenyl)-1H-pyrazolo[3,4-d]pyrimidin-4-yl)piperazin-1-yl)prop-2-en-1-one (P4K0049)

Synthesized by following the same procedure described for **P4K0001.** Intermediate **10** (100 mg, 212 μmol, 1.0 eq). Boc-group was deprotected using excess TFA, Et_3_N (61.9 μL, 444 μmol, 2.1 eq) and acryloyl chloride (18.9 μL, 233 μmol, 1.1 eq) were used. **P4K0049** was isolated as a white solid (29 mg, 68 μmol, 32 %). ^1^H NMR (500 MHz, DMSO-d_6_) δ 8.66 (d, *J* = 8.5 Hz, 2H), 8.34 (s, 1H), 8.05 (d, *J*= 8.5 Hz, 2H), 6.85 (dd, *J* = 16.7, 10.4 Hz, 1H), 6.19 (dd, *J* = 16.7, 2.3 Hz, 1H), 5.76 (dd, *J* = 10.4, 2.3 Hz, 1H), 4.17-4.05 (m, 4H), 4.01 (s, 3H), 3.86 – 3.76 (m, 4H), 3.28 (s, 3H). ^13^C NMR (126 MHz, DMSO-d_6_) δ 164.6, 158.1, 156.5, 154.7, 142.6, 142.0, 133.1, 128.8, 128.1, 127.8, 127.1, 99.1, 44.2, 43.6, 40.9, 33.7. HPLC retention time: 7.538 min. HPLC purity: 97.4% HRMS (m/z): [M+H]^+^ calcd. for C_20_H_23_N_6_O_3_S: 427.1552, found: 427.1550.

### 1-(4-(1-methyl-6-(3-(methylsulfonyl)phenyl)-1H-pyrazolo[3,4-d]pyrimidin-4-yl)piperazin-1-yl)prop-2-en-1-one (P4K0050)

Synthesized by following the same procedure described for **P4K0001.** Intermediate **11** (265 mg, 561 μmol, 1.0 eq). Boc-group was deprotected using excess TFA, Et_3_N (195 μL, 1.40 mmol, 2.5 eq) and acryloyl chloride (50 μL, 617 μmol, 1.1 eq) were used. **P4K0050** was isolated as white solid (114 mg, 257 μmol, 48 %). ^1^H NMR (500 MHz, DMSO-d_6_) δ 8.91 (t, *J* = 1.8 Hz, 1H), 8.77 (dt, *J* = 7.8, 1.4 Hz, 1H), 8.32 (s, 1H), 8.08 (ddd, *J* = 7.8, 2.0, 1.1 Hz, 1H), 7.81 (t, *J* = 7.8 Hz, 1H), 6.86 (dd, *J* = 16.7, 10.4 Hz, 1H), 6.20 (dd, *J* = 16.7, 2.3 Hz, 1H), 5.77 (dd, *J* = 10.4, 2.3 Hz, 1H), 4.10 (br, d, 4H), 4.01 (s, 3H), 3.82 (br, dt, 4H), 3.37 (s, 3H). ^13^C NMR (201 MHz, DMSO-d_6_) δ 164.6, 158.0, 156.5, 154.7, 141.2, 139.1, 133.0, 132.9, 129.7, 128.7, 128.1, 127.8, 125.9, 99.0, 44.2, 43.6, 40.8, 33.7. HPLC retention time: 6.597 min. HPLC purity: 96.9%. HRMS (m/z): [M+H]^+^ calcd. for C_20_H_23_N_6_O_3_S: 427.1552, found: 427.1552.

### 1-(4-(1-methyl-6-(2-(methylsulfonyl)phenyl)-1H-pyrazolo[3,4-d]pyrimidin-4-yl)piperazin-1-yl)prop-2-en-1-one (P4K0051)

Synthesized by following the same procedure described for **P4K0001.** Intermediate **12** (170 mg, 360 μmol, 1.0 eq). Boc-group was deprotected using excess TFA, Et_3_N (125 μL, 900 μmol, 2.5 eq) and acryloyl chloride (32 μL, 396 μmol, 1.1 eq) were used. **P4K0051** was isolated as an off white solid (22 mg, 52 μmol, 14 %). ^1^H NMR (500 MHz, DMSO-d_6_) δ 8.37 (s, 1H), 8.05 (dd, *J* = 7.7, 1.4 Hz, 1H), 7.82 (td, *J* = 7.5, 1.4 Hz, 1H), 7.74 (dd, *J* = 7.7, 1.4 Hz, 1H), 7.71 (dd, *J* = 7.5, 1.4 Hz, 1H), 6.81 (dd, *J* = 16.7, 10.4 Hz, 1H), 6.17 (dd, *J* = 16.7, 2.3 Hz, 1H), 5.74 (dd, *J* = 10.4, 2.3 Hz, 1H), 4.05 −4.01(m, 4H), 3.93 (s, 3H), 3.77 (br, d, 4H), 3.58 (s, 3H). ^13^C NMR (126 MHz, DMSO-d_6_) δ 165.0, 162.2, 156.7, 154.4, 140.9, 139.2, 134.0, 133.5, 132.0, 129.9, 129.8, 128.6, 128.2, 99.1, 46.1, 44.6, 40.5, 34.3. HPLC retention time: 6.137 min. HPLC purity: 96.3%. HRMS (m/z): [M+H]^+^ calcd. for C_20_H_23_N_6_O_3_S: 427.1552, found: 427.1551.

### 1-(4-(2,7-dimethyl-7H-pyrrolo[2,3-d]pyrimidin-4-yl)piperazin-1-yl)prop-2-en-1-one (P4K0010)

A microwave vial was charged with 4-chloro-2-methyl-7H-pyrrolo[2,3-d]pyrimidine **13** (200 mg, 1.19 mmol, 1.0 eq), tert-butyl piperazine-1-carboxylate (667 mg, 3.58 mmol, 3 eq), in THF (4.5 mL) was heated in the microwave reactor at 90 °C for 1 h. The reaction mixture was diluted with DCM (10 mL) and water (10 mL). The organic layer was separated, washed with brine, dried over sodium sulfate and concentrated in vacuo. Then 20 mL MeOH was added and the solution was filtered. The solid was collected and dried resulting in the isolated product **14** as a white solid (364 mg, 1.15 mmol, 96% yield). ^1^H NMR (500 MHz, DMSO-d_6_) δ 11.49 (s, 1H), 7.10 (dd, *J* = 3.6, 2.4 Hz, 1H), 6.56 (dd, *J* = 3.6, 1.9 Hz, 1H), 3.86 – 3.81 (m, 4H), 3.46 (t, *J* = 5.4 Hz, 4H), 2.38 (s, 3H), 1.43 (s, 9H). APCI-MS (m/z): [M+H]^+^ calcd. for C_16_H_23_N_5_O_2_: 318.19, found: 317.90.

To a solution of **14** (350 mg, 1.1 mmol, 1.0 equiv) in DMF (4 mL) were sequentially added Cs_2_CO_3_ (431 mg, 1.21 mmol, 1.2 eq) and methyl iodide (207 μL, 3.31 mmol, 3.0 eq). The reaction mixture was heated at 60 °C for 12 hours. The reaction mixture was diluted with cold water (30 mL) and extracted with ethyl acetate (20 mL x 2). The combined organic layer was washed with cold water (20 mL x 2) and brine. The organic layer was separated, dried over sodium sulfate and concentrated under reduced pressure. The crude residue was purified by silica gel column chromatography using 0 – 100% EtOAc in hexane as an eluent to get **15** as an orange solid (241 mg, 727 μmol, 66% yield). ^1^H NMR (500 MHz, DMSO-d_6_) δ 7.15 (d, *J* = 3.6 Hz, 1H), 6.59 (d, *J* = 3.6 Hz, 1H), 3.87 – 3.81 (m, 4H), 3.67 (s, 3H), 3.48-3.42 (m, 4H), 2.42 (s, 3H), 1.43 (s, 9H). APCI-MS (m/z): [M+H]^+^ calcd. for C_17_H_25_N_5_O_2_: 332.20, found: 332.40.

The next step proceeded by following the same procedure described for **P4K0001** using Intermediate **15** (100 mg, 290 μmol, 1.0 eq), Boc-group was deprotected using excess TFA, Et_3_N (101 μL, 724 μmol, 2.5 eq) and acryloyl chloride (26 μL, 319 μmol, 1.1 eq). **P4K0010** was isolated as yellow solid (70 mg, 250 μmol, 85%). ^1^H NMR (500 MHz, CDCl_3_) δ 7.02 (d, *J* = 3.6 Hz, 1H), 6.61 – 6.55 (m, 2H), 6.40 (dd, *J* = 16.8, 1.7 Hz, 1H), 5.82 (dd, *J* = 10.5, 1.7 Hz, 1H), 4.22 (br, s, 2H), 4.12 (br, s, 2H), 3.98-3.91 (m, 5H), 3.88 (br, d, 2H), 2.79 (s, 3H). ^13^C NMR (126 MHz, CDCl_3_) δ 165.7, 162.0 (low intensity broad peak), 155.7, 154.5, 129.5, 126.9, 126.6, 102.6, 101.0, 46.8, 46.2, 44.8, 40.8, 33.1, 21.8. HPLC retention time: 5.016 min. HPLC purity: 98.4%. HRMS (m/z): [M+H]^+^ calcd. for C_15_H_20_N_5_O: 286.1667, found: 286.1663.

## Supporting information

Supplementary Data 2 - P4K0050 variants

Supplementary Data 1 - P4K0001 variants

## Acknowledgements

The authors acknowledge Graham Cooks and the use of the HT-DESI-MS facility at the Bindley Biosciences Center, a core facility of the NIH-funded Indiana CTSI. HRMS was recorded using Orbitrap Classic MS at the Research Instrumentation Center (RIC) in the Department of Chemistry at Purdue University.

## AUTHOR CONTRIBUTIONS

The authors contributed to the studies in this manuscript as described: conceptualization (D.P.F. and C.L.N.); data curation (S.A.O., I.T.F., N.M.M., Y.F., S.P, I.P., R.D.I., M.R.R.); formal analysis (S.A.O., I.T.F., N.M.M., Y.F., S.P, I.P., R.D.I., M.R.R., V.P.T.); funding acquisition (I.T.F, R.D.I., S.A.O., D.P.F., C.L.N., V.P.T., N.M.M., Y.F.); investigation (S.A.O., I.T.F., N.M.M., Y.F., S.P, Z.L., A.M.M., Y. Y., N.C.B., I.P., R.D.I., M.R.R., A.K.M., P.R.T, A.S., V.P.T.); methodology (S.A.O, I.T.F, N.M.M., Y.F., C.L.N., D.P.F., V.P.T.); project administration (C.L.N and D.P.F.); resources (S.A.O, I.T.F., N.M.M., Y.F., S.P. R.D.I., M.R.R., A.K.M., P.R.T, A.S.); software (S.P., M.R.R., I.P., C.L.N., D.P.F.); supervision (N.M.M., R.G.C., Z.B., C.L.N., D.P.F.); validation (S.A.O., I.T.F., N.M.M., N.C.B., S.A., C.L.N., D.P.F.); visualization (S.A.O., I.T.F., N.M.M., S.P., C.L.N., D.P.F.); Writing – original draft (S.A.O., I.T.F., C.L.N., D.P.F.); Writing – review and editing (all).

## ADDITIONAL INFORMATION

Supplementary Information and additional data supporting the findings in this manuscript are provided in the supplementary information file. This includes a resistance selection and WGS and Sanger sequence analysis, SNV calls, cellular thermal shift data, naturally occurring *Pf*PI4K variants, bottom-up proteomics data, RSKA and TSKA supporting data, HT-DESI-MS optimization data, and synthetic schemes. Compound characterization NMR spectra, mass spectra and HPLC traces are all provided in the supplementary information file.

Additional supplementary files are provided for all identified mutations from each resistant isolate for both P4K0001 (Supplementary Data 1 – P4K0001 variants.xlsx) and P4K0050 (Supplementary Data 1 – P4K0050 variants.xlsx).

## DATA AVAILABILITY

Proteomic data for the CETSA assay is available on ProteomeXchange with identifier PXD082030.

Bottom-up proteomics data for covalent adduct confirmation deposited in MassIVE repository under id MSV000104111.

