## Supplementary Data for "Covalent modification of a conserved cysteine for inhibition of *Plasmodium* PI4K enhances antimalarial profile"

[*] Corresponding authors: Daniel P. Flaherty, email: dflaher@purdue.edu; Caroline L. Ng, email: caroline.ng@unmc.edu

### Table of Contents



**Figure S1. Resistance selection recrudescence and WGS analysis for P4K0001**........Page S3
**Table S1. Resistance selection results for P4K0001**........Page S4
**Table S2. WGS and Sanger variant analysis in initial P4K0001 selection** ........Page S4
**Table S3. *Pf*PI4K mutations in parasites selected with P4K0001**........Page S5
**Figure S2. Cellular thermal shift assay with *Pf*PI4K inhibitors**........Page S5
**Table S4. Mutations in *Pf*PI4K found naturally in parasites**........Page S6
**Figure S3. Common *Pf*PI4K haplotypes in global *P. falciparum* isolates**........Page S7
**Figure S4. Peptide fragment modifications with P4K0001**........Page S8
**Figure S5. P4K scaffold binding poses and covalent inhibition supporting data**........Page S9
**Figure S6. Peptide fragment modifications with P4K0050**........Page S10
**Table S5. Resistance selection results for P4K0050**........Page S11
**Table S6. *Pf*PI4K mutations in parasites selected with P4K0050**........Page S11
**Figure S7. WGS and Sanger analysis for P4K0050**........Page S12
**Figure S8. RSKA and TSKA assay supporting data**........Page S13
**Table S7. Sanger sequencing primers used in this study**........Page S14
**Figure S9. Representative mass spectra for the monitoring of PI4K activity via HT-DESI-MS**........Page S14
**Figure S10. Calibration of substrate and product ion ratios with internal standard by DESI-MS**........Page S15
**Scheme S1. Synthetic route for all analogs**........ Page S16
**Final analog characterization data**........Pages S17 – S34

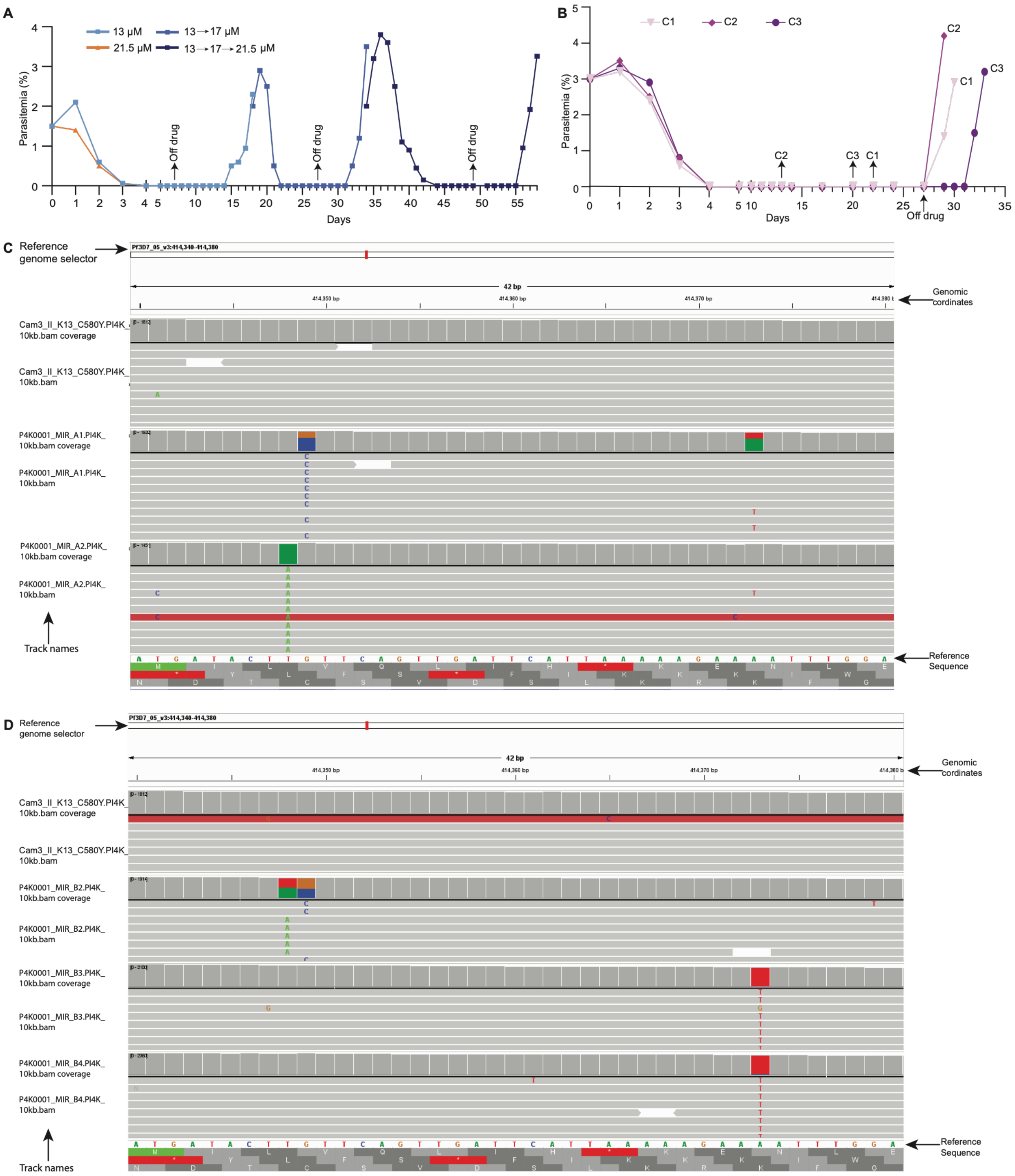


**Figure S1**. **P4K0001 resistance selections.** (**A**) $3 \times 10^7$ Cam3.II $K13^{C580Y}$ parasites were selected with 13µM P4K0001 (light blue) or 21.5 µM P4K0001 (orange). Drug was removed at indicated times. No parasites were recovered after treatment with 21.5 µM P4K0001. Parasites that recrudesced following 13µM P4K0001 treatment were further subjected to step-wise pulse selection with 17µM (shown in medium blue) and 21.5µM (shown in dark blue). (**B**) Single-step selection with 13µM P4K0001 against starting inoculum of $5 \times 10^8$ Cam3.II $K13^{C580Y}$ parasites. Parasites were initially observed under the microscope (indicated by upward arrows followed by flask name) but grew only after the drug was removed on day 27. (**C, D**) Whole-genome sequence analysis visualized using Integrative Genomics Viewer (IGV). Colors indicate nucleotide identity (red = thymine (T), orange = guanine (G), green = adenine (A), blue = cytosine (C)). At each position, the relative proportion of each color reflects the relative frequency of that nucleotide. (**C**) Tracks showing reads of the parent compared to flasks A1 and A2. In *Pf*PI4K, A1 has nucleotide changes at G4082C leading to codon change from TGT to TCT, resulting in Cys1361Ser, and A4106T leading to codon change from AAA to ATA, resulting in Lys1369Ile. (**D**) Tracks showing reads of the parent compared to flasks B2, B3, and B4. B2 shows nucleotide mutations at T4081A (codon TGT to AGT) or G4082C (codon TGT to TCT), both resulting in Cys1361Ser. Flasks B3 and B4 both show a nucleotide change of A4106T (codon AAA to ATA), resulting in Lys1369Ile.

**Table S1.** Resistance selection results in P4K0001-pressured *P. falciparum* Cam3.II $K13^{C580Y}$ strain parasites.

| Experiment | Selection pressure | Initial inoculum | Number of positive flasks (Days to recrudescence) | Flask name |
| --- | --- | --- | --- | --- |
| Single Step | 13.0 µM (~3 × $EC_{90}$) | $5.0 \times 10^8$ | 3 of 3 (13, 20, 22) | C1, C2, C3 |
| MIR (rep 1) | 17.5 µM (~3.5 × $EC_{90}$) | $3.0 \times 10^9$ | 2 of 3 (24, 28) | B2, B3 |
| | | $3.0 \times 10^8$ | 1 of 3 (21) | B4 |
| | | $3.0 \times 10^7$ | 0 of 3 | - |
| | | $3.0 \times 10^6$ | 0 of 3 | - |
| MIR (rep 2) | 17.5 µM (~3.5 × $EC_{90}$) | $2.4 \times 10^9$ | 2 of 3 (21, 24) | A1, A2 |
| | | $2.4 \times 10^8$ | 1 of 3 (21) | A5 |
| | | $2.4 \times 10^7$ | 0 of 3 | - |
| | | $2.4 \times 10^6$ | 0 of 3 | - |

**Table S2.** Non-synonymous SNVs in parasites selected with P4K0001.

| Gene ID | Gene Name | Flask | | | | | | | |
| --- | --- | --- | --- | --- | --- | --- | --- | --- | --- |
| | | **A1** | **A2** | **B2** | **B3** | **B4** | **C1** | **C2** | **C3** |
| PF3D7_0509800 | PI4KB (PfPI4K) | K1369I (30%)<br>C1361S (70%) | C1361S (100%) | C1361S (53%) | K1369I (100%) | K1369I (100%) | C1361F (97%) | C1361S (100%) | K1369I (93%) |
| PF3D7_0201800 | KAHsp40 | | | R149K (95%) | R149K (94%) | R149K (94%) | | | |
| PF3D7_1104500 | WD repeat protein | | | | | G100* (96%) | | G100* (100%) | |
| PF3D7_0202200 | PTP1 | | | | | | Q290E (100%) | | |
| PF3D7_0315200 | CTRP | | | | | | | | A1442T (97%) |
| PF3D7_1103800 | NOT1 | | | | | | W2142C (89%) | | |
| PF3D7_1221900 | conserved protein, unknown function | | | | T364S (100%) | | | | |
| PF3D7_1224300 | PABP1 | | V602G (91%)<br>V607A (100%)<br>H608Q (100%) | | | | | | |
| PF3D7_1410300 | WD repeat protein | | | | | | G2038D (100%) | | |

Non-synonymous single nucleotide variants (SNVs) from whole genome sequencing (WGS) analysis, with hypervariable multigene families excluded. Phred-scaled variant quality (QUAL) ≥ 100. Coverage (cov) ≥ 20×.

**Table S3.** PfPI4K mutations in parasites selected with P4K0001

| Parasite | *Pf*PI4K mutation | Population | $EC_{50}$ (µM) | $EC_{50}$ fold-shift | $EC_{90}$ (µM) | *p*-value ($EC_{50}$) |
| --- | --- | --- | --- | --- | --- | --- |
| Parent | WT | Clonal | 3.1 ± 0.75 | 1 | 4.7 ± 0.37 | N/A |
| A1 | C1361S, K1369I | Mixed | 18.8 ± 4.1 | 6 | 40.3 ± 6.4 | 0.0229 |
| A2 | C1361S | Clonal | 19.4 ± 4.2 | 6 | 25.4 ± 2.2 | 0.0514 |
| B2 | C1361S | Clonal | 48.8 ± 12.6 | 16 | 93.7 ± 15.6 | 0.0126 |
| B3 | K1369I | Clonal | 24.2 ± 0.8 | 8 | 44.3 ± 0.22 | 0.0001 |
| B4 | K1369I | Clonal | 25.4 ± 2.5 | 8 | 45.1 ± 1.8 | 0.0001 |
| C1 | C1361S | Clonal | 92.1 ± 4.1 | 30 | 120 ± 10 | 0.0001 |
| C2 | C1361S | Clonal | 106 ± 4 | 34 | 125 ± 14 | 0.0001 |
| C3 | K1369I | Clonal | 17.9 ± 0.7 | 6 | 34.6 ± 0.5 | 0.0011 |

Mutations were detected by whole-genome sequencing and confirmed by Sanger sequencing of the *Pf*PI4K gene. $EC_{50}$ values were determined by 72-hour drug assays and are presented as mean ± SEM and analyzed using Student's t-test. At least 3 biological replicates for each parasite were tested.

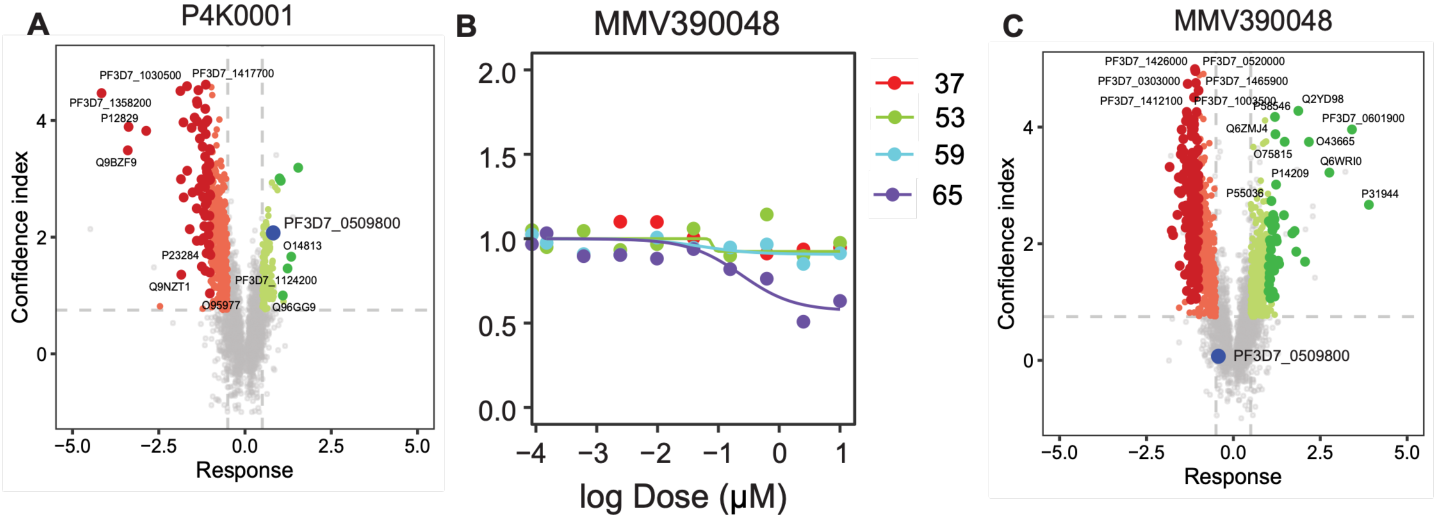


**Figure S2. Cellular thermal shift assay with *Pf*PI4K inhibitors.** (**A**) Volcano plot shows that *Pf*PI4K (PF3D7_0509800) was one of the most stabilized proteins after 1 hour of treatment of parasite cultures with P4K0001. (**B**) Isothermal dose-response curves after 1h treatment with MMV390048 show *Pf*PI4K destabilization at 65°C. (**C**) Volcano plot shows proteome-wide stability changes after the treatment of parasites with MMV390048. The destabilization of *Pf*PI4K was not significant

**Table S4.** Mutations in *Pf*PI4K found naturally in parasite isolates.

| ***Pf*PI4K position** | **Parasite strain** | **Country of Origin** | **Region** | **Year** | **Non-synonymous mutations** | **% population with amino acid mutation** |
| --- | --- | --- | --- | --- | --- | --- |
| Cys 1361 | PF0484-C | Ghana | Upper East | 2011 | Cys1361Tyr | 0.009 |
| | QV0100-C | Senegal | Dakar | 2014 | Cys1361Tyr | 0.009 |
| | SPT35148 | Senegal | Sedhiou | 2015 | Cys1361Tyr | 0.009 |
| | RCN18700 | Vietnam | Dak Lak | 2019 | Cys1361Phe | 0.003 |
| Lys 1369 | None | NA | NA | NA | NA | NA |
| Gly 1309 | QP0039-C | Cameroon | South West | 2013 | Gly1309Ser | 0.012 |
| | SPT19409 | Mali | Koulikoro | 2017 | Gly1309Ser | 0.012 |
| | SPT67752 | Ghana | Ashanti | 2018 | Gly1309Ser | 0.012 |
| | SPT91930 | Nigeria | Oyo | 2017 | Gly1309Ser | 0.012 |
| Asp 1312 | SPT51552 | Mozambique | Maputo | 2016 | Asp1312Asn | 0.003 |

Prevalence of *Pf*PI4K variants in the natural *P. falciparum* population at amino acid residues associated with *in vitro* P4K0001 and P4K0050 resistance. The MalariaGEN Pf8 dataset, available from https://malariagen.net/data_package/open-dataset-plasmodium-falciparum-v80/, which contains genome variation data on 33,325 samples of *P. falciparum* from sites across the world, was examined and filtered for variants at *Pf*PI4K residues of interest.

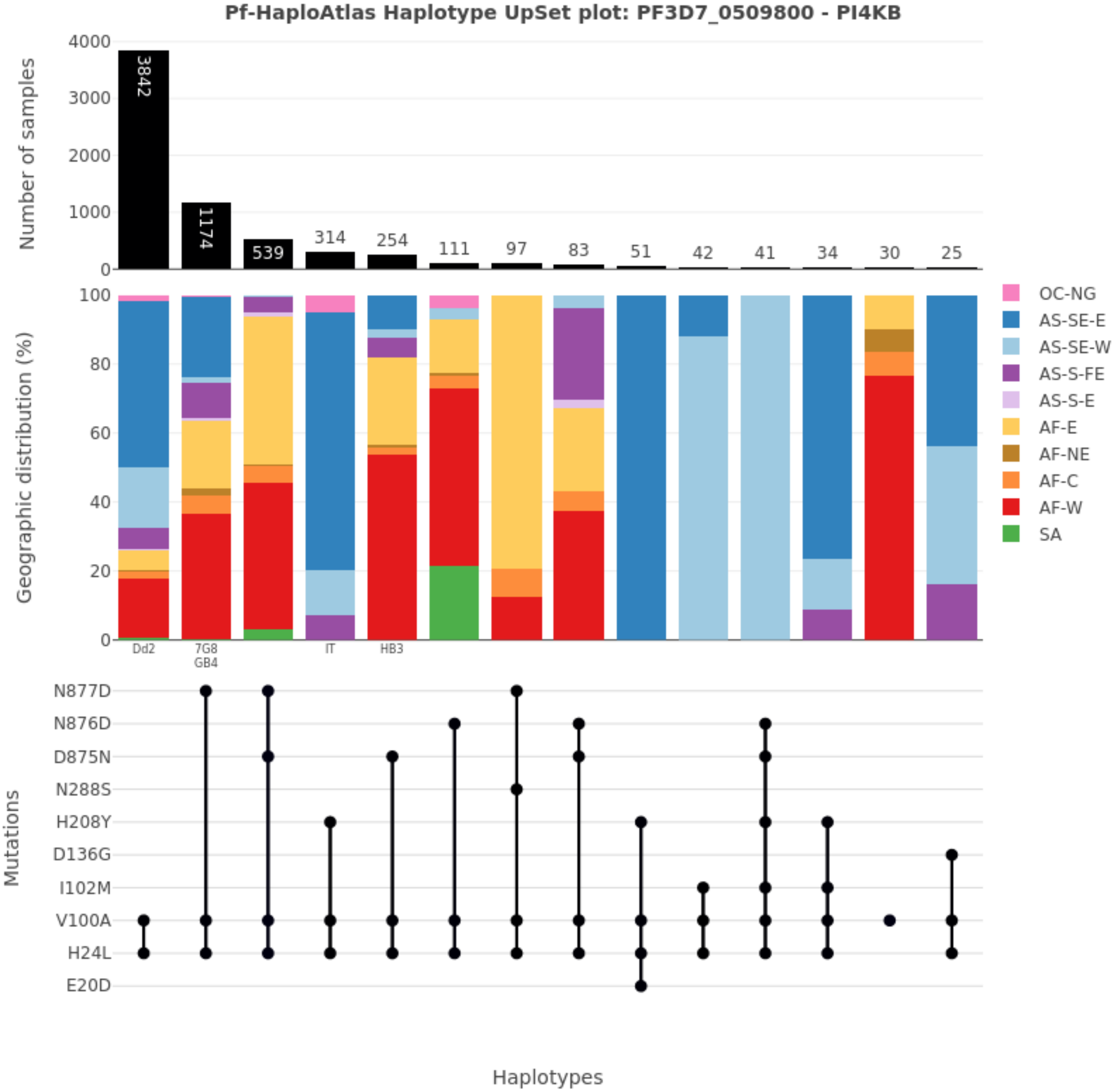


**Figure S3**. **Common *Pf*PI4K haplotypes in global *P. falciparum* isolates**. HaploAtlas Upset plot of *Pf*PI4K amino acid haplotypes in the MalariaGEN Pf8 dataset. Top panel shows number of samples per haplotype. Middle panel shows geographic distribution of the samples, with regions coded as defined by MalariaGEN. OC-NG: Oceania, New Guinea; AS-SE-E: Eastern region of Southeast Asia; AS-SE-W: Western region of Southeast Asia; AS-S-FE: Far-eastern region of South Asia; AS-S-E: Eastern region of South Asia; AF-E: East Africa; AF-NE: Northeast Africa; AF-C: Central Africa; AF-W: West Africa; SA: South America. Bottom panel shows amino acid changes relative to the 3D7 reference protein that defines each haplotype, with connected dots indicating co-occurring mutations. Only haplotypes represented by at least 25 samples are shown (n=6,637 samples).

**A**

1 ... 91
MDHKTDGKEDHKREGKTEGETGQTGKEDAGDTTEGADQREKWTAAPEESTSYRSLYKHNYKAHVYADDFVCLRLKGRGGEGHDDGSSEPQQ

92 ... 183
CVEPFEGDLPVGGCPHDDTPVGELSTKRDNNEEVAATGRDNLCGVAVDRIDEANPPREDAQYVQVGSRMEDHQPDEAIYSQAGTQHSNHANE

184 ... 275
EKRENSDLQPHSDDNYTLQESYSSDCHLKEEMPHESNQPSEDLPSWEAHKMKEKDQPPEKQNKIKIIEMFKMKLESKEMNRSRHFGDDVRGG

276 ... 367
GPGGAHHDGYGDGRDDGRDDGRDDGHDDGHGDGHDHSGGASPGASNRCTQIRESISRIFSESPSSKPKIISELKHGEGHPNSGSNGSGSHHS

368 ... 462
SGTHHGSGSNGSGSHERERADGKANGAKNALKEGSLLRLFRCEYFDTHLHIRYLYDRREVGVHEYLVNSLYTQRKYEDILFYLPQLSQISLVRYE

463 ... 558
SSSLYRFLLCKASNSMHFALKLSWIYHSIVEDNSSKYKDLAHKMTQEIEMAVVNCKPFNGKGTSGNENKQSYLLNLAHPLLFKRKYLIKRIKDNER

559 ... 651
FERTKLSRNCLNRSCNLCLLKGGEESTQSGMEVAVQGETQRNSQSADLSSAPNAAPSAAPNAAAHAATHAAAHASPKKRRKREATSTAPPPKL

652 ... 749
PQCYIVNSGALSIARARVKLPSTYAKLGNPLSASKFFLPEFNCTFDMIGELQQFFMKQRRCDYFSLLNNFVNLTISVSNLLSTEPDVEIRNELLNRFI

750 ... 844
YSLNSWMLMRRCIVAACTNVFSMTGLCIPLECLSPPQSGQRTEPTPSSNGSNSNGSSNISGSSGSSGSGLQILHFNYDECKIFFSKKRAPYLLMF

845 ... 938
EVADLDEDISHIPDGLFYPSSVGGDEAAGEEEEEAGQTASETAGEAADGATRGVTDEPTSQPTPPPRRKGHRIERNFCSSKNYGLFNENSSSYD

939 ... 1030
YEPRGGVHDGKRKKKKKKKKRRSESGEDDEGGAHTGQSGSEVDRGKEERGKGAQGKKTTGADLDALKMEHMYVYNCIVNDLRKENLISFPSG

1031 ... 1123
EEDSLSIIRKCIGMRADEEDEEGGDTEGGDTNGGDPGDPSEPSNLGQGGPGWGAPPAEEGPREATKSFLVNARSASMPNYLSSSLERCNISSN

1124 ... 1216
DNDSNEVKTSVESISSGLADLPPGGLHGSEVDAQVDAQEDAQVEAPDGGWSPSPGKRPNDSGVTADQPLEGAAPSPHSSFLHAGEKTGDALDI

1217 ... 1314
DEYFKPANYTNEEFKKRYCRVIKRLLWGELFEEKKKKIRKTSAYGKLKTWDLKCVIVKGGDDLRQELLASQLIRQFKIIFENAGLPLWLRPYEILVTG

1315 ... 1412
ANSGIIEYVNDT**C**SVDSLKRKFGADSISTIFNVVFADYIFEAKKNFIESHAAYSLVSYLLQVKDRHNGNLLLDSDGHLIHIDYGFMLTNSPGNVNFET

1413 ... 1511
SPFKLTQEYLDIMDGEKSENYEYFRRLIVSGFLEARKHSEEIILFVELMMPALKIPCFANGTQFCIDSLKERFMTNLAVDVCIQRINALIESSINNFRS

1512 ... 1525
VQYDYFQRITNGIM

**B**

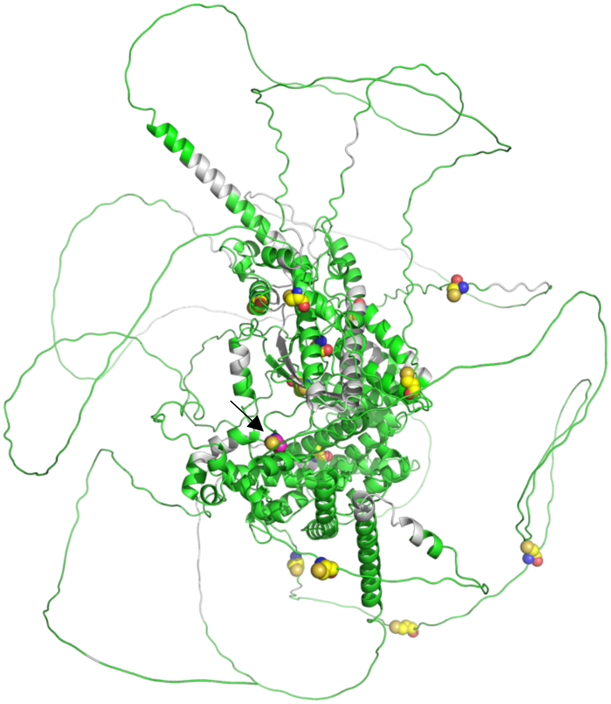

**Figure S4. Bottom-up proteomics peptide coverage and site modification for *Pv*PI4K treated with P4K0001.** (**A**) *Pv*PI4K peptide detection coverage after incubation with P4K0001 and trypsin digestion. Green highlight = peptide identified by MS/MS. Sites modified by P4K0001 marked with triangle and highlighted yellow. Black line above sequence indicated disordered region based on AlphaFold model. (**B**) *Pv*PI4K peptide detection coverage marked on AlphaFold model for full length protein. Sites of P4K0001 cysteine modification shown as spheres. Cys1327 shown as magenta sphere and marked by arrow.

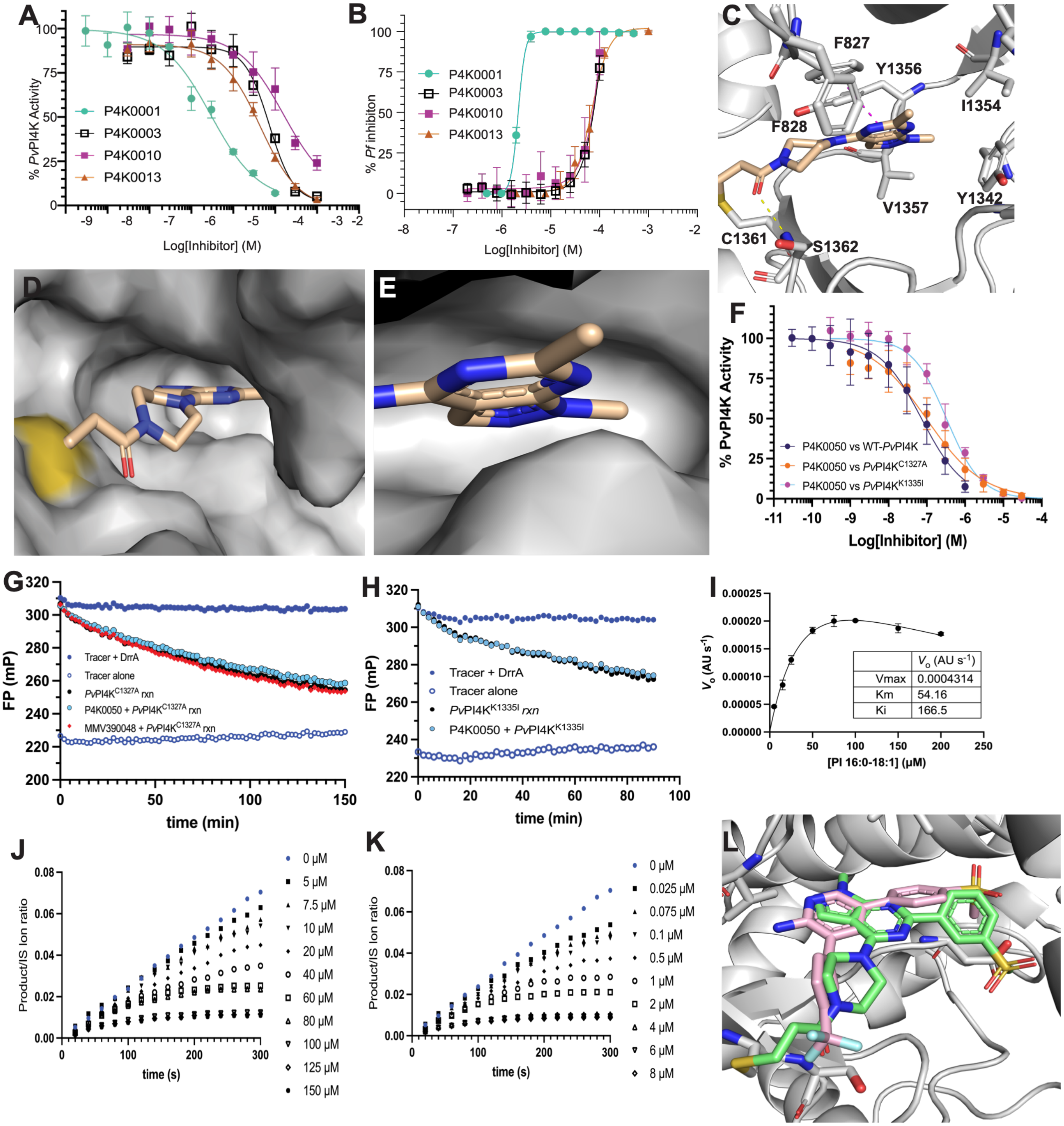



**Figure S5. P4K scaffold binding poses and covalent inhibition supporting data.** (**A**) *Pv*PI4K dose-response $IC_{50}$ curves for control analogs. (**B**) Anti-*Pf* dose-response $EC_{50}$ curves for control analogs. (**C - E**) Alternative view covalent docking poses for P4K0001 (gold sticks) bound to *Pf*PI4K homology model depicted in both cartoon and surface representations. (**F**) Dose-response curves for P4K0050 against WT- and mutant *Pv*PI4K enzymes. (**G, H**) Jump-dilution assay using DrrA fluorescence polarization for P4K0050 against (**G**) *Pv*PI4K C1327A and (**H**) *Pv*PI4K K1335I enzymes. (**I**) Michaelis-Menton kinetics for the *Pv*PI4K and the PI substrate. (**J, K**) Covalent inhibition kinetics progress curves were generated in dose-response against (J) P4K0001 and (**K**) P4K0050. (**L**) Covalent docked pose of P4K0050 (green sticks) overlaid with docked pose of MMV390048 (pink sticks) in *Pf*PI4K homology model.

1 MDHKTDGKEDHKREGKTEGETGQTGKEDAGDTTEGADQREKWTAAPEESTSYRSLYKHNYKAHVYADDFVCLRLKGRGGEGHDDGSSEPQQ 91

92 CVEPFEGDLPVGGCPHDDTPVGELSTKRDNNEEVAATGRDNLCGVAVDRIDEANPPREDAQYVQVGSRMEDHQPDEAIYSQAGTQHSNHANE 183

184 EKRENSDLQPHSDDNYTLQESYSSDCHLKEEMPHESNQPSEDLPSWEAHKMKEKDQPPEKQNKIKIIEMFKMKLESKEMNRSRHFGDDVRGG 275

276 GPGGAHHDGYGDGRDDGRDDGRDDGHDDGHGDGHDHSGGASPGASNRCTQIRESISRIFSESPSSKPKIISELKHGEGHPNSGSNGSGSHHS 367

368 SGTHHGSGSNGSGSHERERADGKANGAKNALKEGSLLRLFRCEYFDTHLHIRYLYDRREVGVHEYLVNSLYTQRKYEDILFYLPQLSQISLVRYE 462

463 SSSLYRFLLCKASNSMHFALKLSWIYHSIVEDNSSKYKDLAHKMTQEIEMAVVNCKPFNGKGTSGNENKQSYLLNLAHPLLFKRKYLIKRIKDNER 558

559 FERTKLSRNCLNRSCNLCLLKGGEESTQSGMEVAVQGETQRNSQSADLSSAPNAAPSAAPNAAAHAATHAAAHASPKKRRKREATSTAPPPKL 651

652 PQCYIVNSGALSIARARVKLPSTYAKLGNPLSASKFFLPEFNCTFDMIGELQQFFMKQRRCDYFSLLNNFVNLTISVSNLLSTEPDVEIRNELLNRFI 749

750 YSLNSWMLMRRCIVAACTNVFSMTGLCIPLECLSPPQSGQRTEPTPSSNGSNSNGSSNISGSSGSSGSGLQILHFNYDECKIFFSKKRAPYLLMF 844

845 EVADLDEDISHIPDGLFYPSSVGGDEAAGEEEEEAGQTASETAGEAADGATRGVTDEPTSQPTPPPRRKGHRIERNFCSSKNYGLFNENSSSYD 938

939 YEPRGGVHDGKRKKKKKKKKRRSESGEDDEGGAHTGQSGSEVDRGKEERGKGAQGKKTTGADLDALKMEHMYVYNCIVNDLRKENLISFPSG 1030

1031 EEDSLSIIRKCIGMRADEEDEEGGDTEGGDTNGGDPGDPSEPSNLGQGGPGWGAPPAEEGPREATKSFLVNARSASMPNYLSSSLERCNISSN 1123

1124 DNDSNEVKTSVESISSGLADLPPGGLHGSEVDAQVDAQEDAQVEAPDGGWSPSPGKRPNDSGVTADQPLEGAAPSPHSSFLHAGEKTGDALDI 1216

1217 DEYFKPANYTNEEFKKRYCRVIKRLLWGELFEEKKKKIRKTSAYGKLKTWDLKCVIVKGGDDLRQELLASQLIRQFKIIFENAGLPLWLRPYEILVTG 1314

1315 ANSGIIEYVNDT**C**SVDSLKRKFGADSISTIFNVVFADYIFEAKKNFIESHAAYSLVSYLLQVKDRHNGNLLLDSDGHLIHIDYGFMLTNSPGNVNFET 1412

1413 SPFKLTQEYLDIMDGEKSENYEYFRRLIVSGFLEARKHSEEIILFVELMMPALKIPCFANGTQFCIDSLKERFMTNLAVDVCIQRINALIESSINNFRS 1511

1512 VQYDYFQRITNGIM 1525

**Figure S6. Bottom-up proteomics peptide coverage and site modification for *Pv*PI4K treated with P4K0050.** *Pv*PI4K peptide detection coverage after incubation with P4K0001 and chymotrypsin digestion. Green highlight = peptide identified by MS/MS. Sites modified by P4K0001 marked with triangle and highlighted yellow. Black line above sequence indicated disordered region based on AlphaFold model.

**Table S5**. Resistant selection results in P4K0050-pressured P. falciparum Cam3.II $K13^{C580Y}$ strain parasites.

| Compound | Selection pressure | Initial inoculum | Number of positive flasks (days to recrudescence) | Flask name |
| --- | --- | --- | --- | --- |
| P4K0050 | 552 nM (5 × $EC_{50}$) | $2.4 \times 10^9$ | 3 of 3 (26, 26, 31) | D1, D2, D3 |
| | | $2.4 \times 10^8$ | 0 of 3 | - |
| | | $2.4 \times 10^7$ | 0 of 3 | - |
| | | $2.4 \times 10^6$ | 0 of 3 | - |

**Table S6.** PfPI4K mutations in parasites selected with P4K0050

| Parasite | *Pf*PI4K mutation | Population | $EC_{50}$ (µM) | $EC_{50}$ fold-shift | $EC_{90}$ (µM) | *p*-value ($EC_{50}$) |
| --- | --- | --- | --- | --- | --- | --- |
| Parent | WT | Clonal | 0.12 ± 0.03 | 1 | 0.29 ± 0.03 | N/A |
| D1 | C1361S, K1369I | Mixed | 2.7 ± 0.3 | 22.5 | 8.3 ± 0.4 | 0.0155 |
| D2 | C1361Y, D1312H, K1369E | Mixed | 0.30 ± 0.04 | 2.5 | 1.1 ± 0.1 | 0.0148 |
| D3 | C1361S, G1309V | Mixed | 2.4 ± 0.2 | 20 | 9.2 ± 0.7 | 0.0188 |

Mutations were detected by whole-genome sequencing and confirmed by Sanger sequencing of the *Pf*PI4K gene. $EC_{50}$ values were determined by 72-hour drug assays and are presented as mean ± SEM and analyzed using Student's *t*-test. At least 3 biological replicates for each parasite were tested.

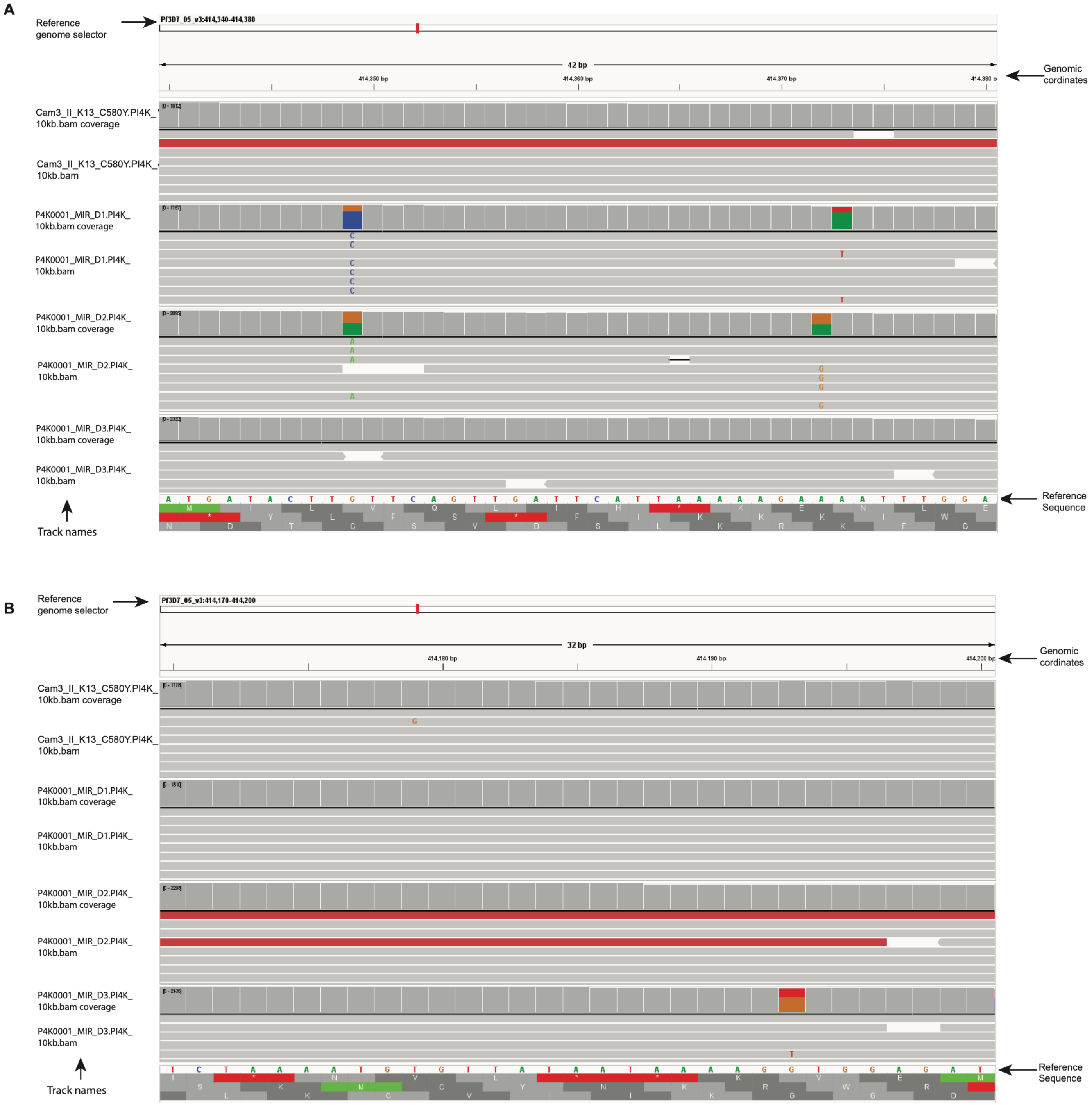



**Figure S7. Whole-genome sequence analysis of P4K0050-selected parasites.** WGS reads are visualized using the Integrative Genomics Viewer (IGV). Colors indicate nucleotide identity at each position (red = thymine (T), orange = guanine (G), green = adenine (A), blue = cytosine (C)). The relative proportion of each color reflects the relative frequency of that nucleotide, indicating the proportion of each mutant subpopulation within the flask. (**A**, **B**) Tracks showing parent compared to flasks D1, D2, and D3. (**A**) Parasites from flask D1 show a nucleotide change at G4082C (codon TGT to TCT), resulting in Cys1361Ser, and at A4106T (codon AAA to ATA), resulting in Lys1369Ile. Flask D2 parasites show a nucleotide change at G4082A (codon TGT to TAT), resulting in Cys1361Tyr, and at A4105G (codon AAA to GAA), resulting in Lys1369Glu. (**B**) Parasites from flask D3 show a nucleotide change at G3926T (codon GGT to GTT), resulting in Gly1309Val.

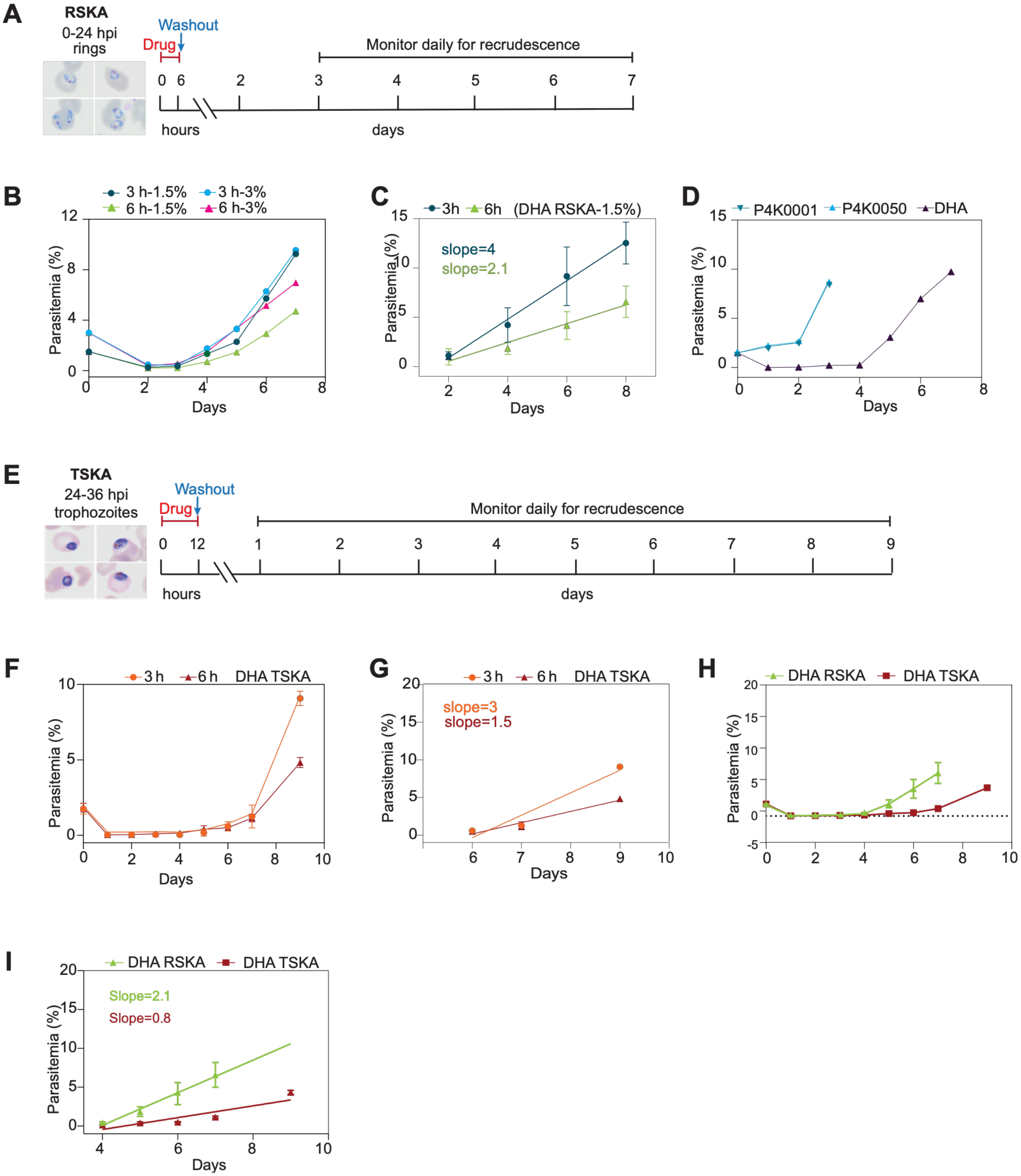


**Figure S8. RSKA and TSKA supporting data.** (**A**) Schematic representation of *in vitro* ring-stage recrudescence kinetic assay ($RSKA^{0\text{-}24h}$), and representative images showing Giemsa-stained $0\text{-}24_{hpi}$ ring stages visualized under light microscopy with 100× oil immersion. (**B**) $RSKA^{0\text{-}24h}$ using differential starting parasitemia as indicated. (**C**) Linear regression analysis of parasite growth after recrudescence shown in (B). (**D**) $RSKA^{0\text{-}24h}$ comparing P4K0001, P4K0050, and DHA. Note P4K0001 and P4K0050 curves overlapping. (**E**) Schematic representation of $TSKA^{24\text{-}26h}$, and representative images showing Giemsa-stained $24\text{-}36_{hpi}$ trophozoite stages. (**F**) $TSKA^{24\text{-}26h}$ with DHA comparing 3h vs 6h treatment. (**G**) Linear regression analysis from day 6 to day 9 after parasite recrudesced in (G). (**H**) Comparison of DHA 6h exposure between $RSKA^{0\text{-}24h}$ (green) and $TSKA^{24\text{-}26h}$ (brown). (**I**) Linear regression analysis comparing the data shown in (H). All data are presented as mean ± SEM, n ≥ 3.

**Table S7.** PCR and sequencing primers used in the study

| Primer | Lab code | Sequence | Purpose |
| --- | --- | --- | --- |
| 1 | p0365 | AATTCTAGATCTGTTTCAATGCC | 5’ Fwd primer to amplify *Pf*PI4K |
| 2 | p0366 | GAAAGTAGTCATACTGGACACTTCG | 3’ Rev primer to amplify *Pf*PI4K |
| 3 | p0419 | ATGGAGGATGATAAAGATAACAAC | 5’ Fwd primer to amplify PfPI4K |
| 4 | p0420 | TCACATAATTCCATTTGTTATTCTT | 3’ Rev primer to amplify PfPI4K |
| 5 | p0367 | GAATAAGAAAAGTTTCTCCTTATGG | Sequencing primer |
| 6 | p0429 | TGTGTTATAATAAAAGGTGGAGATG | Sequencing primer |

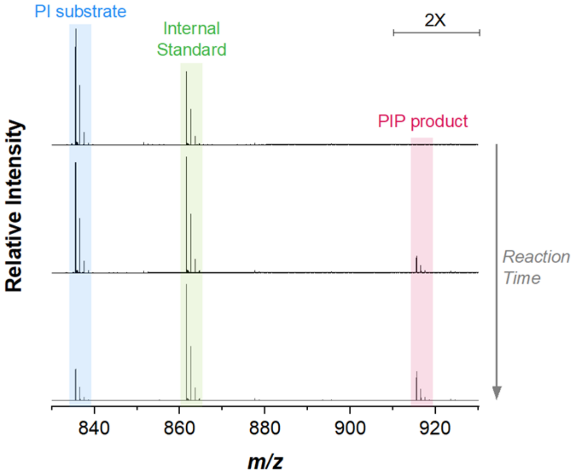


**Figure S9. Representative mass spectra for the monitoring of PI4K activity via HT-DESI-MS.** Three spectra corresponding to individual screened spots from quenched assays across the course of a reaction are shown. Note the substrate decrease and product increase, relative to the internal standard signal, as the reaction progresses. For the sake of visualization, the relative intensities in a region of the spectra were augmented 2X as indicated in the plot.

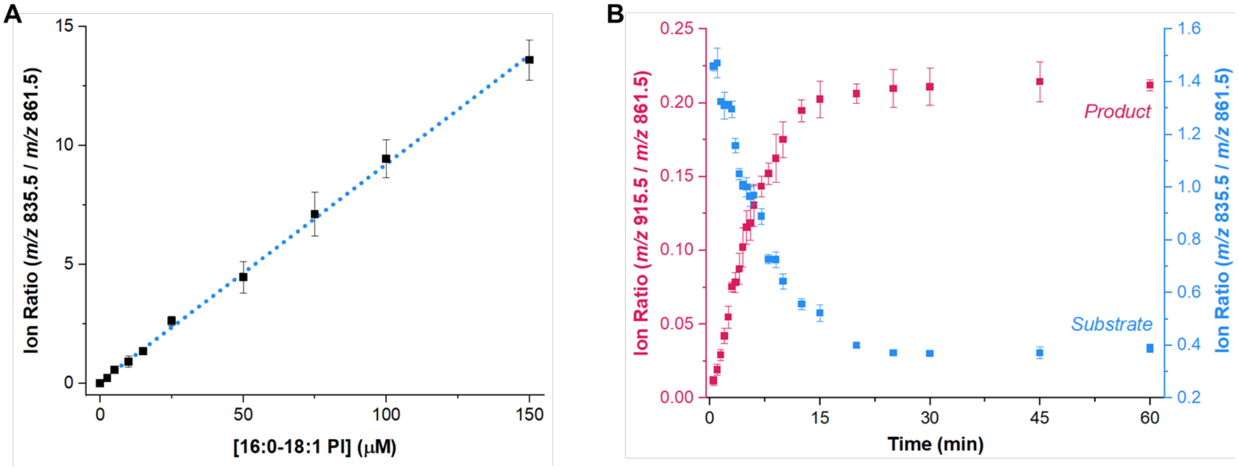


**Figure S10.** Calibration of substrate and product ion ratios with internal standard by DESI-MS. (**A**) Linear calibration curve ($R^2 = 0.999$) for the quantitation of 16:0-18:1 PI (*m/z* 835.5) using its ion ratio against 18:1 PI (*m/z* 861.5) which is spiked as internal standard during the assay quench. (**B**) Reaction progress curves obtained for the PI substrate (*m/z* 835.5, *blue*) and the PIP product (*m/z* 915.5, *pink*) via their ion ratios to the internal standard (*m/z* 861.5). The curves obtained for each species are linearly proportional to each other (Pearson’s r = -0.988). Note that complete substrate depletion (i.e., reaction completion) was not observed in any of the experiments carried out, potentially due to enzyme degradation over long assay times. All data points reflect the average of 3 independent replicates with at least 4 technical replicate measurements each. In all cases error bars represent standard deviations.

### Scheme S1[a]

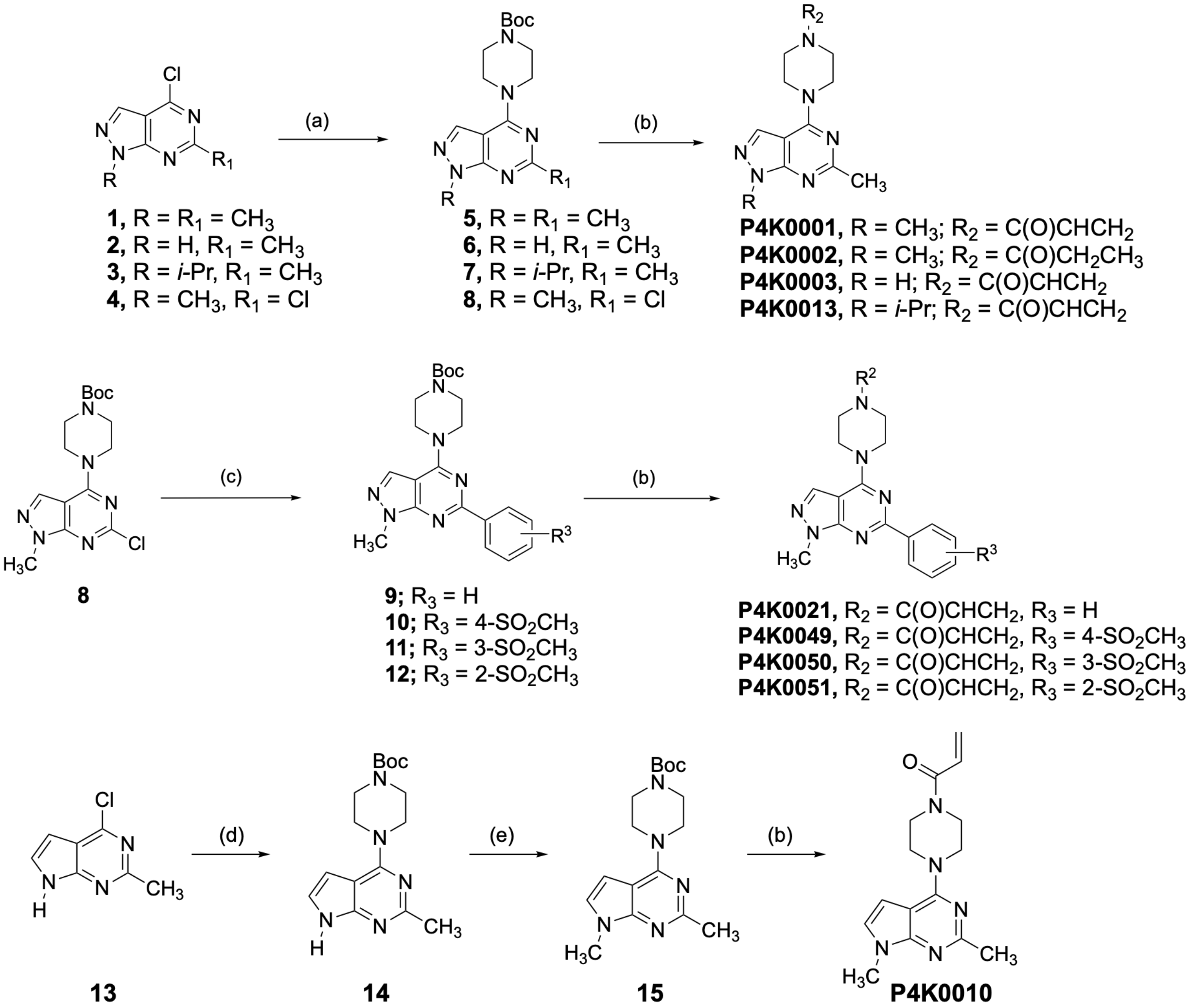


[a] **Reagents and conditions:** (a) Boc-piperazine (1.1 equiv), NaI (0.1 equiv), $Et_3N$ (1.5 equiv), $CH_3CN$, 80 °C, 2 hrs. **(b)** (i) TFA (excess), DCM, 0 °C - RT, 1 hr., (ii) $Et_3N$ (2.5 equiv), acryloyl or propionyl chloride (1.5 equiv), THF, 0 °C - RT, 2 hrs. **(c)** Aryl boronic acid or pinacol ester (1.2 equiv), $Pd(PPh_3)_2Cl_2$ (10 mol%), 2M $Na_2CO_3$ (2.0 equiv), 1,4-Dioxane, 100 °C, 1 hr, microwave. **(d)** Boc-Piperazine (3.0 equiv), THF, 90 °C , 1 hr, microwave. **(e)** Methyl iodide (3.0 equiv), $Cs_2CO_3$ (1.2 equiv), DMF, 60 °C, 12 hrs.

### Characterization Data for P4K0001 – $^{1}H$ and $^{13}C$ NMR

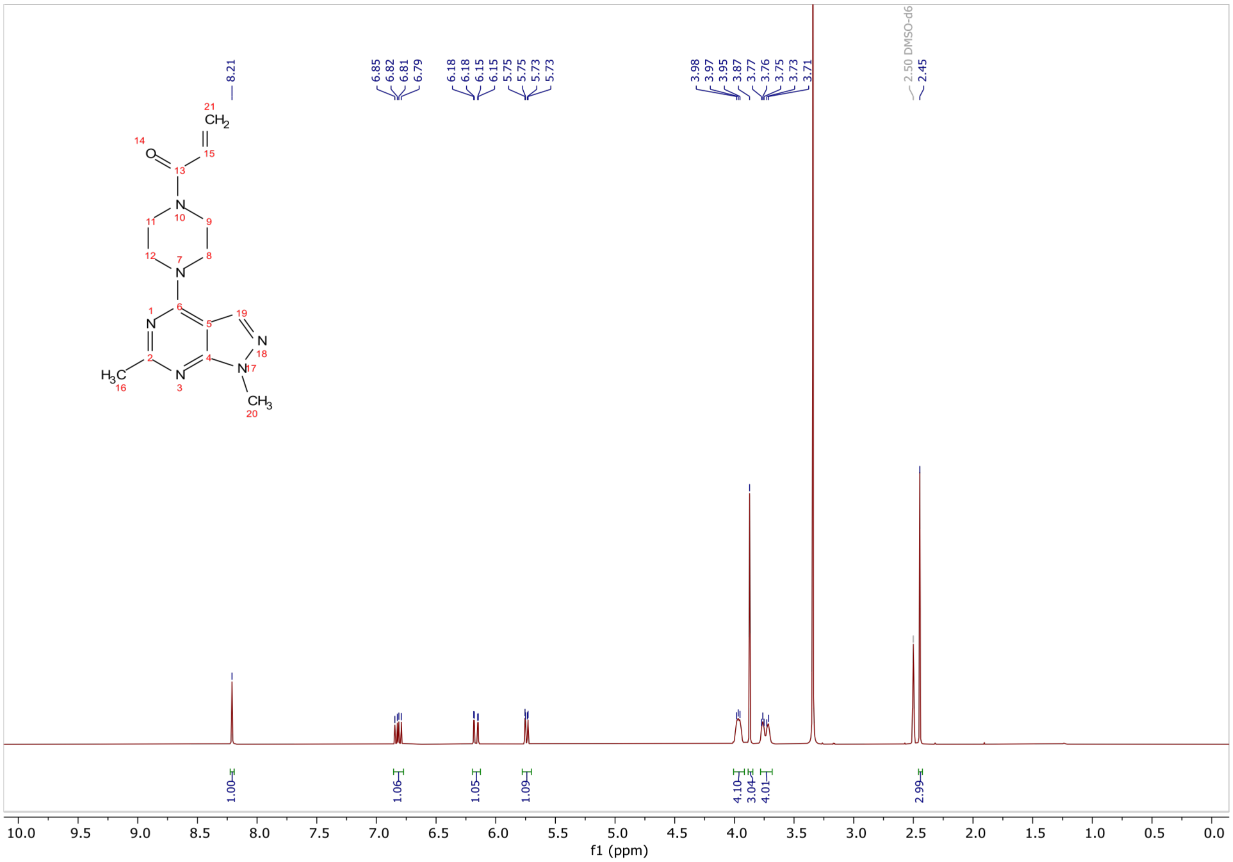


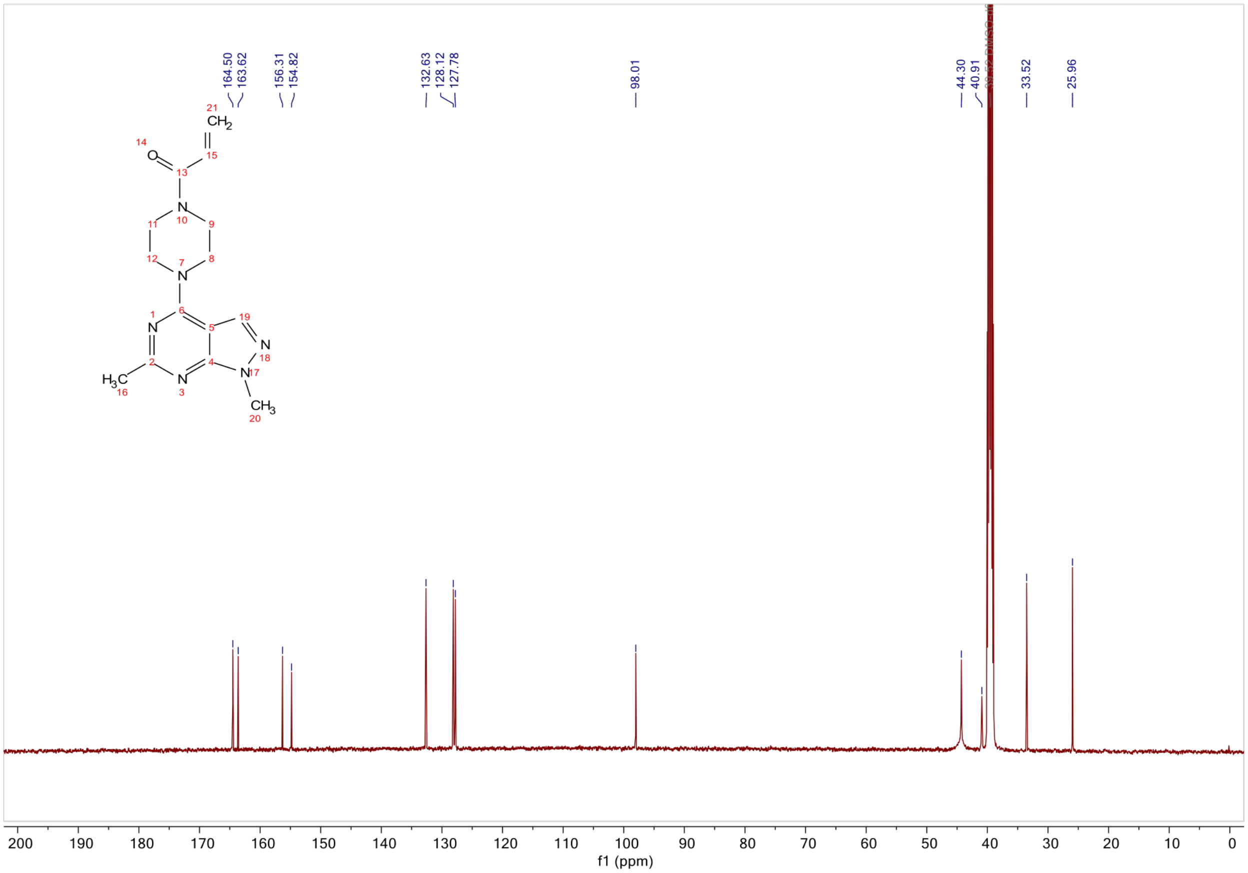

### Characterization Data for P4K0001 – HRMS and HPLC

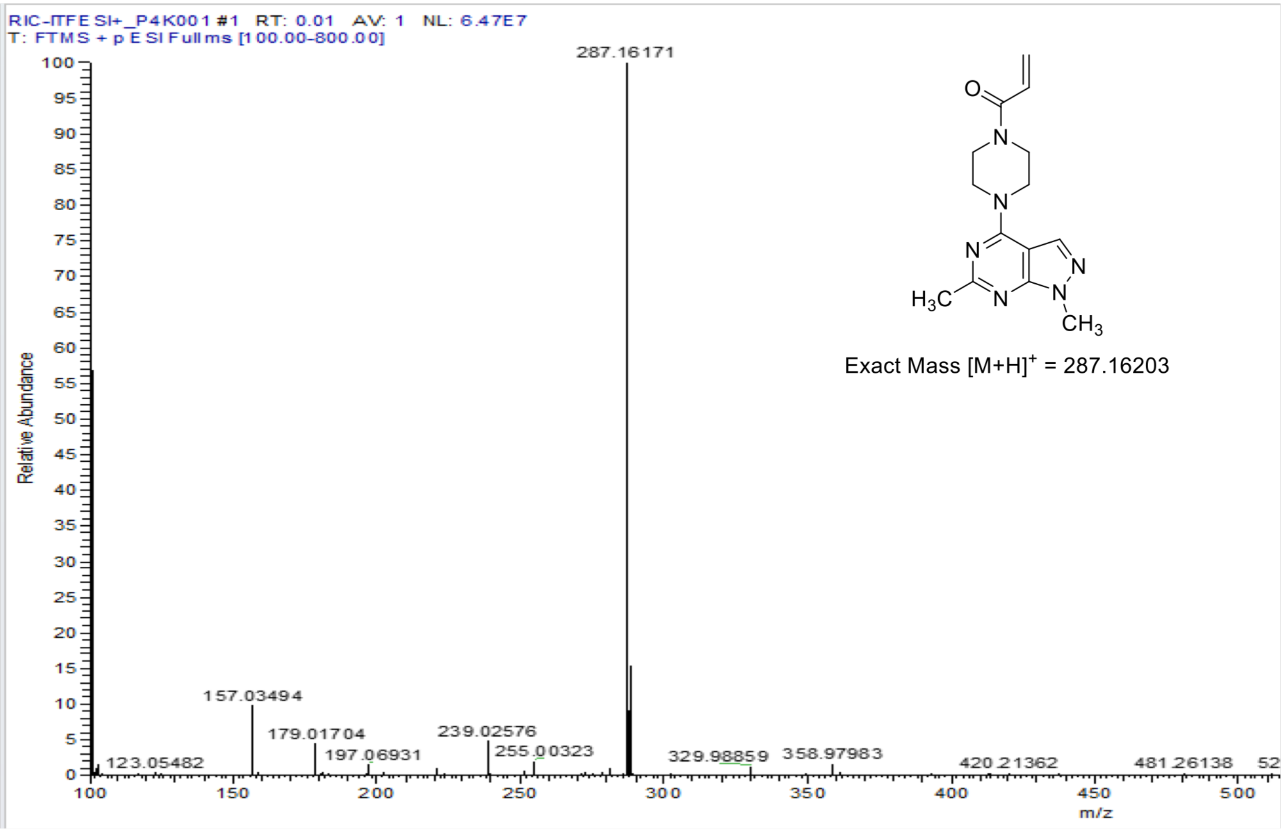



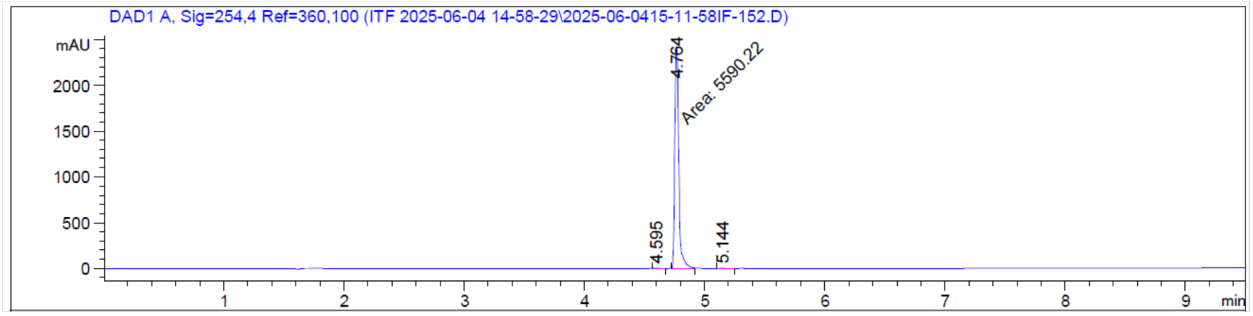



Signal 1: DAD1 A, Sig=254,4 Ref=360,100

| Peak # | RetTime [min] | Type | Width [min] | Area [mAU*s] | Height [mAU] | Area % |
| --- | --- | --- | --- | --- | --- | --- |
| 1 | 4.595 | VB | 0.0427 | 17.22215 | 6.33903 | 0.3066 |
| 2 | 4.764 | MM | 0.0385 | 5590.21875 | 2419.21680 | 99.5250 |
| 3 | 5.144 | BB | 0.0272 | 9.45856 | 5.46601 | 0.1684 |
| Totals : | | | | 5616.89946 | 2431.02183 | |

### Characterization Data for P4K0002 – $^{1}H$ and $^{13}C$ NMR

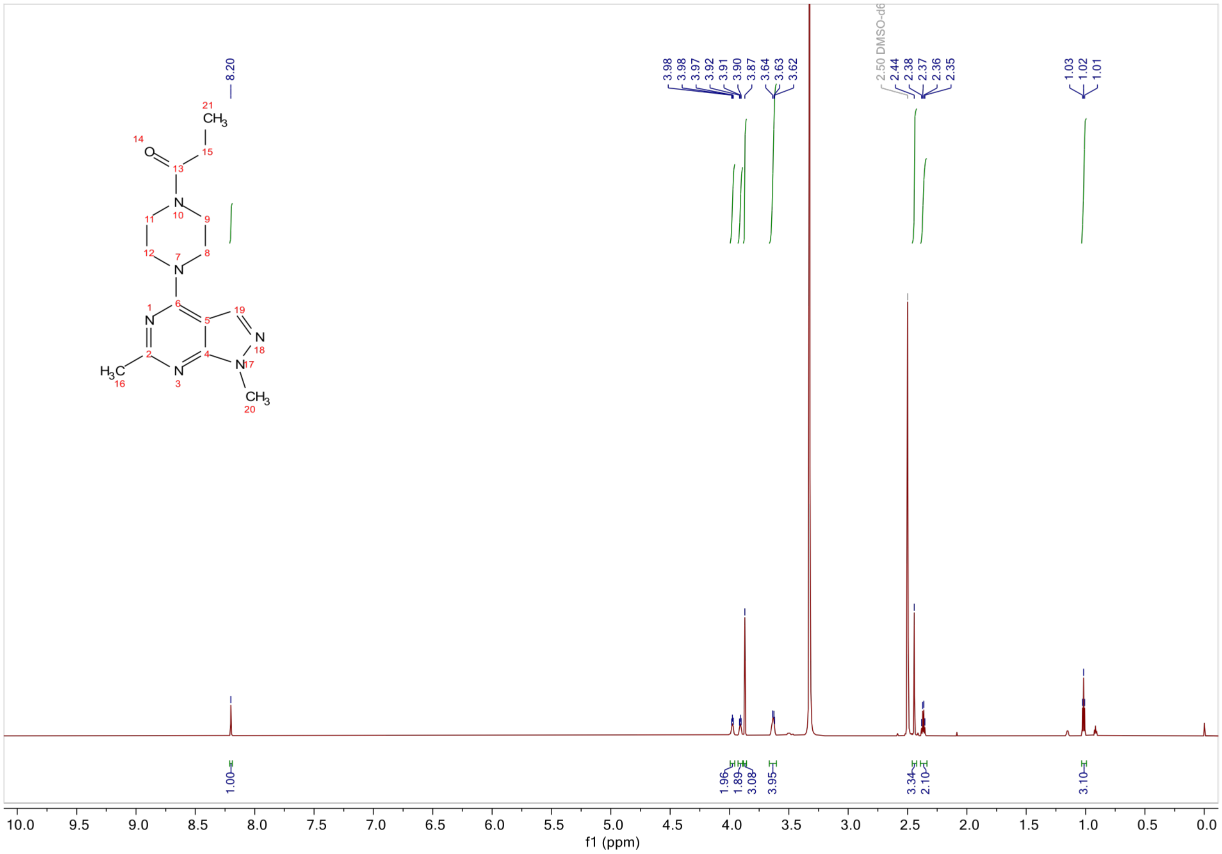


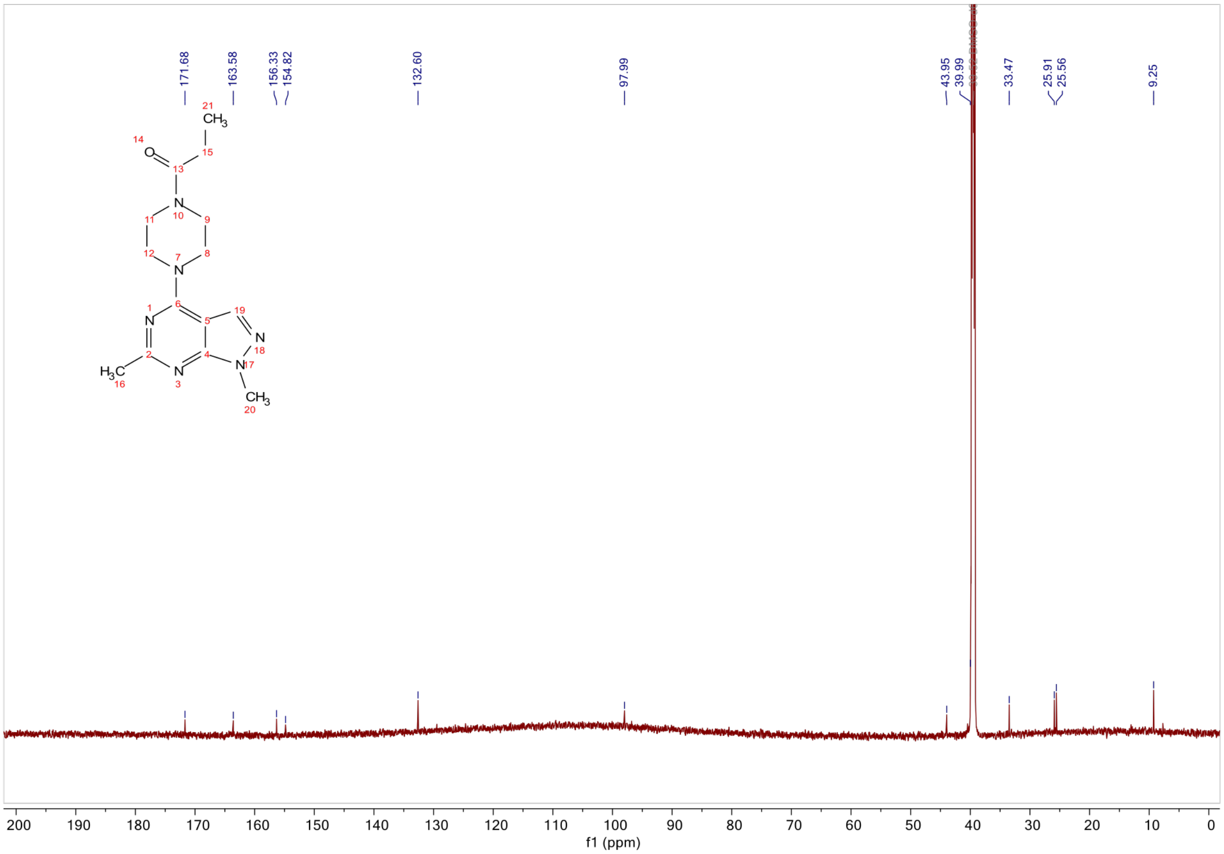

### Characterization Data for P4K0002 – HRMS and HPLC

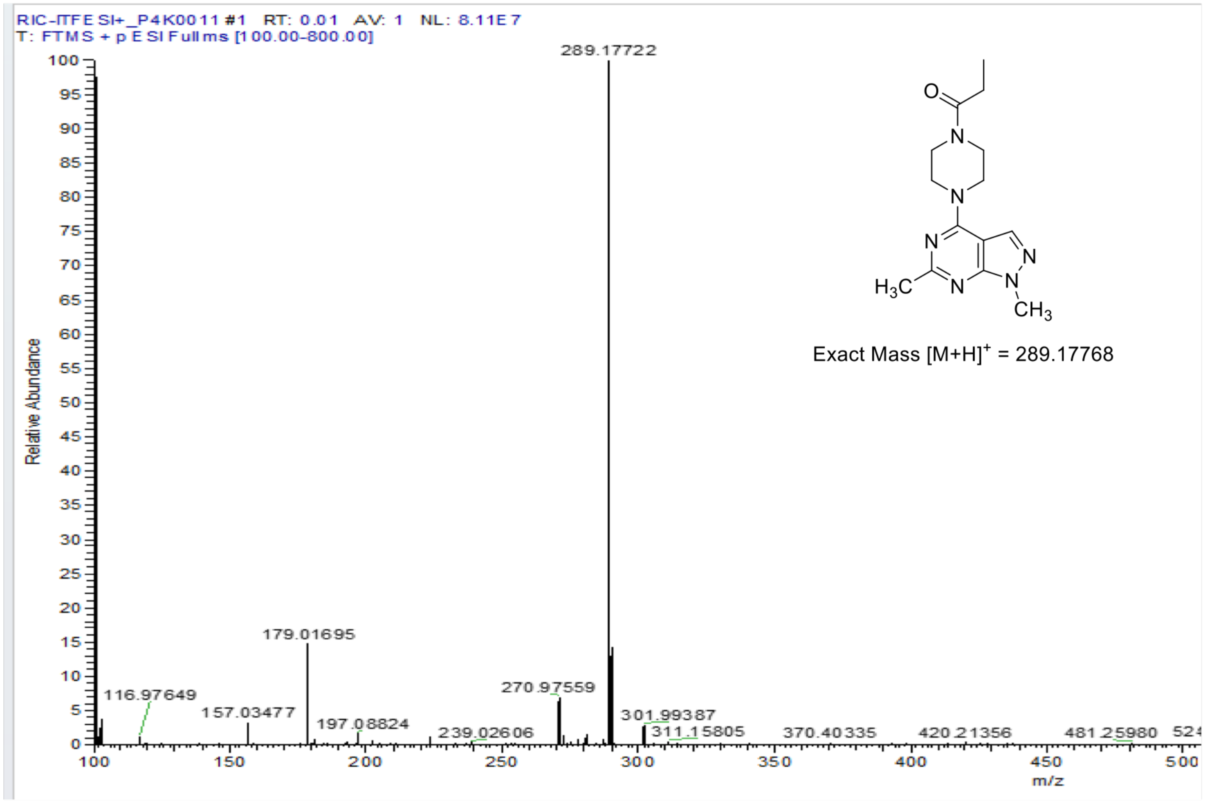


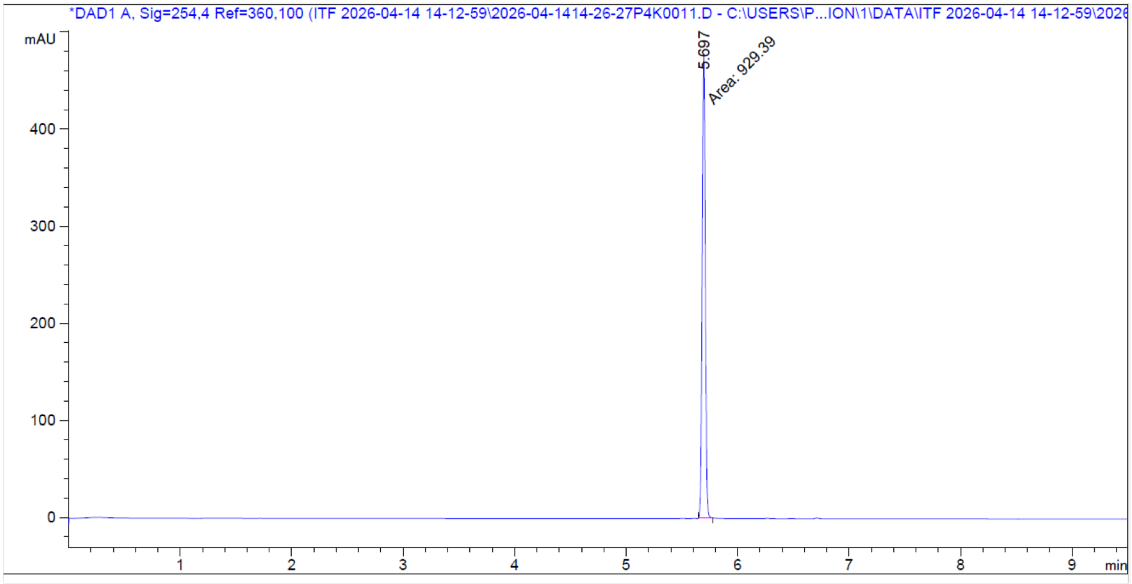


Signal 1: DAD1 A, Sig=254,4 Ref=360,100
Signal has been modified after loading from rawdata file!

| Peak # | RetTime [min] | Type | Width [min] | Area [mAU*s] | Height [mAU] | Area % |
| --- | --- | --- | --- | --- | --- | --- |
| 1 | 5.697 | MM | 0.0323 | 929.38983 | 479.80756 | 100.0000 |
| Totals : | | | | 929.38983 | 479.80756 | |

### Characterization Data for P4K0010 – $^{1}H$ and $^{13}C$ NMR

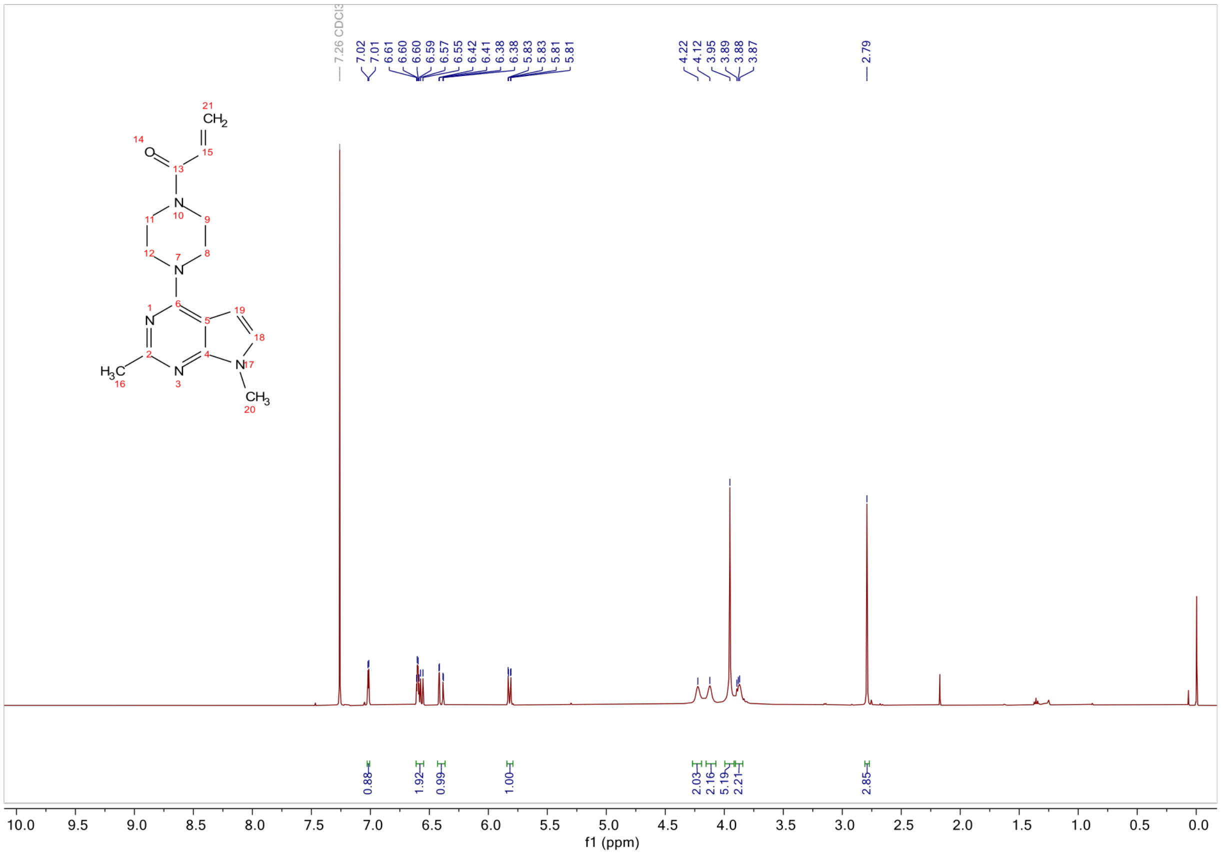


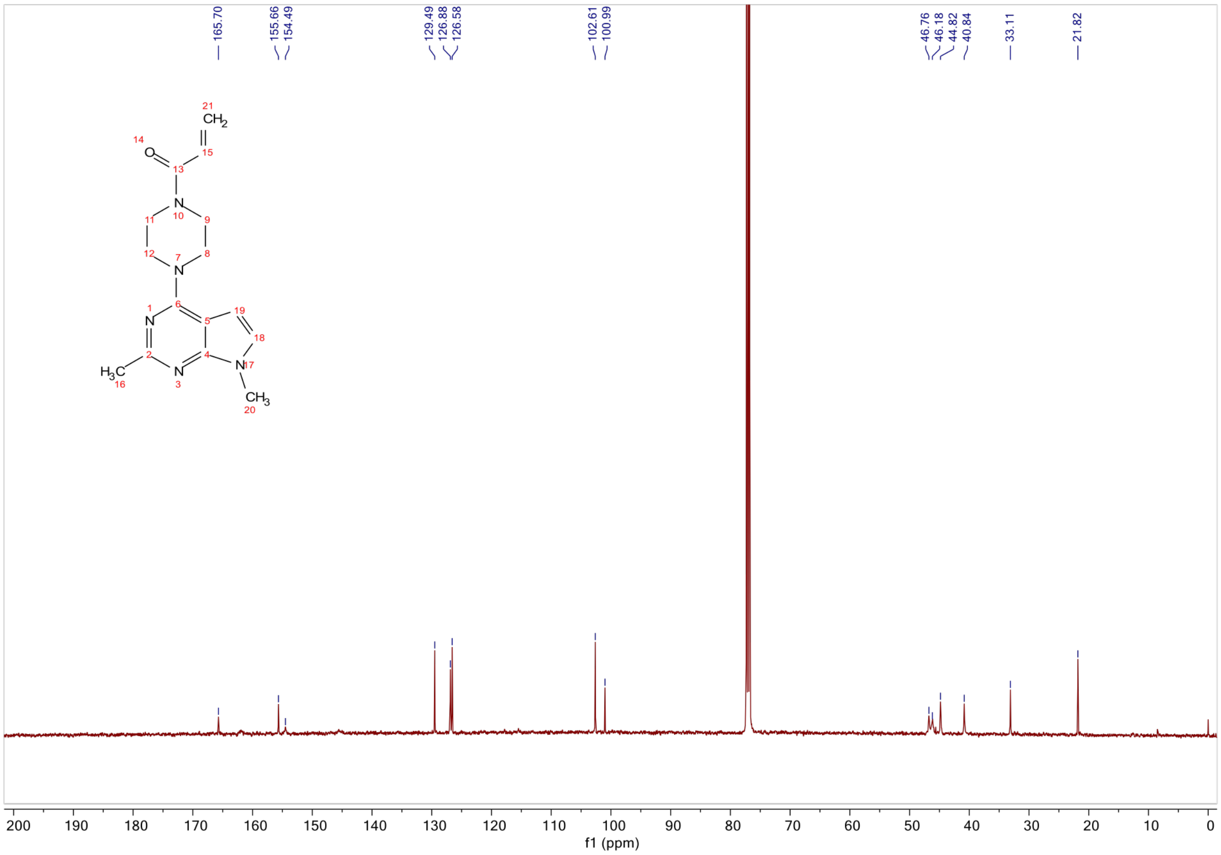

### Characterization Data for P4K0010 – HRMS and HPLC

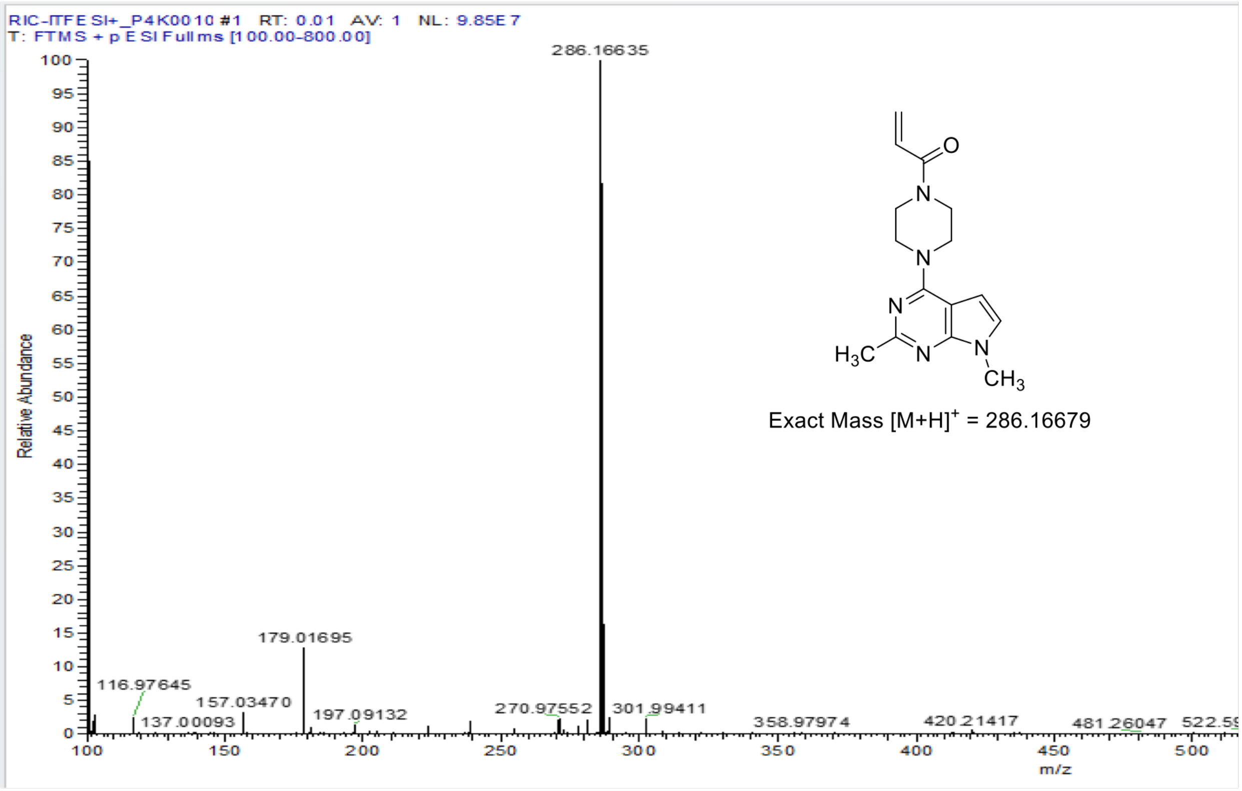


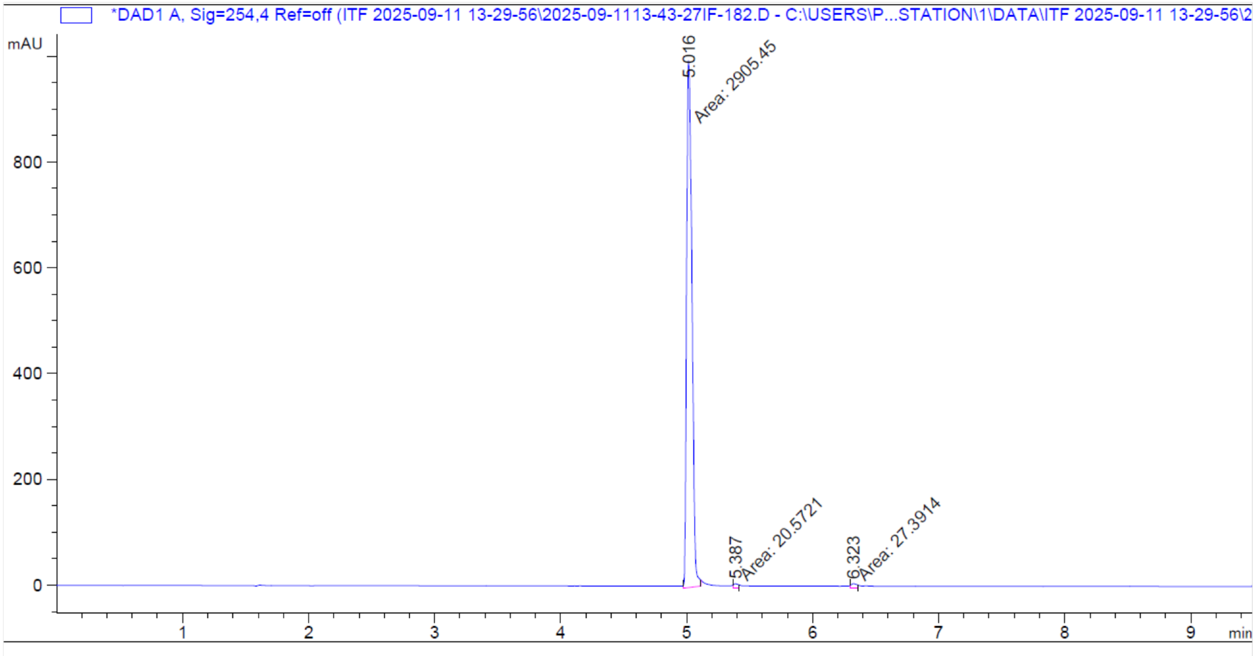


| Peak # | RetTime [min] | Type | Width [min] | Area [mAU*s] | Height [mAU] | Area % |
|---|---|---|---|---|---|---|
| 1 | 5.016 | MM | 0.0486 | 2905.44580 | 997.24927 | 98.3760 |
| 2 | 5.387 | MM | 0.0416 | 20.57210 | 8.24669 | 0.6966 |
| 3 | 6.323 | MM | 0.0537 | 27.39144 | 8.50146 | 0.9275 |

### Characterization Data for P4K0003 – $^1H$ and $^{13}C$ NMR

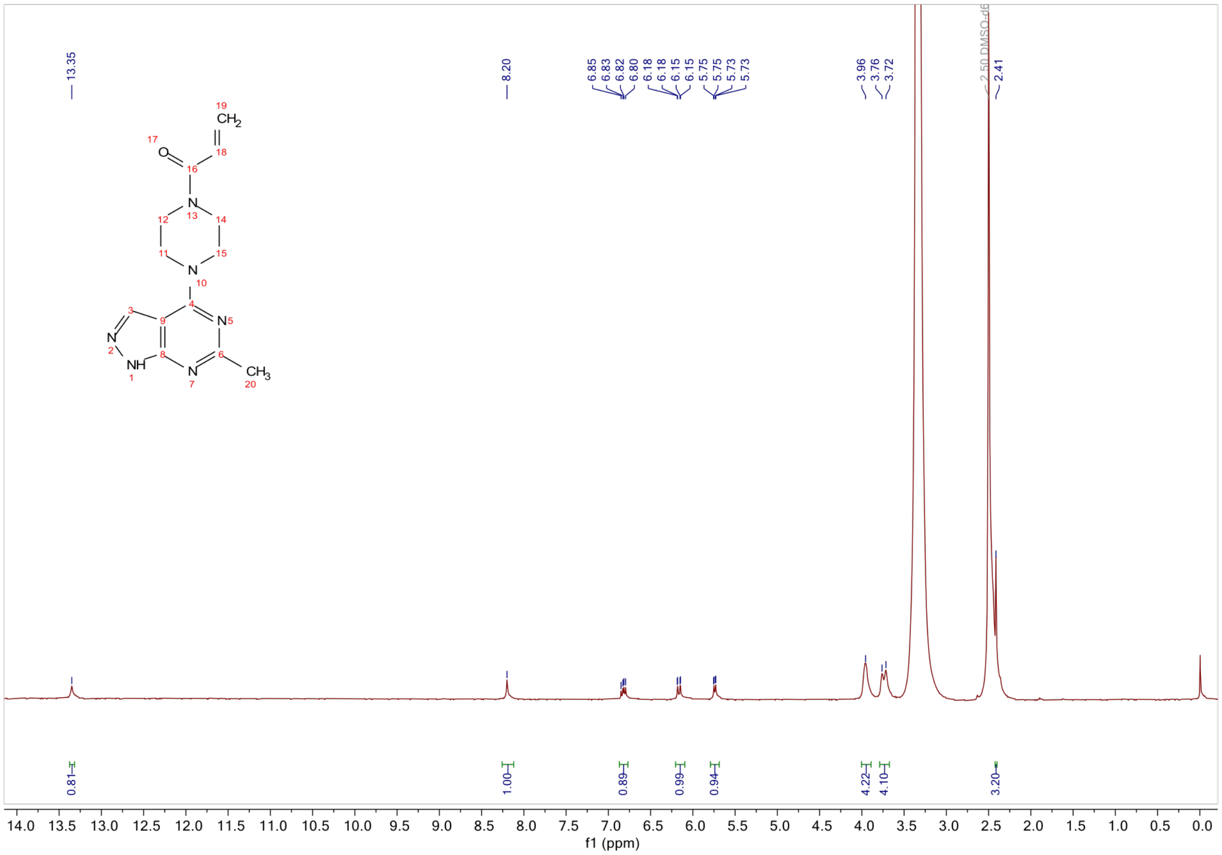



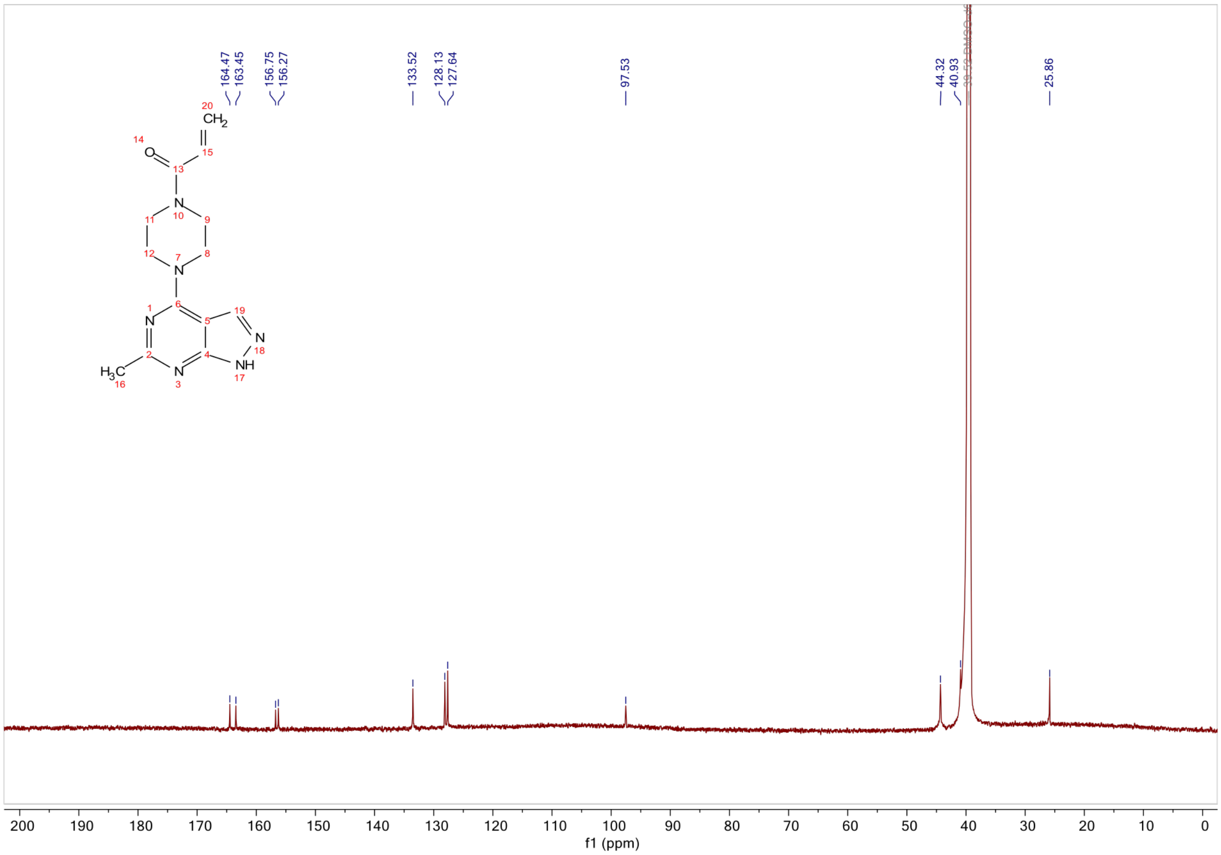

### Characterization Data for P4K0003 – HRMS and HPLC

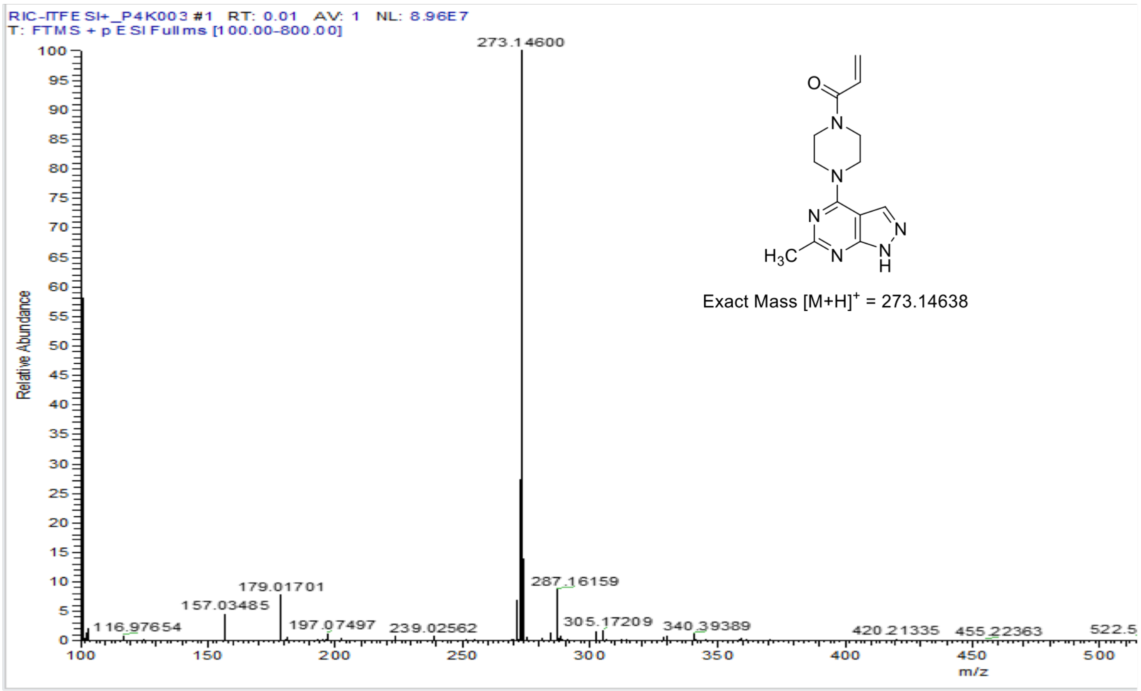


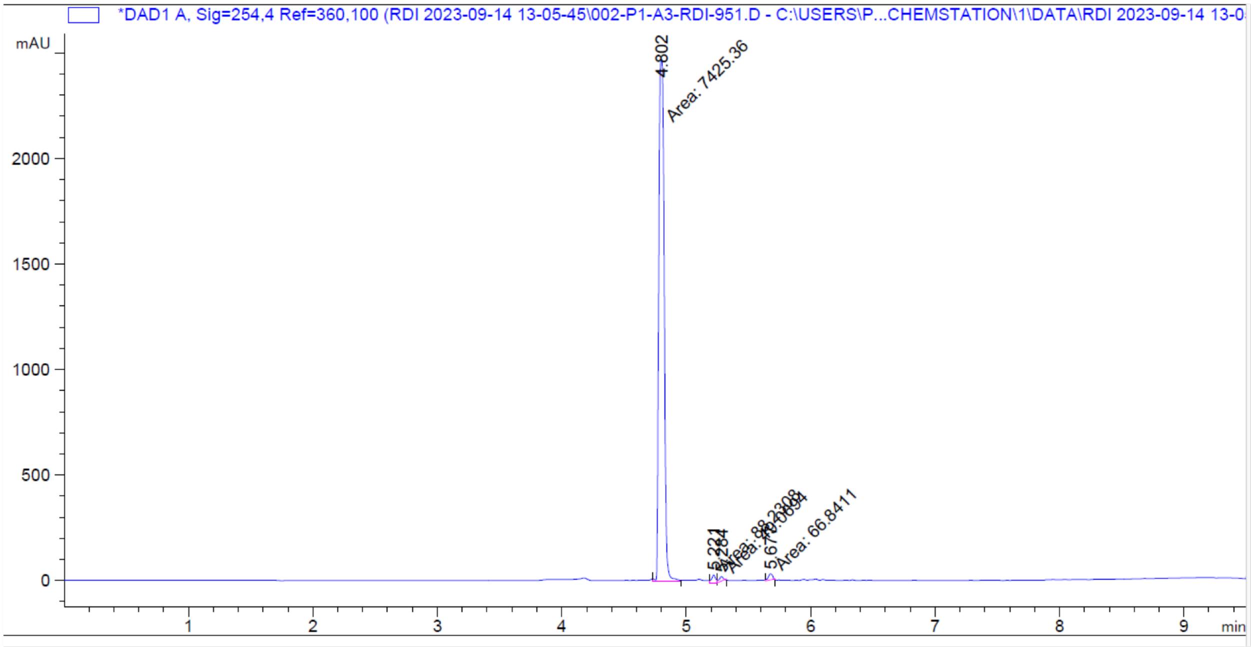


Signal 1: DAD1 A, Sig=254,4 Ref=360,100
Signal has been modified after loading from rawdata file!

| Peak # | RetTime [min] | Type | Width [min] | Area [mAU*s] | Height [mAU] | Area % |
|---|---|---|---|---|---|---|
| 1 | 4.802 | MM | 0.0501 | 7425.35889 | 2471.57837 | 97.3243 |
| 2 | 5.221 | MM | 0.0383 | 88.23079 | 38.42348 | 1.1564 |
| 3 | 5.284 | MM | 0.0384 | 49.06937 | 21.30066 | 0.6432 |
| 4 | 5.677 | MM | 0.0387 | 66.84109 | 28.77396 | 0.8761 |
| Totals : | | | | 7629.50014 | 2560.07647 | |

### Characterization Data for P4K0013 – $^1H$ and $^{13}C$ NMR

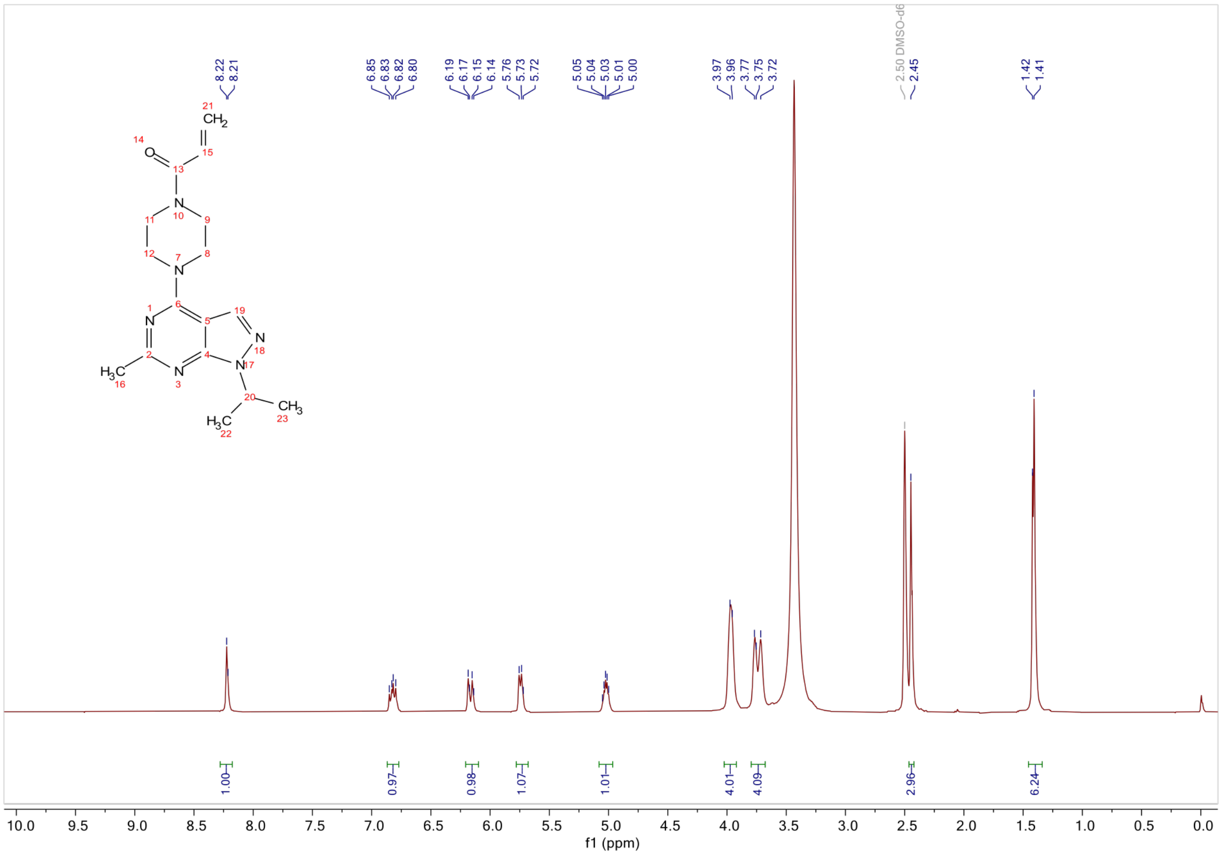



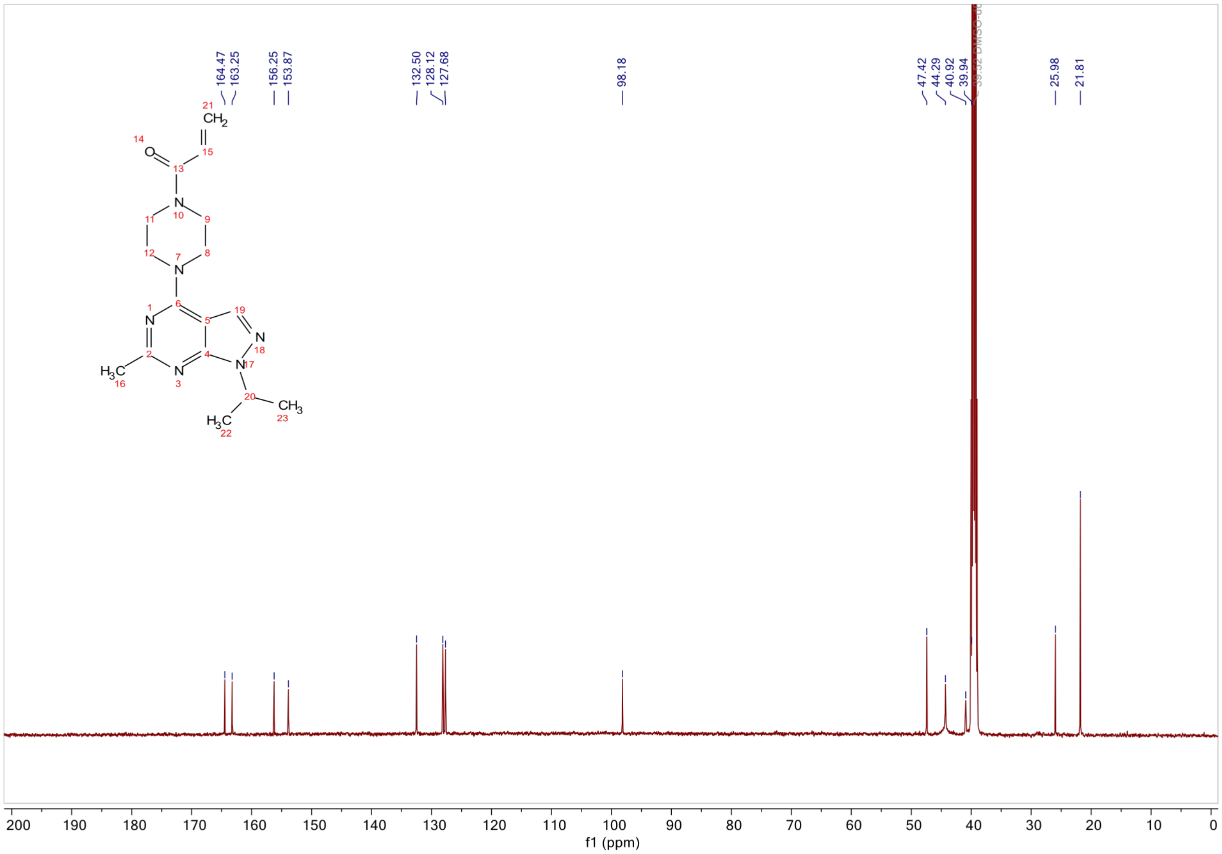

### Characterization Data for P4K0013 – HRMS and HPLC

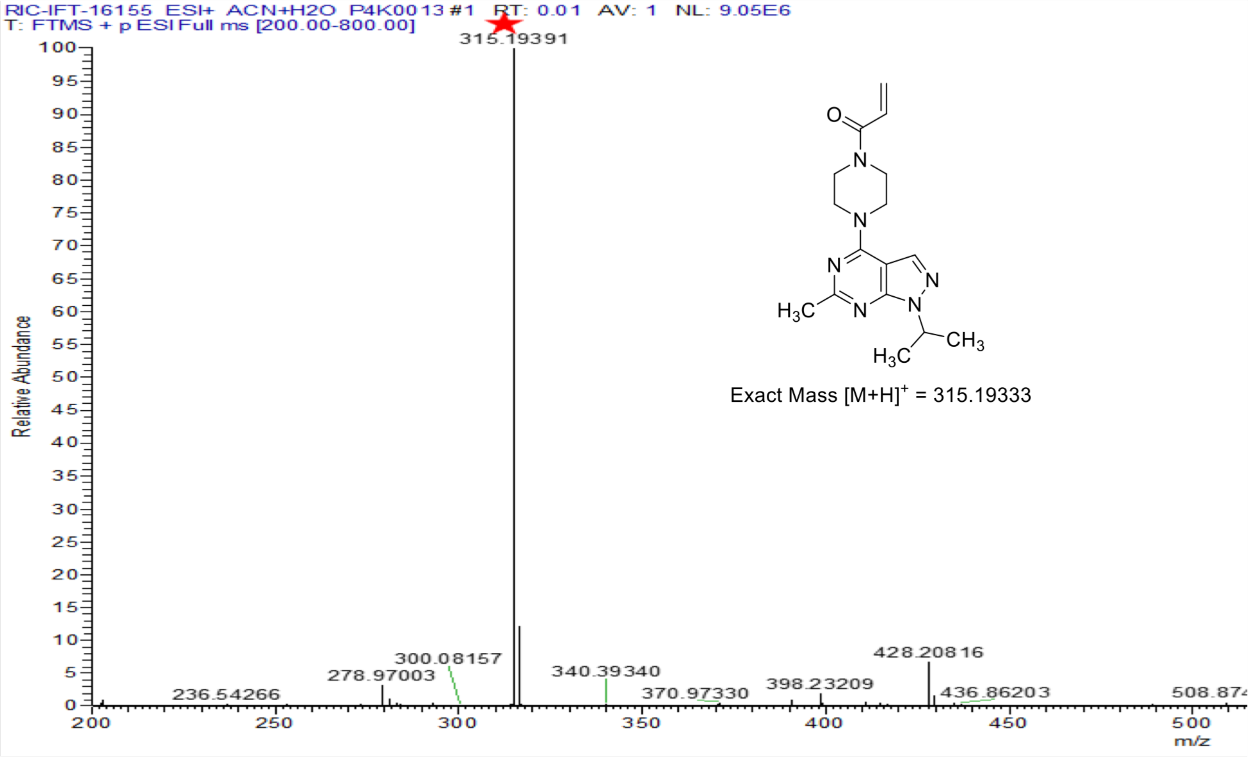


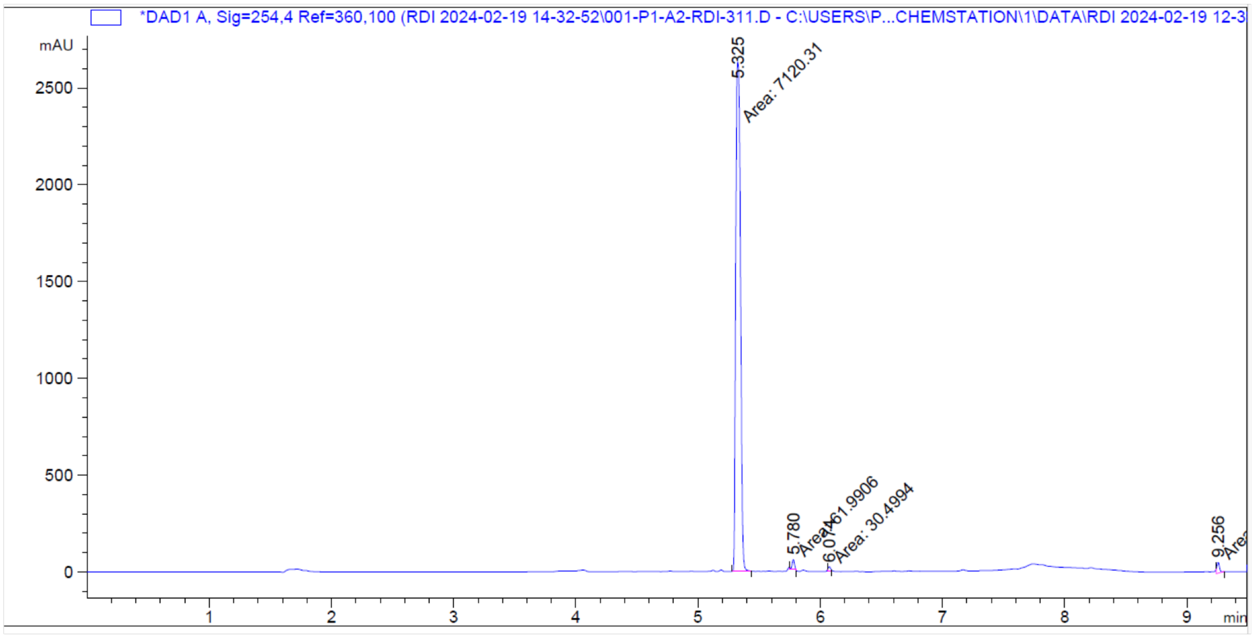


Signal 1: DAD1 A, Sig=254,4 Ref=360,100
Signal has been modified after loading from rawdata file!

| Peak # | RetTime [min] | Type | Width [min] | Area [mAU*s] | Height [mAU] | Area % |
| --- | --- | --- | --- | --- | --- | --- |
| 1 | 5.325 | MM | 0.0450 | 7120.30518 | 2636.19727 | 97.5869 |
| 2 | 5.780 | MM | 0.0211 | 61.99056 | 49.05181 | 0.8496 |
| 3 | 6.074 | MM | 0.0202 | 30.49941 | 25.13857 | 0.4180 |

### Characterization Data for P4K0021 – $^{1}H$ and $^{13}C$ NMR

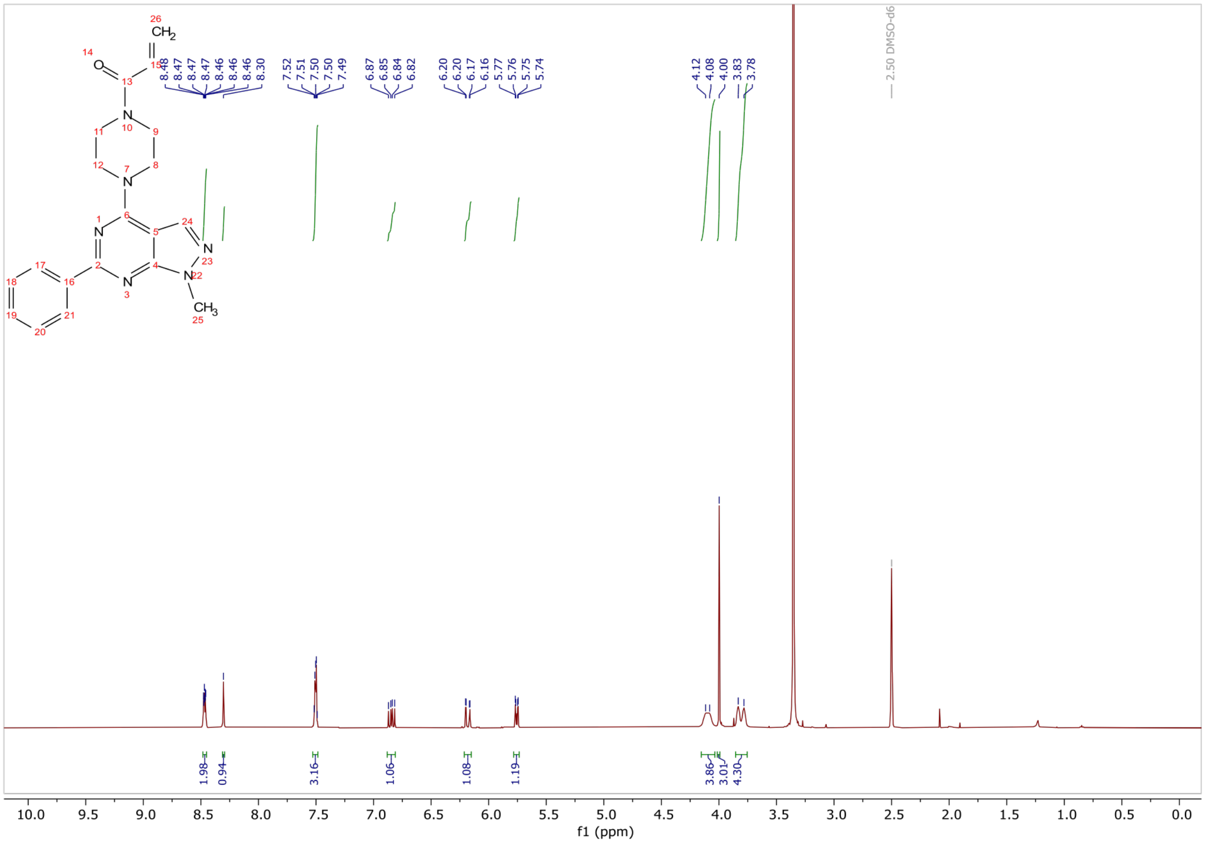


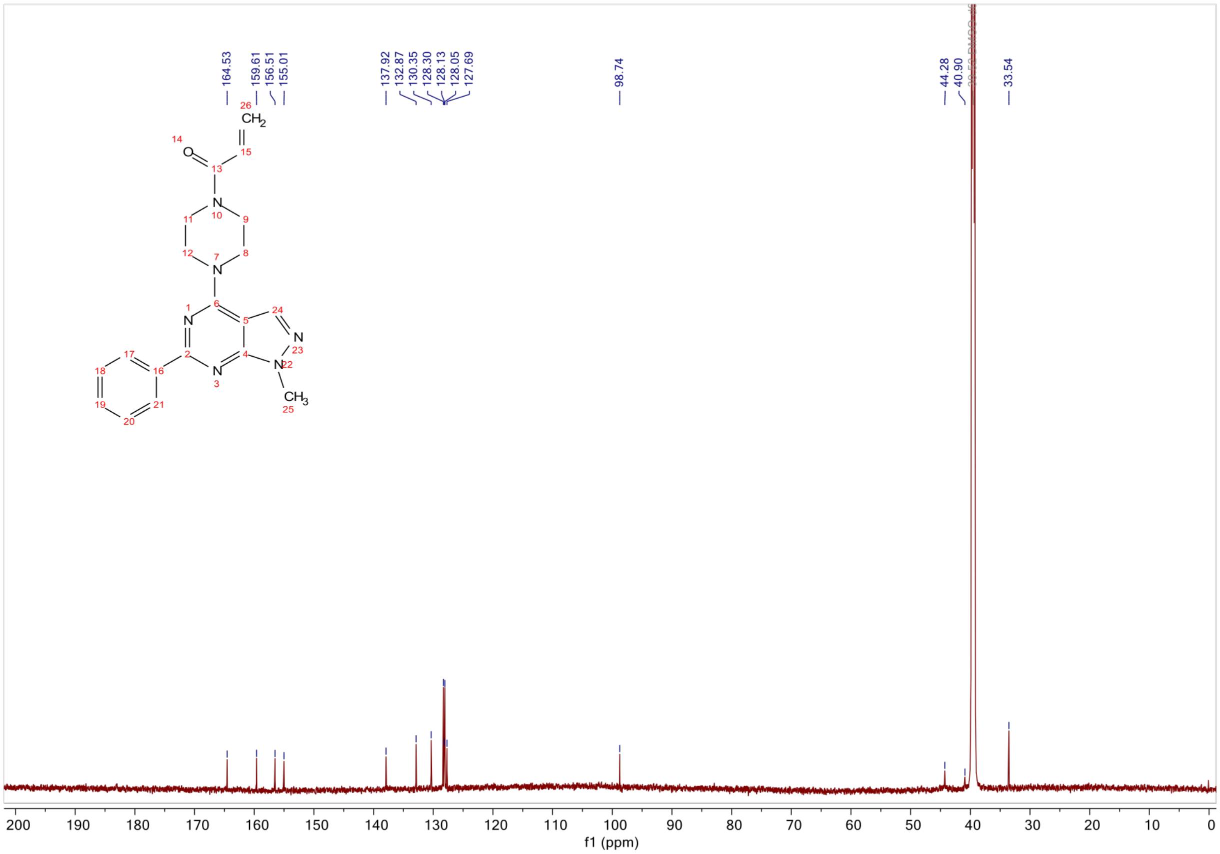

### Characterization Data for P4K0021 – HRMS and HPLC

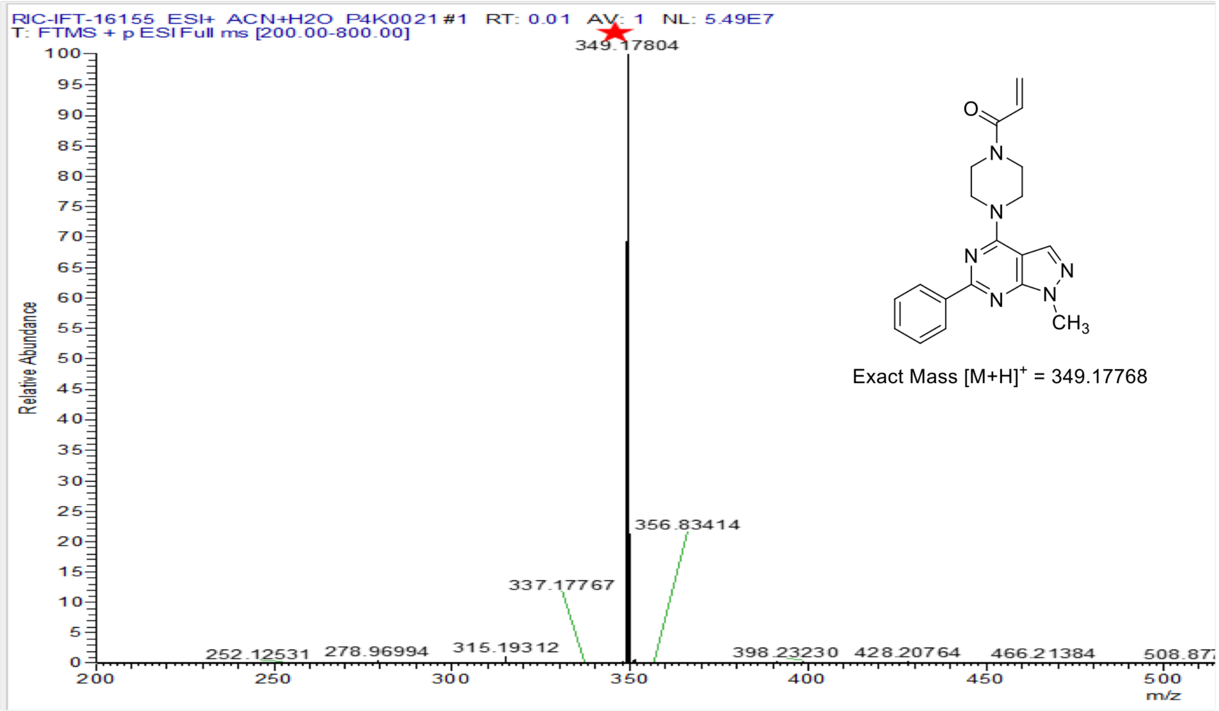


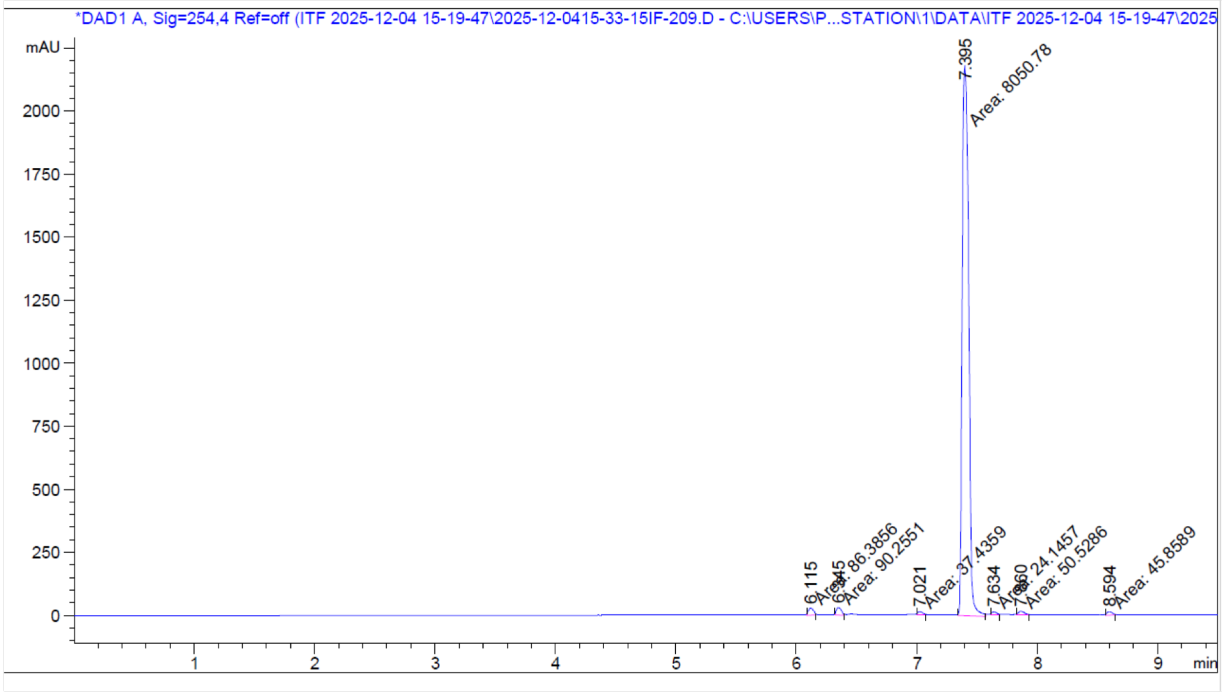


| Peak # | RetTime [min] | Type | Width [min] | Area [mAU*s] | Height [mAU] | Area % |
|---|---|---|---|---|---|---|
| 1 | 6.115 | MM | 0.0500 | 86.38560 | 28.77990 | 1.0302 |
| 2 | 6.345 | MM | 0.0500 | 90.25513 | 30.07868 | 1.0763 |
| 3 | 7.021 | MM | 0.0519 | 37.43595 | 12.02817 | 0.4464 |
| 4 | 7.395 | MM | 0.0614 | 8050.77881 | 2184.22974 | 96.0096 |
| 5 | 7.634 | MM | 0.0446 | 24.14569 | 9.01645 | 0.2879 |
| 6 | 7.860 | MM | 0.0585 | 50.52862 | 14.39712 | 0.6026 |
| 7 | 8.594 | MM | 0.0536 | 45.85893 | 14.25318 | 0.5469 |

### Characterization Data for P4K0049 – $^{1}H$ and $^{13}C$ NMR

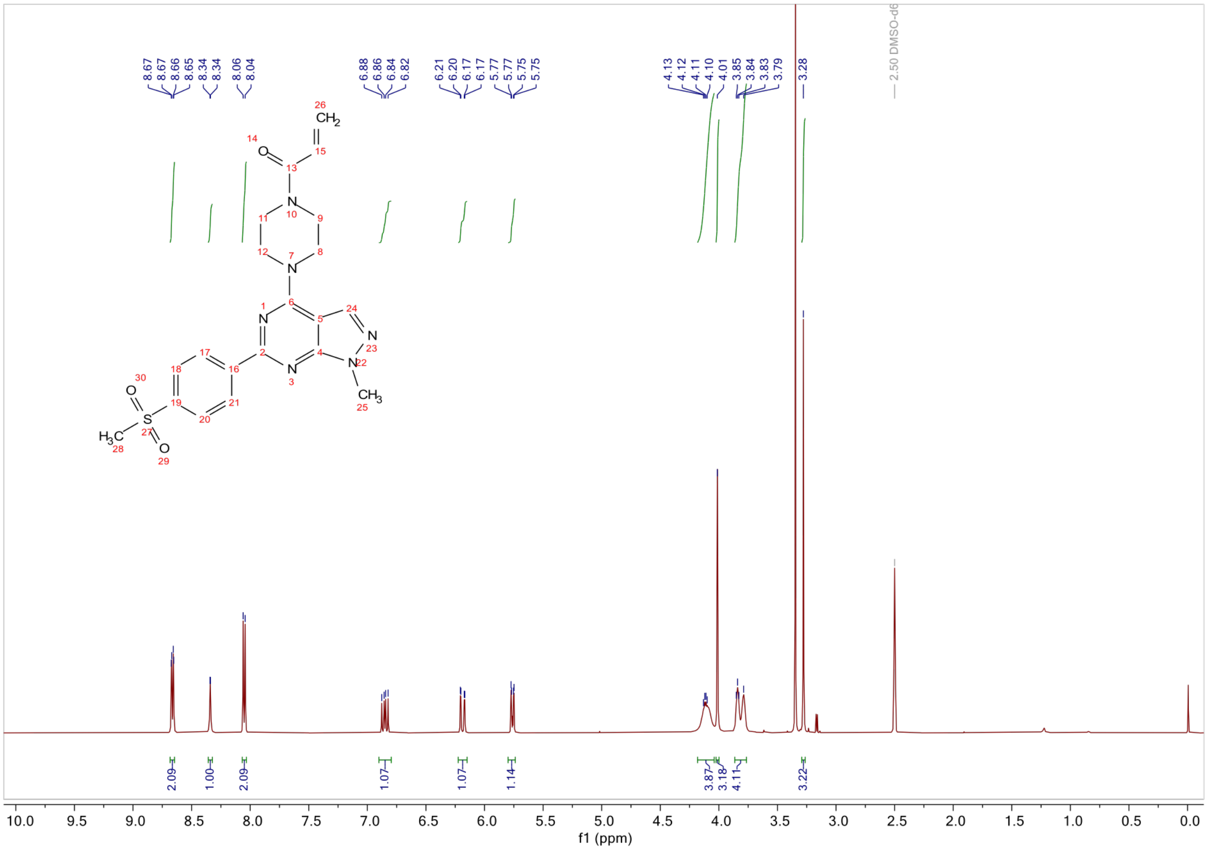


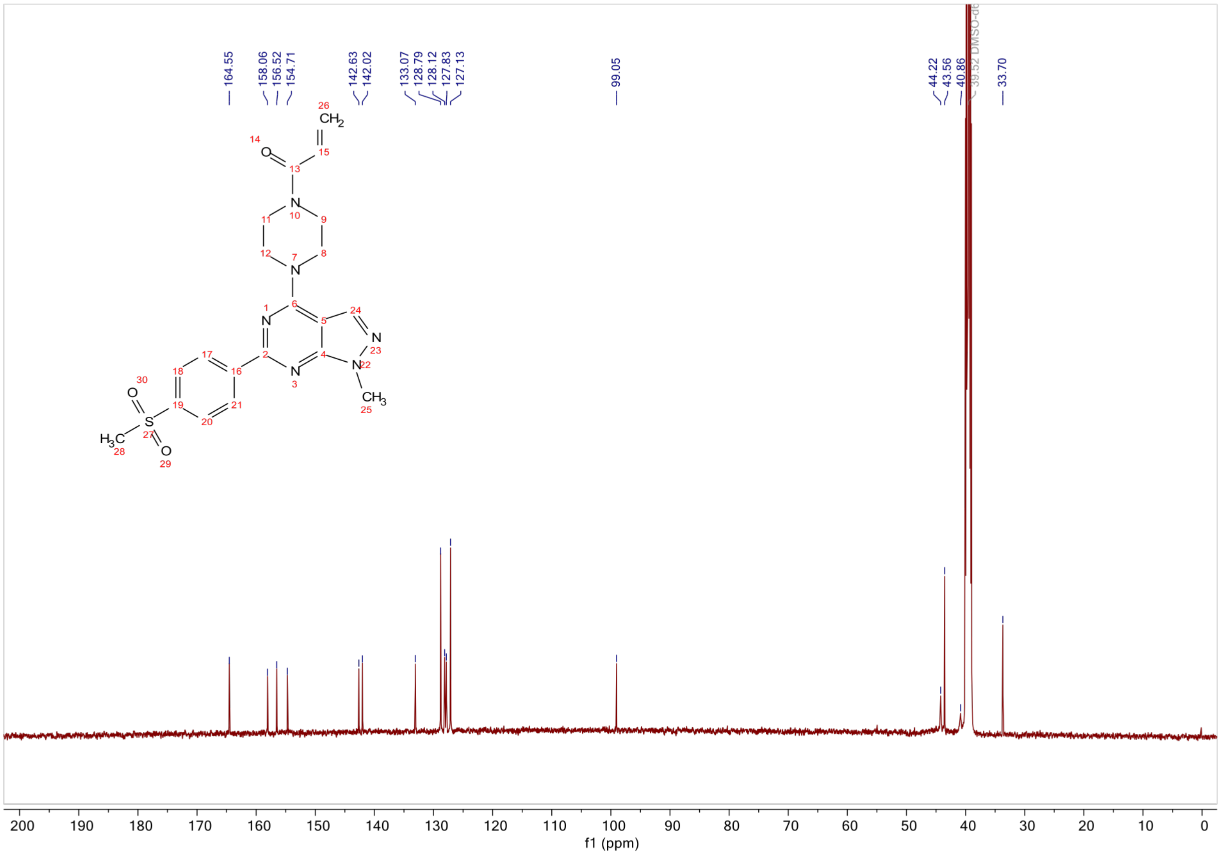

### Characterization Data for P4K0049 – HRMS and HPLC

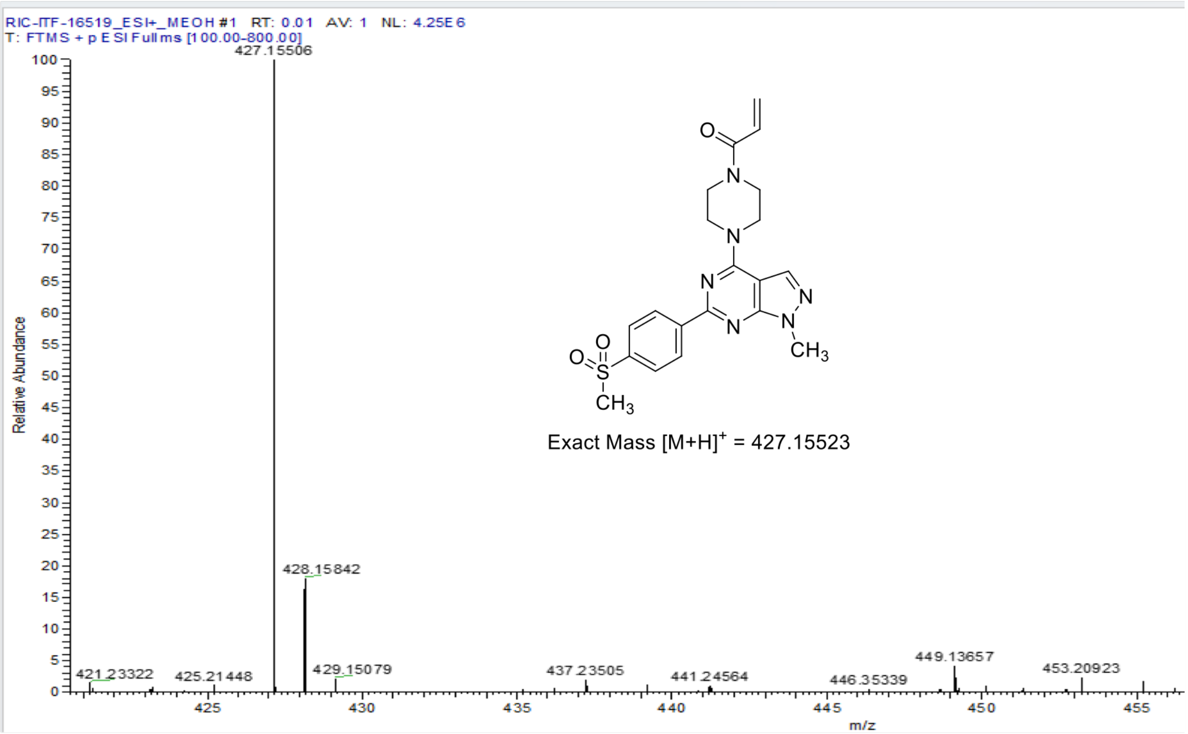


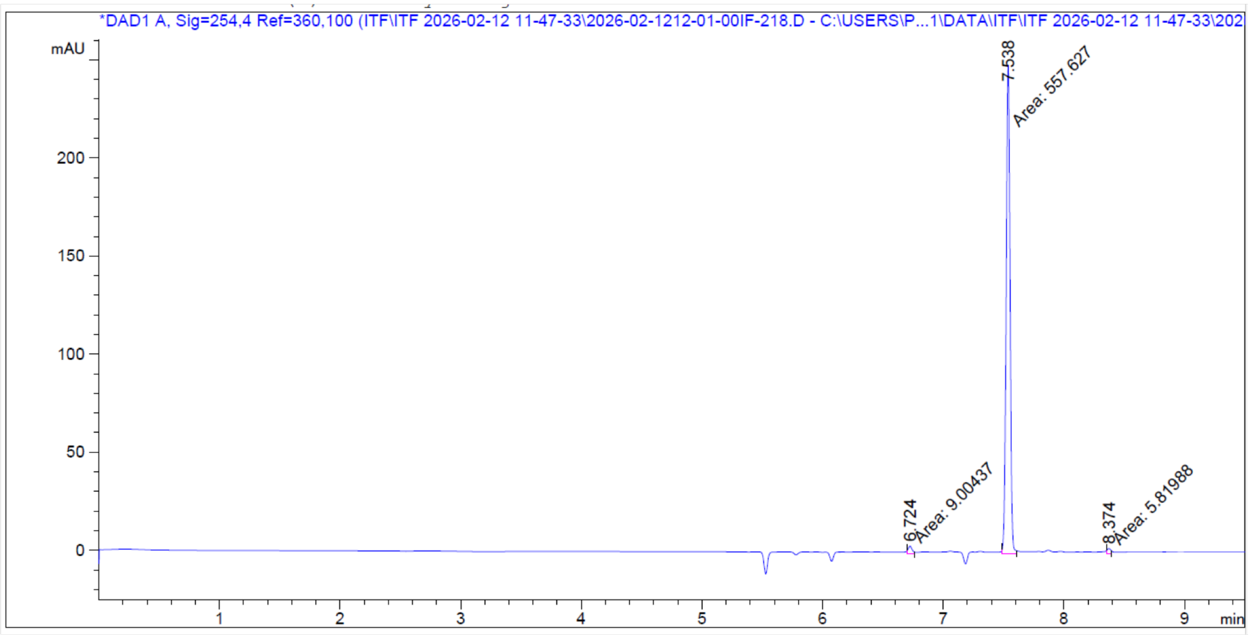


| Peak # | RetTime [min] | Type | Width [min] | Area [mAU*s] | Height [mAU] | Area % |
| --- | --- | --- | --- | --- | --- | --- |
| 1 | 6.724 | MM | 0.0365 | 9.00437 | 4.11390 | 1.5729 |
| 2 | 7.538 | MM | 0.0372 | 557.62720 | 249.74019 | 97.4104 |
| 3 | 8.374 | MM | 0.0333 | 5.81988 | 2.91566 | 1.0167 |

### Characterization Data for P4K0050 – $^{1}H$ and $^{13}C$ NMR

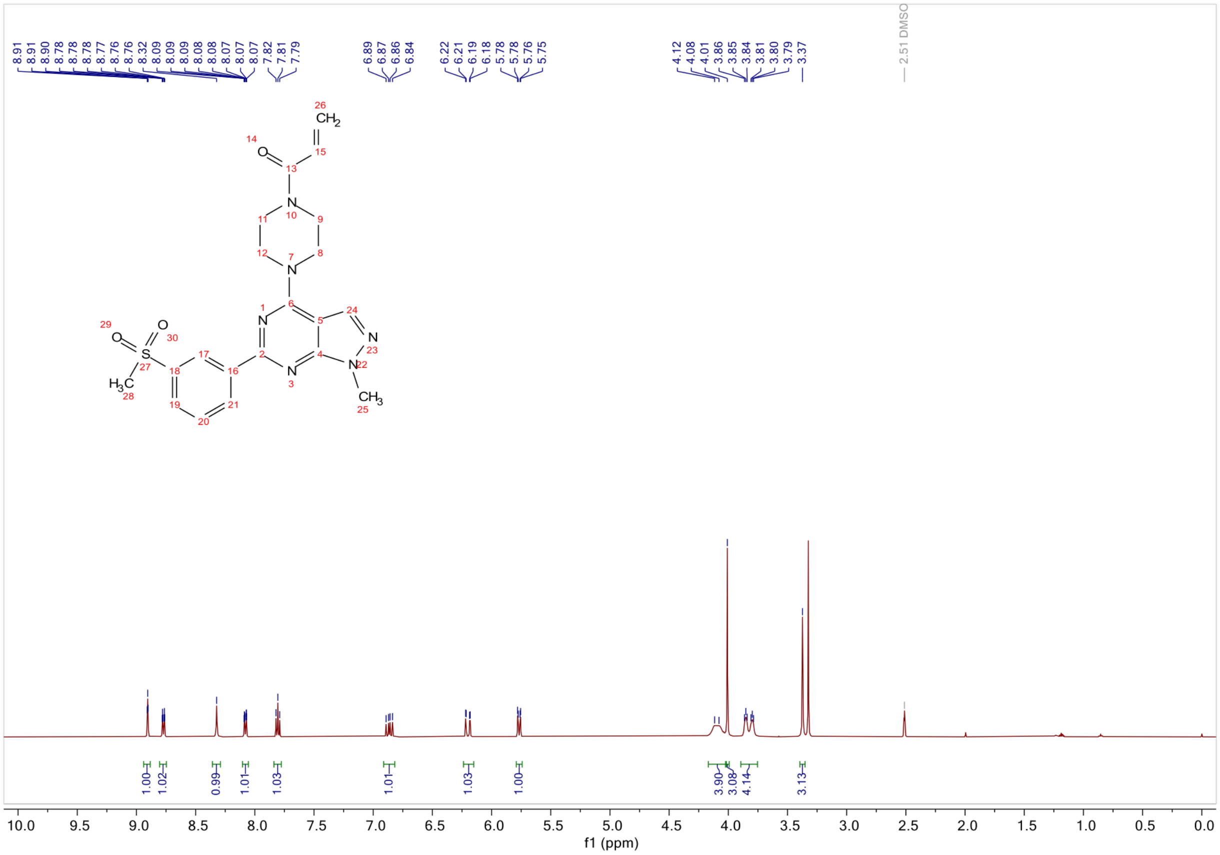


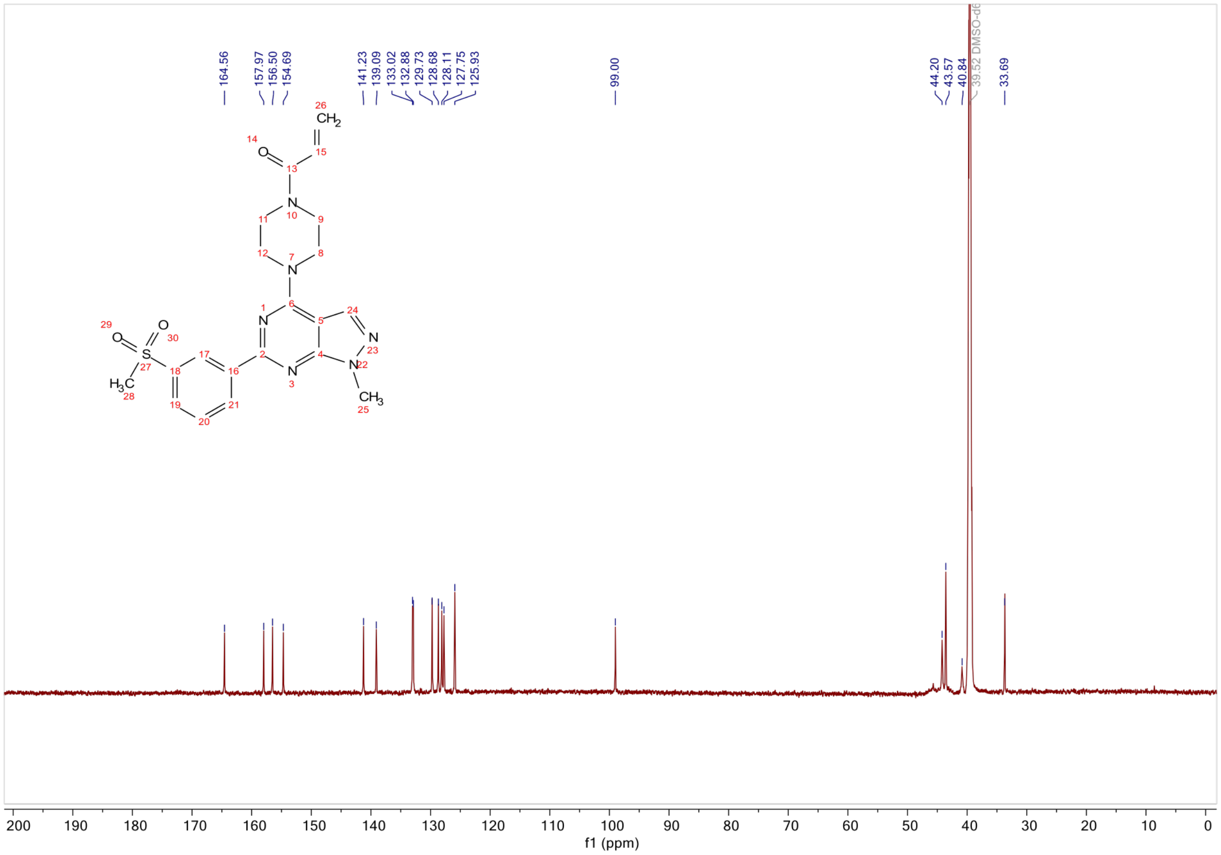

### Characterization Data for P4K0050 – HRMS and HPLC

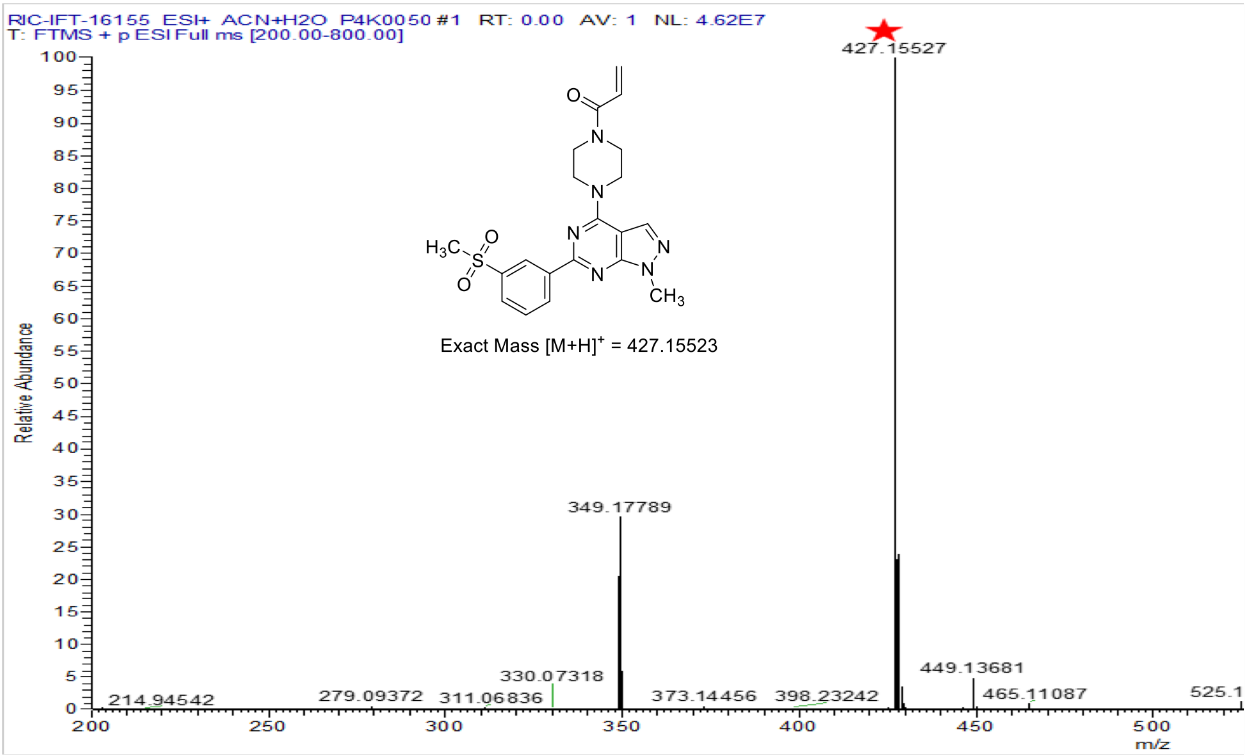


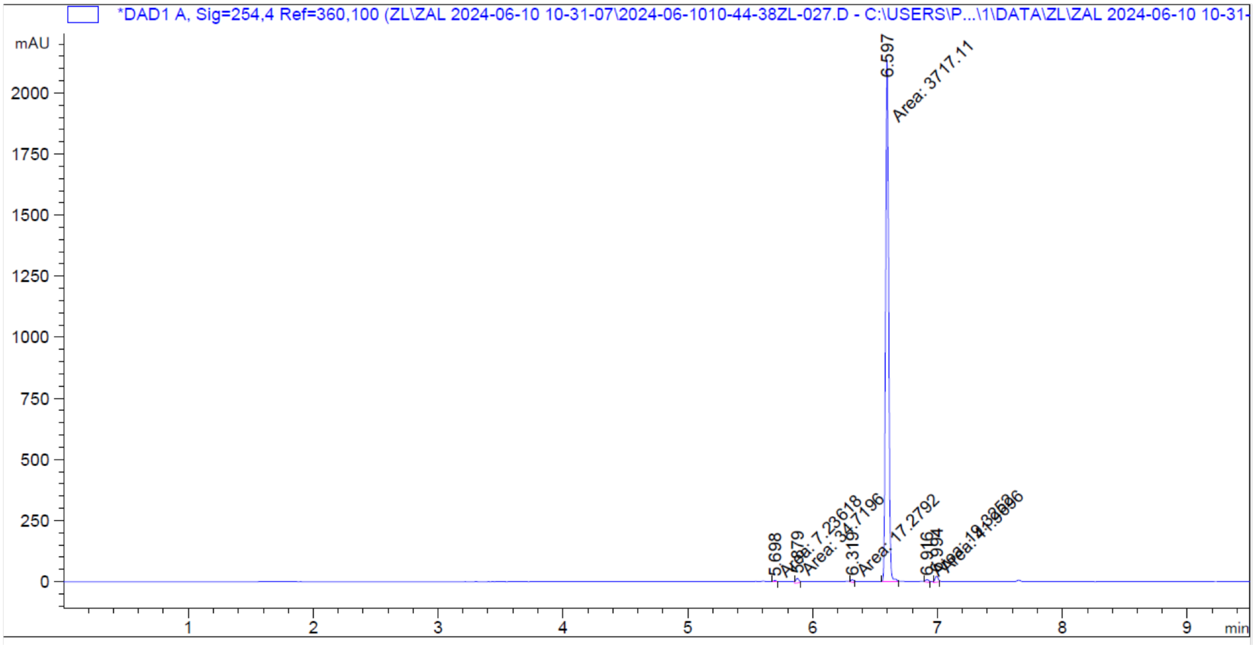


| Peak # | RetTime [min] | Type | Width [min] | Area [mAU*s] | Height [mAU] | Area % |
| --- | --- | --- | --- | --- | --- | --- |
| 1 | 5.698 | MM | 0.0273 | 7.23618 | 4.41770 | 0.1886 |
| 2 | 5.879 | MM | 0.0312 | 34.71957 | 18.55356 | 0.9047 |
| 3 | 6.319 | MM | 0.0285 | 17.27924 | 10.11894 | 0.4503 |
| 4 | 6.597 | MM | 0.0288 | 3717.10864 | 2150.17017 | 96.8593 |
| 5 | 6.916 | MM | 0.0324 | 19.32525 | 9.93629 | 0.5036 |
| 6 | 6.994 | MM | 0.0283 | 41.96957 | 24.71733 | 1.0936 |

### Characterization Data for P4K0051 – $^{1}H$ and $^{13}C$ NMR

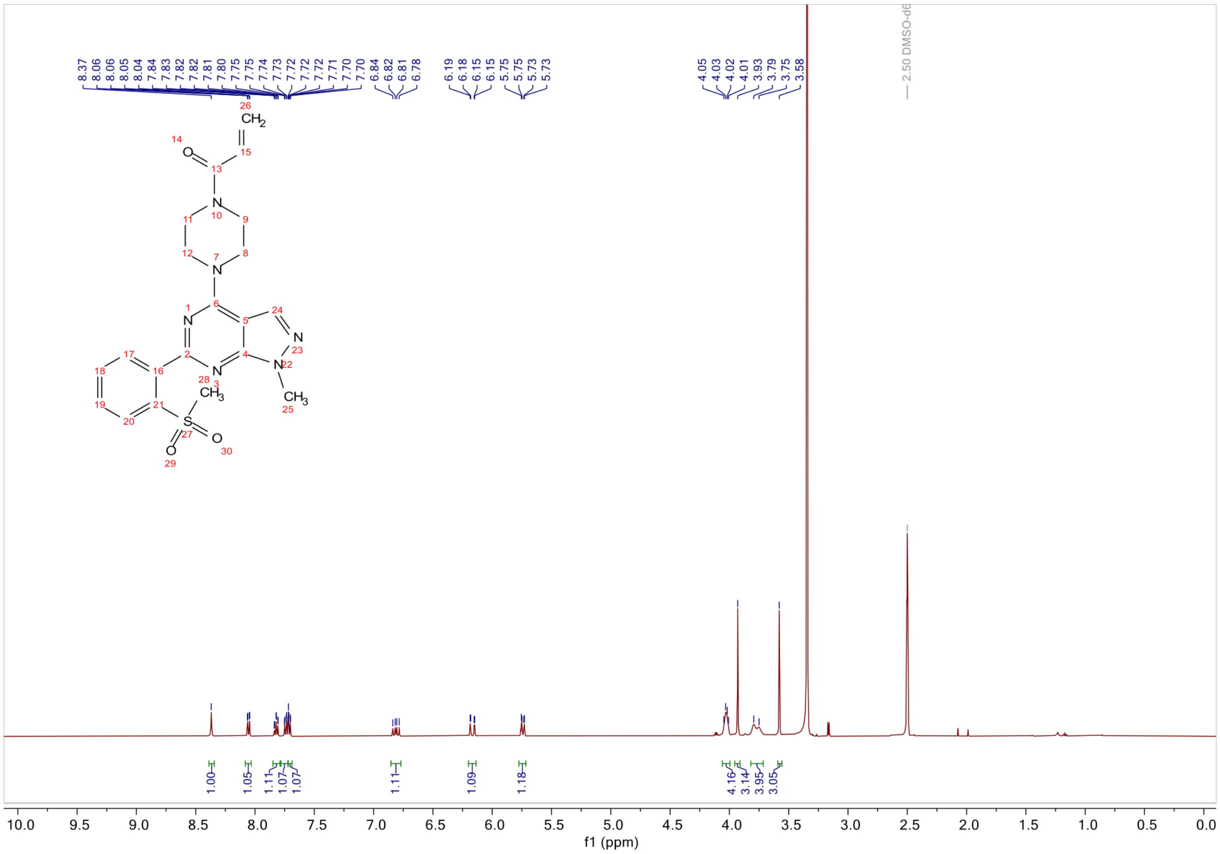


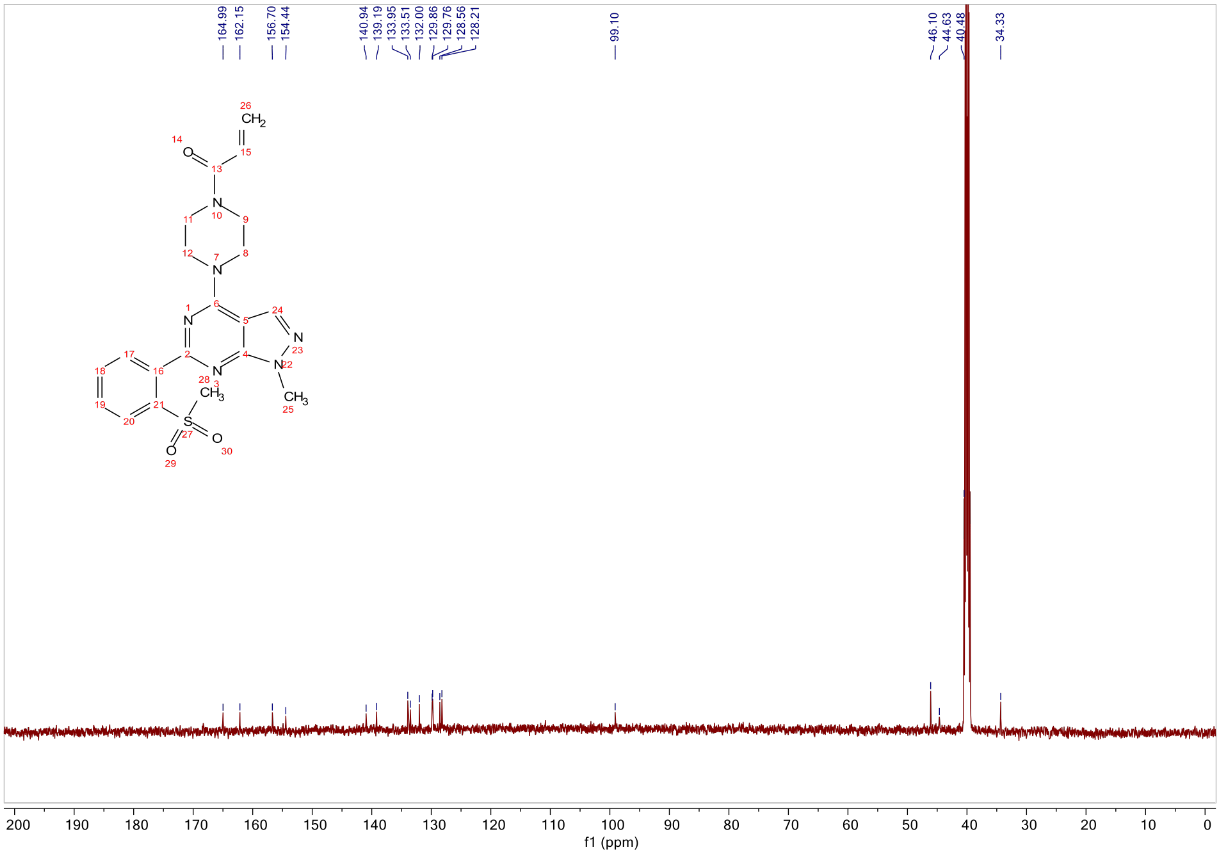

### Characterization Data for P4K0051 – HRMS and HPLC

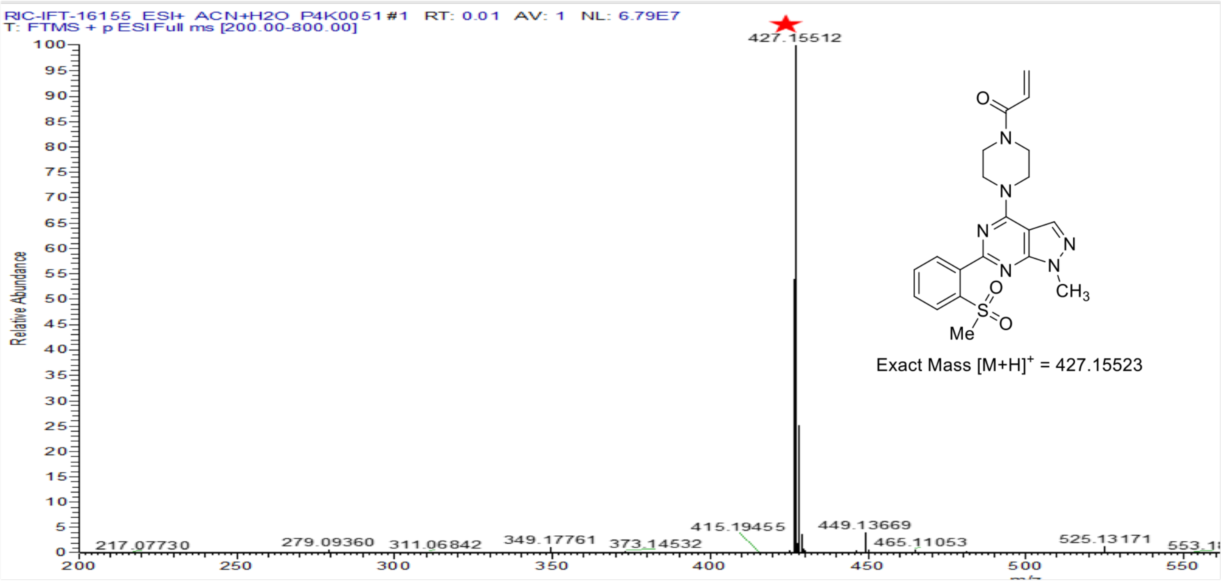


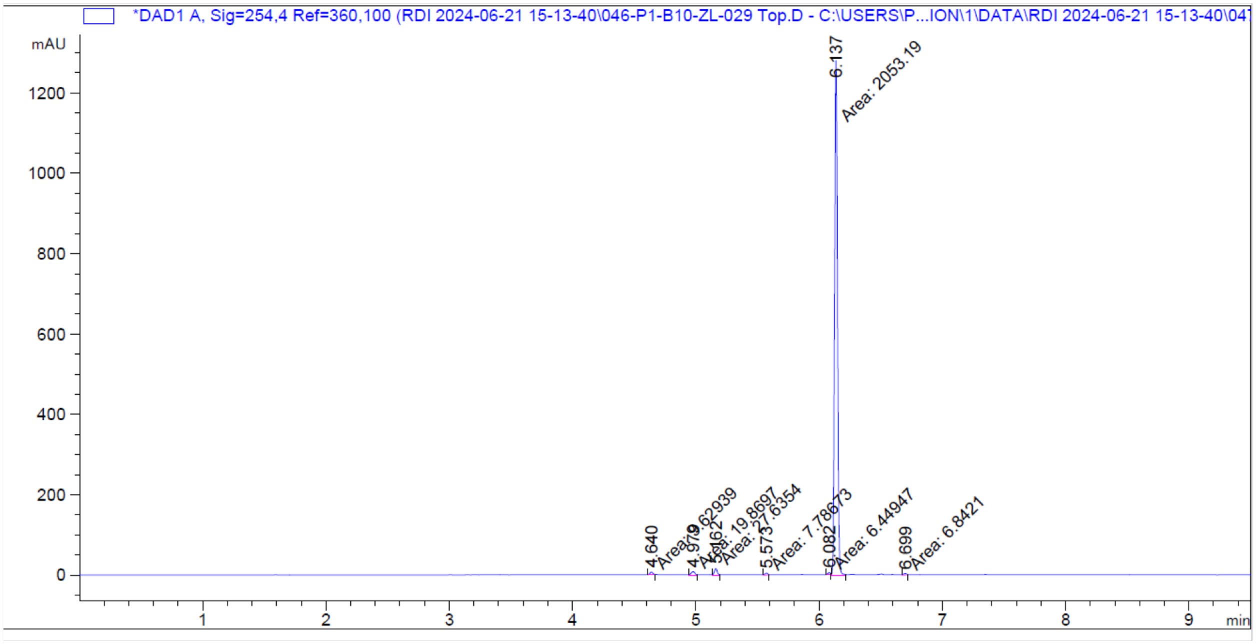


| Peak # | RetTime [min] | Type | Width [min] | Area [mAU*s] | Height [mAU] | Area % |
| --- | --- | --- | --- | --- | --- | --- |
| 1 | 4.640 | MM | 0.0260 | 9.62939 | 6.16821 | 0.4518 |
| 2 | 4.979 | MM | 0.0376 | 19.86966 | 8.79996 | 0.9322 |
| 3 | 5.162 | MM | 0.0270 | 27.63537 | 17.02971 | 1.2966 |
| 4 | 5.573 | MM | 0.0280 | 7.78673 | 4.62978 | 0.3653 |
| 5 | 6.082 | MM | 0.0216 | 6.44947 | 4.98023 | 0.3026 |
| 6 | 6.137 | MM | 0.0265 | 2053.19214 | 1289.32373 | 96.3305 |
| 7 | 6.699 | MM | 0.0291 | 6.84210 | 3.91330 | 0.3210 |
